# GeoFusion: Fusing a sensor-level EEG, fNIRS and physiology graph with EEG foundation models to classify task conditions across held-out teams

**DOI:** 10.64898/2026.12.29.777347

**Authors:** Luis Mercado Diaz, Zherui Li, Sarthak Mahapatra, Mihir Gupta, Kai Yu

## Abstract

**Objective:** Electroencephalography (EEG) foundation models learn strong representations from large corpora but read EEG alone, whereas hybrid EEG and functional near-infrared spectroscopy (fNIRS) networks fuse both signals but are trained from scratch and usually evaluated within subjects. We asked whether a small graph model of the whole sensor array of one subject adds information to a fine-tuned EEG foundation model when task conditions that differ in social setting are classified in subjects that the model has never seen.

**Approach:** We propose GeoFusion, which averages the class probabilities of a fine-tuned EEG foundation model, LaBraM, and two graph networks. The graphs represent 21 EEG electrodes, 20 fNIRS channels, skin conductance, and heart rate. Attention between sensor pairs depends on the signals, the sensor types, and the scalp distance between scalp nodes. Then, its probabilistic form gives every edge a learned uncertainty and a geodesic prior. A matched comparison of the graph operators used in EEG graph models (graph convolution, a learned adjacency and graph attention) inside the same framework led to a second model, GeoFusion-GAT, selected post hoc, with deterministic attention in both graph branches. We used repeated team-grouped cross-validation on recordings from 40 ToMCAT sessions and compared both models with EEG foundation models (LaBraM and REVE), EEG-fNIRS fusion networks (DAMFNet, TSFNet, and BiSTF-Net), an EEG graph network (RGNN), alternative graph operators, and ablations of modality, cross-modal edges and geometry. Offline normalization used unlabeled data from held-out subjects.

**Main results:** On held-out teams, GeoFusion achieved 77.3% balanced accuracy for six-task classification, compared with 71.3% for fine-tuned LaBraM. The difference was +6.0 percentage points (95% team-bootstrap confidence interval [CI], 4.5 to 7.5). GeoFusion improved balanced accuracy over LaBraM on four of five classification problems after Holm correction. For *alone* versus *team* finger tapping, the difference was −0.8 percentage points (95% CI, −4.5 to 2.8). Also, adding the same graph branches to REVE increased balanced accuracy over REVE alone on four of five problems (significantly on three). Meanwhile, GeoFusion-GAT achieved 78.8% balanced accuracy on the six-task problem after its graph operators were selected post hoc using the same held-out results.

**Significance:** This work showed that a compact multimodal sensor graph could complement different EEG foundation models for offline classification of task conditions from single-subject recordings across held-out teams. Because the conditions also differed in stimuli, game rules and timing, the classification cannot be attributed to the social setting alone. After eye and muscle components were removed with independent component analysis, LaBraM lost up to 31.5 percentage points and the advantage of GeoFusion over it grew, so EEG-based classification of these conditions relied substantially on non-cortical activity. Comparing graph operators within the same fusion framework also showed that the accuracy gains from deterministic attention varied across tasks.

## 1. Introduction

People increasingly work in teams that include other people and intelligent agents. A system that could recognize from physiological signals whether a person is resting, working alone or with others, cooperating or competing, could adapt its support to the social situation, a goal shared by passive brain-computer interfaces and human-machine teaming [1]. Social interaction leaves traces in many physiological systems: cortical rhythms change when partners coordinate their actions, prefrontal hemodynamics differ between cooperation and competition, and autonomic arousal rises under social evaluation [2, 3]. Hyperscanning studies, which record several interacting people at once, have described these changes at the level of groups and of synchrony between brains [4–6]. Most of this work, however, averages over trials and participants. A different and harder question, and the one we address here, is whether task conditions that differ in social context can be classified from a few seconds of one person’s signals by a model that has never seen that person or their team.

No single sensor captures these changes well. Electroencephalography (EEG) resolves cortical rhythms on the scale of milliseconds but is easily contaminated by eye movements and muscle activity [7, 8]. Functional near-infrared spectroscopy (fNIRS) measures the slower hemodynamic response of the prefrontal cortex on a slower timescale than EEG. Portable fNIRS systems enable recordings in naturalistic and social settings [9]. However, head movement can disrupt contact between the optodes and the scalp, introducing motion artifacts [10]. Meanwhile, the recorded signal can also reflect systemic and extracerebral hemodynamics [11]. Skin conductance reflects sympathetic activity in the sweat glands [12], and heart rate captures cardiac responses to task stimuli [13]. Together with EEG and fNIRS, these measures capture different aspects of physiology on different timescales. These differences motivate encoding each type of signal separately before combining information across sensors to classify task conditions [14]. Then, the ToMCAT dataset was collected for exactly this setting [15]: 40 teams of three human subjects wore EEG and fNIRS caps together with skin conductance and electrocardiogram (ECG) sensors while they rested, tapped their fingers, viewed affective pictures *alone* or as a *team*, and played *cooperative* or *competitive* games. Several of its contrasts were designed to keep the activity similar and change the social setting, although the conditions also differ in stimuli, game rules and timing (Section 3.2). This makes ToMCAT a natural, if imperfect, test of whether such task conditions can be classified.

Decoding across people faces three difficulties. First, physiological signals vary strongly between individuals and sessions, so models that perform well within a subject often fail on new people [16]; a realistic evaluation must hold out whole participants, and in team data whole teams. Second, labeled multimodal datasets are small relative to the capacity of modern deep networks, which favors either compact models with strong inductive biases or models pretrained on much larger data. Third, what is decodable is not necessarily neural: in social tasks, eye movements, facial expressions, speech preparation and autonomic drift co-vary with the conditions and can be exploited by a classifier, so accuracy must be read together with controls and with statistics of the signals themselves.

Three lines of work address parts of this problem. EEG foundation models are pretrained on thousands of hours of recordings and then fine-tuned on a target task, the strategy behind recent progress in language and vision [17]; LaBraM [18] and REVE [19], pretrained on about 2,500 and 60,000 hours of EEG, are representative examples. These models transfer well, but they read EEG only and cannot use hemodynamic or autonomic information. Hybrid EEG-fNIRS networks take the opposite route: DAMFNet, TSFNet and BiSTF-Net fuse the two signals inside one network with convolutional branches, attention and cross-modal alignment [20–22]. They are trained from scratch, which map sensors onto image grids or channel strips, and they have been evaluated mainly within subjects on motor imagery and mental workload [23]. So, it is unknown whether they generalize across subjects in social tasks.

Furthermore, graph neural networks (GNNs) offer a third route. A multichannel recording is naturally a graph whose nodes are sensors with known positions on the head, and graph models can encode this structure explicitly [24, 25]. EEG graph networks learn or fix the connections between electrodes [26, 27], and graph attention and graph transformers let the connections depend on the signals, the types of the nodes and their distance [28–30]. Yet graph models for EEG rarely include other modalities; the few EEG-fNIRS graph models fuse the two signals for emotion recognition within subjects and do not include autonomic signals [31]. Graph models are also trained from scratch and are seldom combined with pretrained encoders, and their attention weights are often interpreted as explanations although they are shaped by the model’s design and are not causal [32, 33].

To our knowledge, no published model combines pretrained EEG representations with an explicit graph of EEG, fNIRS, and autonomic sensors. Also, multimodal models have not yet been evaluated on held-out subject teams in social tasks. Here, we ask whether a small graph model of the whole sensor array of one subject adds information to an EEG foundation model when task conditions are classified in teams that were never seen during training. Therefore, we propose GeoFusion, whose design addresses the three difficulties above: whole teams are held out, a compact graph that encodes sensor geometry is paired with a pretrained encoder, and accuracy is read against controls and model-free statistics. Specifically, each 8-s window is represented as a heterogeneous graph of 21 EEG electrodes, 20 fNIRS channels, skin conductance, and heart rate. The messages exchanged between every pair of sensors, that is, their transformed node features, are weighted by probabilistic geometric attention (PGA), which depends on the signals, the sensor types, and the scalp distance between the nodes. Then, it gives every edge a learned uncertainty pulled toward a prior that decays with distance. One GNN uses a single node per sensor to represent the full 8-s window, while the other uses one token per sensor in each 1-s segment. GeoFusion then averages the class probabilities from the two GNNs and fine-tuned LaBraM, giving all three branches equal weight. Because the branches are trained separately and fused without learned weights, the contribution of the graph can be measured directly. In a post hoc comparison that kept everything else fixed, we replaced the graph operator by the main alternatives used in EEG graph models (graph convolution [34], a learned adjacency as in DGCNN [26] and graph attention [28, 29]); deterministic attention in both graph branches gave a more accurate fusion, which we report as a second model, GeoFusion-GAT. Finally, we used model-free statistics of the same windows and the held-out attention to characterize task-associated signal differences and attention patterns.

The main contributions of this work are:

- We developed GeoFusion, a late fusion of a fine-tuned EEG foundation model with two sensor-level heterogeneous graphs of EEG, fNIRS and peripheral signals, whose probabilistic geometric attention gives every edge a learned uncertainty anchored to scalp geometry.
- We evaluated, on whole held-out teams, what the graph branches add to a fine-tuned foundation model (GeoFusion against LaBraM, and the same branches added to REVE), against three re-implemented EEG-fNIRS fusion networks and RGNN, with ablations of modality, cross-modal edges and geometry and controls for seed ensembling, calibration, normalization, timing, ocular and muscular artifacts and systemic fNIRS; a post hoc comparison of graph operators within the same framework identified GeoFusion-GAT, with deterministic attention in both graph branches.
- We characterized task-associated signal differences with model-free statistics of the same windows and described the held-out attention patterns against them, distinguishing likely neural from ocular, muscular, systemic and time-on-task contributions.

In addition, Section 2 reviews the physiological signatures of the ToMCAT tasks and the three lines of modeling work. Section 3 describes the dataset, the graph models, the fusion, the comparison models and the evaluation. Section 4 reports the results, Section 5 discusses what they reveal about the models and the signals, and Section 6 concludes.

## 2. Background and related work

### 2.1. Neural and physiological signatures of the ToMCAT tasks

Each ToMCAT task engages processes with known EEG signatures, which indicates what a decoder could use to distinguish conditions. Posterior alpha activity (8 to 13 Hz) decreases when visual input is processed and attention is engaged [35, 36], and during picture viewing this desynchronization grows with the arousal of the picture [37]. Sensorimotor mu and beta rhythms decrease during movement and its observation [38], although with sparse montages mu cannot be cleanly separated from posterior alpha [39], and frontal midline theta increases with cognitive control and performance monitoring [40]. Social coordination adds its own markers. Tognoli et al. described the phi complex, two components between 9.2 and 11.5 Hz over right centro-parietal cortex, one stronger during independent and one during coordinated movement when partners saw each other’s fingers [41]; joint tapping involves continuous mutual prediction [42], and frontal alpha distinguishes leaders from followers [43]. At the hemodynamic level, cooperation and competition engage partly different prefrontal and parietal networks [44], and fNIRS hyperscanning shows increased frontal coherence during cooperation [45, 46] and prefrontal changes during competition [47]. A model of one subject cannot measure synchrony between brains [4, 5], but it can use the single-brain changes that accompany it.

Task demands and emotional stimuli can also elicit autonomic responses. Emotional pictures evoke skin conductance responses that scale with arousal and an initial heart-rate deceleration during orienting [13, 48]; electrodermal activity more generally indexes sympathetic arousal [12, 49], and vagally mediated heart-rate variability reflects prefrontal regulation of autonomic state [50]. These signals aid decoding, but their confounds affect both a model and its interpretation. Frontal and temporal EEG picks up eye movements and blinks [7], broadband muscle activity [8, 51], and microsaccadic spike potentials in the gamma band [52]. fNIRS mixes cortical with extracerebral and systemic hemodynamics [11, 53, 54], speech changes end-tidal CO_2_ and thereby fNIRS [55], and short-separation channels or spatial filters are recommended to reduce these effects [56, 57]. Because each modality is informative and contaminated in a different way, combining them is attractive both for accuracy and for separating neural from non-neural contributions, which motivates the fusion approaches reviewed next.

### 2.2. Hybrid EEG-fNIRS fusion networks

Early hybrid EEG–fNIRS decoders combined features extracted separately from the two modalities [58, 59]. More recent networks learn features from both signals and combine them at intermediate stages: **DAMFNet** [20] processes each modality with multi-scale strip convolutions and re-weights the feature maps with squeeze-and-excitation attention at two fusion nodes [60]. **TSFNet** [21] interpolates both signals onto scalp images processed by three-dimensional convolutions, forms a joint EEG-fNIRS attention map and refines it with cross-attention. **BiSTF-Net** [22] adds bidirectional cross-attention at every level, aligns fNIRS to EEG in time and fuses the two modality tokens with a transformer block. Meanwhile, to cover the hemodynamic delay, TSFNet and BiSTF-Net pair each EEG window with fNIRS windows up to 10 s later. All three networks were evaluated on the Berlin EEG-fNIRS datasets [23] with within-subject or cross-session splits, and none includes autonomic signals. Unlike these networks, GeoFusion explicitly represents each channel as a node. These studies also leave open how the models perform when entire teams are held out and whether adding peripheral measurements improves classification.

### 2.3. Graph neural networks for EEG

GNNs treat each sensor as a node and exchange information along edges. Graph convolution propagates node features with a fixed normalized adjacency [34], and simple graph convolution removes the nonlinearities between hops [61]. Graph attention instead learns edge weights from the node features [28], and graph transformers add structural biases, such as distance, to dense attention [29]; heterogeneous graph transformers further let attention depend on node and edge types [30]. Most EEG graph models use graph convolution with a fixed or learned adjacency. DGCNN learns an electrode adjacency matrix jointly with the classifier [26]. **RGNN** initializes a learnable adjacency using electrode distance and links between symmetric electrodes. Its original evaluation included cross-subject EEG emotion recognition [27]. Both models were developed as standalone EEG classifiers and use deterministic edge weights. Like the EEG-fNIRS fusion networks, these graph models are trained from scratch on the target data, which limits what they can learn from small datasets, and none expresses how certain an edge weight is; Bayesian attention modules address the latter by treating attention weights as random variables with a learned distribution and a prior [62].

### 2.4. EEG foundation models

EEG foundation models address the scarcity of labeled data by pretraining on large unlabeled corpora. After early large-scale EEG transformers [63, 64], LaBraM [18] cuts each channel into one-second patches, learns a vector-quantized tokenizer from spectral targets and pretrains a 12-layer transformer by masked token prediction; electrodes are identified by learned channel embeddings. EEGPT [65] and CBraMod [66] change the pretraining objective and the organization of attention. REVE [19] pretrains a masked autoencoder on 60,000 hours from 25,000 subjects and encodes each patch with Fourier features of the electrode’s three-dimensional coordinates and its time index, so that it adapts to any montage. Geometry thus enters REVE as an absolute position of each token rather than as a relation between sensors, and, like LaBraM, REVE reads EEG only. Such foundation models thus bring pretrained EEG representations but neither relational geometry nor other modalities, whereas multimodal graph models bring the reverse. Specifically, we asked whether their predictions could be improved by adding a graph that also uses fNIRS, skin conductance, and heart rate and explicitly encodes distances between scalp sensors. GeoFusion, described next, was designed to answer this question: it keeps a fine-tuned EEG foundation model unchanged and adds two such graph branches by averaging their class probabilities.

### 2.5. Position of this work

The proposed GeoFusion model draws on all three lines (Table A3 compares how each represents sensors, geometry, and cross-modal interaction). Its graph keeps every EEG and fNIRS sensor as a node at its position on the head. Also, it enables any EEG electrode to exchange feature messages with any fNIRS channel or physiological signal through attention that depends on the signals, the sensor types, and the geodesic distance. Further, skin conductance and heart rate enter the same graph as two separate nodes. The type and distance terms follow graph transformers [29, 30], and the probabilistic variant adds a learned uncertainty and a distance prior to each edge. Compared with the EEG-fNIRS fusion networks, the relation between individual sensors is represented explicitly; compared with RGNN and earlier EEG-fNIRS graph fusion [31], the graph contains physiological signals and its edge weights change with every window; and compared with LaBraM and REVE, geometry is relational and the model reads hemodynamic and autonomic signals. GeoFusion pairs the graph with an EEG foundation model rather than replacing it, and all models are evaluated on whole held-out teams. Whether these design choices translate into accuracy improvements is tested on identical folds and discussed in the Results section.

## 3. Materials and methods

### 3.1. Overview

The proposed GeoFusion classifies recordings from individual subjects by averaging class probabilities from three independently trained branches (Figure 1, Table 1): (i) The recordings of each subject are first cut into 8-s windows and normalized within the subject without using labels (Sections 3.2 and 3.3). (ii) Each window is represented as a graph of that subject’s 43 sensors, and two graph networks, one that treats every sensor as a node (Geo-PGA) and one that treats every sensor in each 1-s segment as a token (ST-PGA), turn the graph into class probabilities (Sections 3.4 to 3.7). (iii) A fine-tuned EEG foundation model, LaBraM, classifies the EEG of the same window, and the class probabilities of the three branches are averaged to give GeoFusion (Section 3.8). (iv) The graph operator is then replaced, post hoc, by graph convolution, a learned adjacency (as in DGCNN) and deterministic graph attention, the main operators of EEG graph models, to identify the most accurate design, which defines GeoFusion-GAT (Section 3.9), and all models are compared with published methods on identical folds of held-out teams (Sections 3.10 to 3.12).

**Figure 1.**
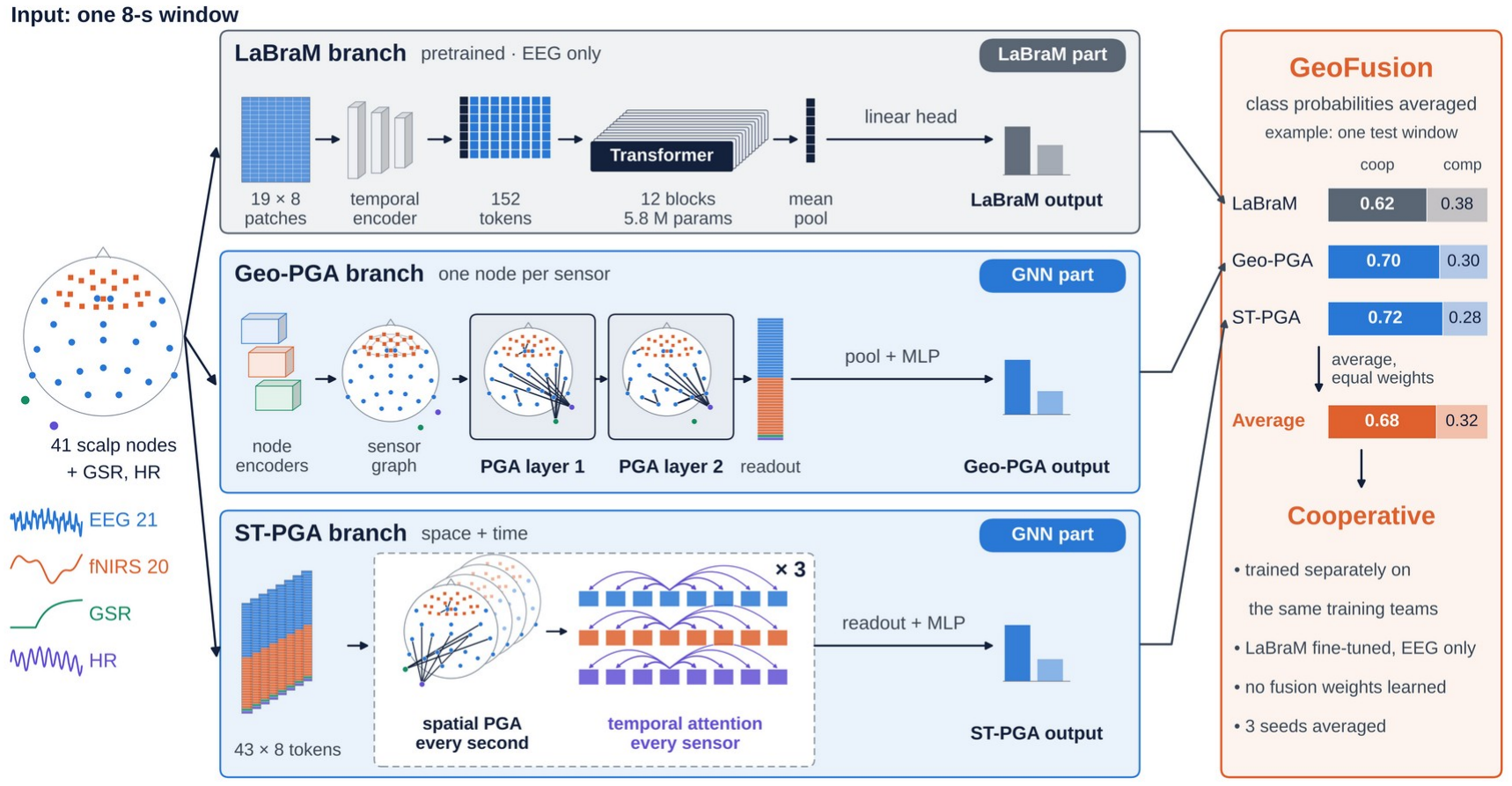
Architecture of GeoFusion. The LaBraM branch (top) tokenizes the 19 EEG channels used by LaBraM into 1-s patches and is fine-tuned end to end. The node-level graph (middle) encodes each of the 43 sensors into one node and applies two attention layers. The spatio-temporal graph (bottom) keeps one token per sensor in each 1-s segment and alternates attention across sensors with attention across time. GeoFusion averages the class probabilities from fine-tuned LaBraM and the two probabilistic graph branches and uses probabilistic attention (PGA). GeoFusion-GAT, derived from the operator comparison (Section 3.9), uses deterministic attention (GAT) in both graph branches, selected post hoc using the held-out results.

**Table 1.** GeoFusion training and evaluation procedure. Each repeat used five team-grouped folds. Supervised fitting excluded the held-out teams in each fold. Offline normalization used unlabeled recordings from held-out subjects. The operator used in GeoFusion-GAT was selected from the held-out results, so comparisons involving this variant were post hoc.

| **Step** | **Procedure** | **Section** |
|---|---|---|
| 1 | Cut each subject's recordings into 8-s state or picture-locked windows. Normalize each subject's signals without labels. | 3.2, 3.3 |
| 2 | Represent each window as a complete graph of the subject's 21 EEG nodes, 20 fNIRS nodes, and two peripheral nodes. Record sensor types and presence masks. Compute geodesic distances between scalp nodes. | 3.4 |
| 3 | Encode each sensor's signal into a node vector with modality-specific encoders. | 3.5 |
| 4 | Exchange node features between sensors (message passing) with probabilistic geometric attention: Geo-PGA (one node per sensor) and ST-PGA (one token per sensor in each 1-s segment). Train Geo-PGA and ST-PGA with cross-entropy and a Kullback-Leibler (KL) penalty that regularizes the attention distributions toward the prior. | 3.6, 3.7 |
| 5 | Fine-tune LaBraM on the EEG of the same windows. | 3.8 |
| 6 | Average the class probabilities across three-seed repeats within each branch, then average the three branch means with equal weights: GeoFusion. | 3.8 |
| 7 | Replace the graph operator by GCN, learned adjacency, deterministic attention or none. Use the selected deterministic attention operator in both graph branches to form GeoFusion-GAT. | 3.9 |
| 8 | Evaluate all models on the same team-grouped partitions within each repeat. Use team-level bootstrap resampling to estimate uncertainty. | 3.10–3.12 |

### 3.2. Dataset and tasks

#### Participants

We used recordings from 40 sessions in the publicly available ToMCAT dataset [15]. Each session had three computer stations, yielding 120 station slots and 102 non-confederate participant IDs. Eighteen sessions included two non-confederate subjects; the remaining station slots were filled by confederates, whose recordings were not analyzed. Synchronized recordings were processed for 101 subjects, of whom 95 contributed EEG-eligible windows to the six-task analysis. The subjects were healthy adult volunteers (median age 19 years, range 18 to 43) without major physical limitations; their self-reported characteristics, including handedness, history of concussion and psychoactive medication, are summarized in Table B10. Table 2 reports the number of windows, teams, and subjects for each classification problem.

**Table 2.** Classification problems and analysis samples. Windows are those with usable EEG; teams and participants are those contributing at least one window. Team-level comparisons use the teams with windows of every class (39 of 40 for some problems). The valence and arousal problems are described in Table B4.

| **Problem** | **Classes** | **Window type** | **Windows** | **Teams** | **Subjects** |
|---|---|---|---|---|---|
| Six tasks | 6 tasks | state | 12,197 | 40 | 95 |
| Rest vs view | rest / view alone | state | 5,461 | 40 | 94 |
| Coop vs comp | competitive / cooperative | state | 2,847 | 40 | 93 |
| Alone vs team (pictures) | alone / team | picture-locked | 2,717 | 40 | 95 |
| Alone vs team (tapping) | alone / team | state | 365 | 39 | 92 |
| Four states | 4 states | state | 11,832 | 40 | 95 |

#### Acquisition

Each subject wore a cap with 21 EEG electrodes and 20 fNIRS source-detector channels over frontal and prefrontal cortex, together with skin conductance (GSR) and ECG sensors, from which heart rate (HR) was derived (electrode list in Appendix A; acquisition settings in [15, Appendix H]). Meanwhile, all streams share the dataset’s common timestamps. ToMCAT also provides eye tracking, speech and game recordings; we used only the four physiological signals, because gaze, speech and game state record the task and its social setting directly.

#### Task protocol

The six tasks used followed a fixed order: rest, finger tapping, individual picture viewing, team picture viewing, competitive ping-pong, and cooperative ping-pong. In the rest task, subjects sat quietly for five minutes. In the finger tapping task, they tapped independently in individual blocks and attempted to synchronize with teammates in team blocks [15, 41]. In the individual picture viewing task, each picture from the International Affective Picture System [67] followed a 1-s black screen and a 0.5-s fixation cross, stayed on the screen for 5 s and was rated for valence and arousal [68]. In the team picture viewing task, the three teammates viewed each picture in silence, then discussed it and gave one shared rating. Finally, they played a 2-min mouse-controlled ping-pong game in a competitive version (one against one) and a cooperative version (three teammates against an artificial agent). Paddle layout and ball speed also differed between the two game conditions [15].

### 3.3. Preprocessing, windows and decoding problems

#### Signal preprocessing

EEG was re-referenced to the common average, band-pass filtered between 0.1 and 75 Hz and notch filtered at 60 Hz; a narrow, recording-specific artifact peak between 15 and 25 Hz was removed when present (Appendix A), bad channels were interpolated, and the signal was kept at 200 Hz. Meanwhile, the fNIRS inputs comprised oxygenated and deoxygenated hemoglobin (HbO, HbR) for each source-detector channel. GSR and HR (derived from ECG R peaks) were also used. The fNIRS and peripheral time series were represented at 10 Hz. Each model window used measurements from the same time interval across modalities.

#### Windows

Two kinds of 8-s windows were used. State windows tile each task without overlap and describe the ongoing activity, including the discussion in the team affective task; when a recording (one subject in one task) yielded more than 40 such windows, 40 evenly spaced windows were kept, so that long tasks do not dominate the sample. Picture-locked windows run from 1 s before to 7 s after the onset of a picture; because the team discussion starts about 7.5 s after onset, these windows end before it (Figure A1B). Every window contains the 21 EEG and 20 fNIRS scalp channels and the two peripheral signals (GSR and HR) of the same 8-s interval, with the concurrent fNIRS and no lag. Windows whose cleaned EEG had a robust standard deviation above 60 µV were excluded, so all models, including the EEG-only ones, were scored on the same windows. The EEG of three subjects was flat (robust standard deviation below 0.5 µV) and passed this criterion; their windows were kept, and Section 4.5 reports the effect of removing them.

#### Normalization

Normalization used no labels and was fitted per subject on all of that subject’s windows from every task, including the windows of held-out subjects. fNIRS (each channel and chromophore), GSR and HR were robustly z-scored with the subject’s median and median absolute deviation and clipped at ±20. For EEG, a channel-specific robust scale (the median absolute deviation over an evenly spaced subsample of 40 to 80 of the subject’s windows) was computed for every subject, and each channel was rescaled to the median of these scales over all subjects of the cohort, held-out subjects included, and clipped at ±3 mV; this rescaled EEG was the input of every model. Each branch then applied its own input scaling: the graph EEG encoders divided the waveform by 50 µV and clipped it at ±20, the fNIRS and peripheral encoders clipped the standardized traces at ±10, LaBraM received the EEG in units of 0.1 mV clipped at ±10, and REVE scaled each window by its robust standard deviation and clipped it at ±15 (Table A1). Log band power, used by the graph encoders and the band-power baselines, was z-scored per subject and clipped at ±6. Because this transductive step sees the unlabeled windows of held-out subjects, we also report a normalization computed only from tasks outside the contrast and a version with dataset-wide constants instead of per-subject statistics (Section 3.12).

#### Classification problems

**Throughout, a task is one of the six ToMCAT recording tasks, a classification problem is one of the decoding problems defined here, and a contrast is one of the four binary problems. We analyze five main problems (Table 2).** The six-task problem distinguishes rest, finger tapping, the individual and team picture tasks, and competitive and cooperative ping-pong using state windows. The four binary problems were rest versus the individual picture task, competitive versus cooperative ping-pong, individual versus team picture viewing, and individual versus team finger tapping. It should be noted that the picture-viewing contrast used picture-locked windows, while the other binary problems used state windows. A secondary four-state classification problem (rest, individual picture viewing, team discussion, and game play) and the valence and arousal analyses for individually rated pictures are reported in Table B4.

### 3.4. The sensor graph

Each window is represented as a graph *G*=(*V, E*) with *N* =43 nodes: 21 EEG electrodes, 20 fNIRS channels, GSR, and HR. The graph contains the sensors of a single person; teammates are not linked. It is complete, so every present node can send messages to every present node, including itself, and the model learns which of these connections matter. EEG positions follow the 10-05 template and each fNIRS channel sits at the midpoint of its source and detector; all positions are projected onto a sphere fitted to the sensors (radius *r* =9.8 cm). For two scalp nodes with unit position vectors *p̂_i_* and *p̂_j_*, the distance along the scalp is the geodesic

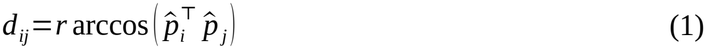

whereas distances that involve a peripheral node are undefined. Each node also has a type *τ* (*i*) *∈* {*EEG, fNIRS, GSR, HR* }, which gives 16 directed edge types, and a presence indicator *m_i_ ∈* {0, 1 } that removes sensors missing from a window. Node types and scalp geometry were fixed across windows. Features and presence masks varied by window.

### 3.5. Node encoders

Before any message is passed, the signal of each sensor is summarized into a vector by an encoder specific to its modality, with weights shared across sensors of the same type. The EEG encoder applies a temporal convolution to eight one-second patches and concatenates the result with the log band power of each patch in five bands, i.e., delta, theta, alpha, beta, and gamma (Appendix A) and with the per-subject z-scored log band power of the window. The fNIRS, GSR and heart-rate encoders apply small strided convolutions to their traces (HbO and HbR for fNIRS) and append the level, variability and slope of each signal. With *x_i_* the encoder output, the initial state of node *i* sums what the node measures, which node it is, what type it is and where it is:

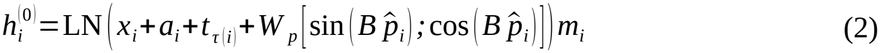

Here LN is layer normalization, *a_i_* a learned identity embedding, *t_τ(i)_* a learned type embedding, and the last term a random Fourier encoding of the position [69] with a fixed matrix *B∈ R*^16*×*3^ (entries drawn from *N* (0, 2^2^)) and a learned projection *W_p_*; peripheral nodes have no position term.

### 3.6. Probabilistic geometric attention (Geo-PGA)

Geo-PGA updates the node states with two layers of attention. In each layer, every node collects messages from all present nodes, and the weight given to each message is computed in four steps: the pair of sensors is scored, an uncertain weight is drawn around that score, the weights are normalized to aggregate the messages, and during training the weights are kept close to a prior that favors nearby sensors (Figure A2). We describe the steps for layer *l* and attention head *k* =1 *,…, K* .

**Step 1: scoring a pair of sensors.** The score of the message from node *j* to node *i* combines what the two nodes contain, what types they are and how far apart they are, as in graph transformers [29, 30]:

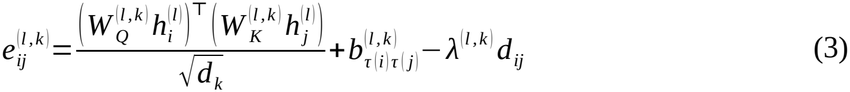

The first term compares a query of node *i* with a key of node *j*, obtained with learned projections 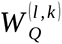 and 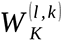 (*d_k_* is the dimension per head); below we drop the superscripts (*l, k*) where they are not needed. The second, 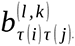, is a learned bias for each of the 16 edge types, so that, for example, EEG-to-fNIRS messages can be favored or suppressed as a whole. The third lowers the score linearly with the geodesic distance through a learned slope *λ*^(*l,k*)^ (initialized at 0.05), as in ALiBi [70]; it is dropped when the distance is undefined, and *d_ii_*=0.

**Step 2: drawing an uncertain weight.** Instead of using the score as a fixed weight, PGA treats the log weight as a Gaussian random variable whose mean is set by the score, following Bayesian attention modules [62] and variational attention [71]:

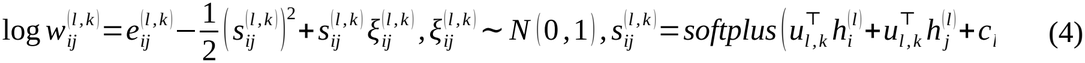

The scale *s_ij_* is the uncertainty of the edge. It is computed from the states of both nodes with a learned vector *u_l,k_* and offset *c_l,k_*, is symmetric in *i* and *j*, and is learned together with the rest of the model; the correction correction 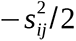 keeps the expected unnormalized weight equal to exp (*e_ij_*). A fresh noise value *ξ* is drawn for every edge, head and layer at every training step, so edges with large *s_ij_* contribute variable messages and edges with small *s_ij_* stable ones.

**Step 3: passing messages.** The weights are normalized over the present nodes *N* (*i*), including node *i* itself, and used to average the values 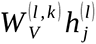 of the senders:

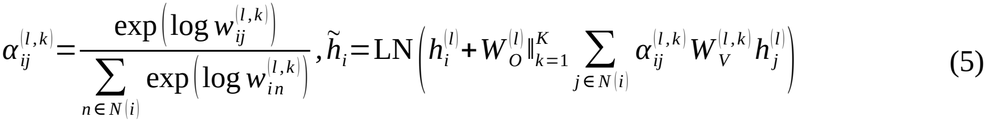

where ‖ concatenates the *K* heads and 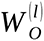 projects them back to the hidden size. After normalization, the attention of a node is a sample from a logistic-normal distribution whose mean is close to, but not equal to, the softmax of the scores. A residual feed-forward block completes the layer 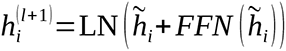.

**Step 4: keeping attention close to the scalp geometry.** During training, a Kullback-Leibler (KL) penalty pulls the distribution of every log weight toward a geometric prior with mean *π_ij_* =−(*d_ij_* / *σ*)^2^ (*σ* =4 cm) and scale *s*_0_ =1:

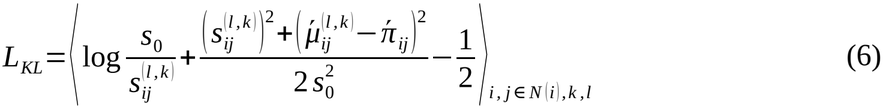

Equation 6 is the closed-form KL divergence between two Gaussians: one whose mean is the row-centered mean of the log weight and whose scale is the edge’s own noise scale, and the prior, whose mean is the row-centered geometric prior and whose scale is the common prior scale; 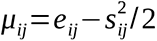 is the mean of the log weight, the bars denote centering over *N* (*i*) (the softmax is unchanged by a common shift of a row, so only the relative pattern of weights is regularized), and the angle brackets denote the mean over valid edges, and heads within each layer followed by summation across layers. The penalty has two effects: it keeps attention local unless the data favor a distant partner, and it keeps the uncertainties near the prior scale unless the data require otherwise. Because the prior log weight falls quadratically with distance, it acts almost as a soft local mask (at 8 cm its weight is *e*^−4^ relative to a self-loop). Scalp distance is undefined for edges involving the GSR or HR nodes. We assign these edges a prior mean of *π_ij_*=−1, equal to that of a scalp edge at a geodesic distance *σ* =4 cm. For a given scalp receiver, the prior therefore favors messages from the GSR and HR nodes over messages from scalp nodes more than 4 cm away, which make up 93% of scalp pairs. This preference should be considered when interpreting the learned attention weights.

#### Readout and training

After *L*=2 layers, the node states are pooled in two ways, by attention pooling with weights *β_i_* computed from a learned query *q*, and by a masked mean, and the concatenation is classified by a two-layer perceptron:

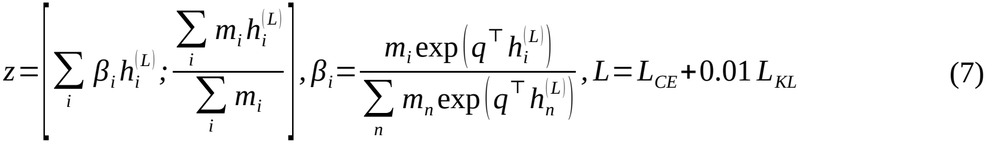

*L_CE_* is class-weighted cross-entropy with label smoothing 0.05, and the KL term enters with weight 0.01, so it acts as a regularizer rather than as full posterior inference. At test time ten attention samples are drawn and their class probabilities averaged, and the displayed maps instead normalized the expected unnormalized weights (equivalently, we apply softmax to the scores before the variance correction, rather than setting *ξ_ij_*=0). Geo-PGA has about 165 thousand parameters (hidden size 64, *K* =4 heads, *d_k_* =16); training settings are listed in Table A1.

### 3.7. Spatio-temporal graph (ST-PGA)

Geo-PGA summarizes each sensor over the whole 8-s window. To let the graph follow how relations between sensors evolve within the window, ST-PGA keeps one token per sensor in each 1-s segment (43 *×* 8 tokens): EEG tokens come from the patch encoder, while fNIRS and peripheral tokens from 1-s segments of their encoders, with a learned time embedding and missing sensors masked as in Equation 5. Each of the three blocks applies the attention (Section 3.6) across sensors within every second and then standard self-attention across the eight seconds within every sensor [72]. After the final block, the eight tokens are averaged for each present sensor to obtain one vector per sensor. Then, we pool across present sensors using both attention pooling and a masked mean, as in Equation 7. In this case, ST-PGA has about 523 thousand parameters (hidden size 96, KL weight 0.01).

### 3.8 Foundation-model branch and late fusion (GeoFusion)

**LaBraM branch.** We initialized LaBraM with the publicly released LaBraM-Base checkpoint [18] (about 5.8 million parameters) and fine-tuned it end to end using the ToMCAT adaptation described in Appendix A. We divided each 8-s window into eight 1-s patches per electrode for the 19 electrodes in the LaBraM vocabulary. We averaged the 152 output patch tokens, applied layer normalization and used a linear classifier (AdamW, peak learning rate 5 *×* 10^−4^, layer-wise decay 0.65, batch 128, at most 20 epochs with early stopping on the inner validation set; Section 3.11).

**Late fusion. We chose late fusion because it keeps the pretrained foundation model intact, so any EEG foundation model can be paired with the same graph branches (tested with REVE), needs no fusion weights fitted on a small dataset, and makes the contribution of the graph directly measurable. Our question was whether the graph is complementary to a foundation model, not which joint network is most accurate; feature-level fusion is evaluated separately (Table B5). Every branch is trained independently** with three random seeds (repeats), where “three seeds” always denotes the average of their class probabilities. A fusion averages the branches with equal weights:

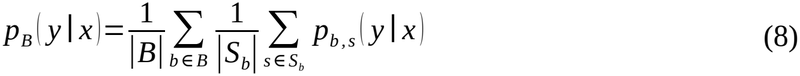

where *B* is the set of branches, *S_b_* is the seeds of branch *b*, and *p_b,s_* is the class probabilities of seed *s* of branch *b*. Specifically, the primary **GeoFusion** is *B*={*LaBraM, Geo* - *PGA, ST* - *PGA* }, which was specified before the comparison of graph operators. No fusion weight is learned and nothing is tuned on test folds, so the difference between GeoFusion and LaBraM measures what the graph branches add. The “GNN part” denotes the average of the two graph branches without the foundation model. We also evaluated two-stage feature fusion with frozen, fold-specific LaBraM tokens (Table B5). In each fold, we fine-tuned LaBraM on the corresponding training teams, cached its patch tokens and used those tokens to train the spatio-temporal graph while keeping LaBraM fixed.

### 3.9. From GeoFusion to GeoFusion-GAT: comparison of graph operators

To test whether accuracy depends on the message-passing operator, we kept the encoders, readout, training and data of Geo-PGA fixed and replaced only the message-passing operator by the main operators used in EEG graph models: graph convolution (GCN [34]), a learned adjacency (DGCNN [26]) and deterministic graph attention [28, 29]. Because the KL penalty applies only to probabilistic attention, these models were trained with the class-weighted cross-entropy alone. **Geo-GCN** uses a fixed normalized adjacency with Gaussian geodesic weights exp (−(*d_ij_* / *σ*)^2^), peripheral nodes connected to all nodes with weight 0.2, and self-loops [34]. **Geo-DGCNN** learns the adjacency as a free matrix initialized from the Geo-GCN adjacency, in the style of DGCNN [26]. **Geo-GAT uses deterministic scaled dot-product attention with biases for the sender-receiver sensor types and for the geodesic distance between scalp nodes (Equations 3 and 5) and sets** log *w_ij_*=*e_ij_*: there is no sampling, no uncertainty and no prior. We call this operator GAT for brevity, although its scaled dot-product form follows graph transformers rather than the additive attention of GAT and GATv2 [28, 73]. The **node MLP** removes message passing altogether. The operator with the best held-out fusion accuracy, deterministic attention, was then also used in the spatio-temporal branch (ST-GAT, identical to ST-PGA otherwise), which defines **GeoFusion-GAT**, *B*={*LaBraM, Geo* - *GAT, ST* - *GAT* }. We also report the mixed set with Geo-GAT and ST-PGA and both fusions with REVE in place of LaBraM. All comparisons involving the GAT-based fusions are post hoc.

### 3.10. Comparison models

#### EEG-fNIRS fusion networks

We re-implemented DAMFNet [20], TSFNet [21] and BiSTF-Net [22] following their descriptions, with the changes needed for ToMCAT (Table A2): 8-s instead of 3-s windows, our 21 EEG electrodes and 20 fNIRS channels (HbO and HbR as two input channels) and, for TSFNet and BiSTF-Net, 16 by 16 scalp images from a Gaussian radial-basis interpolation of the sensors. ToMCAT windows contain only the concurrent fNIRS, so the lagged fNIRS windows of TSFNet and BiSTF-Net were not available; their auxiliary losses and regularizers were kept with their published loss weights. **EEG graph and foundation-model comparators. RGNN [27] was re-implemented on per-subject standardized EEG band power (implementation in Table A2), and REVE-Base [19]** (about 69 million parameters) was fine-tuned end to end on our 21 electrodes and their coordinates with the authors’ released code and weights (Appendix A). **Other baselines** were EEGNet [74], a frozen LaBraM probe, logistic regression on log band power (EEG only, and with fNIRS, GSR and HR summaries), and the average of LaBraM with that multimodal regression. Matched models shared outer folds. Neural models used inner validation and early stopping. Logistic regressions used standardized features, balanced class weights and fixed C = 0.1 on the outer training set. Tables 3–5 report repeat counts for the models shown.

**Table 3.** Balanced accuracy (%) with 95% team-bootstrap intervals on held-out teams. Seeds: number of repeats averaged per branch. Best value per column in bold. Δ rows: difference in pp with team-bootstrap *p*.

| **Model** | **Seeds** | **Six tasks** | **Rest vs View** | **Coop vs Comp** | **Alone vs Team (pictures)** | **Alone vs Team (tapping)** |
|---|---|---|---|---|---|---|
| *Foundation models* |  |  |  |  |  |  |
| LaBraM (fine-tuned) | 3 | 71.3 [66.6, 75.4] | 80.4 [76.9, 83.7] | 88.4 [84.8, 91.3] | 79.9 [76.5, 83.1] | 70.9 [66.7, 75.1] |
| REVE (fine-tuned) | 3 | 71.4 [66.9, 75.3] | 78.2 [74.2, 82.0] | 90.9 [87.9, 93.4] | 83.6 [80.4, 86.6] | 73.1 [68.3, 77.7] |
| *Graph branches* |  |  |  |  |  |  |
| Geo-PGA | 3 | 71.2 [66.7, 75.2] | 83.1 [79.4, 86.4] | 87.2 [84.1, 89.8] | 82.9 [79.9, 85.5] | 69.8 [65.0, 74.5] |
| Geo-GAT | 3 | 73.6 [69.1, 77.6] | 84.5 [80.8, 87.8] | 86.8 [83.5, 89.7] | 83.3 [80.4, 86.1] | 69.0 [64.9, 73.4] |
| ST-PGA | 3 | 74.0 [69.1, 78.3] | 84.1 [80.3, 87.3] | 85.3 [81.9, 88.5] | 81.8 [78.9, 84.6] | 72.0 [66.6, 77.4] |
| ST-GAT | 3 | 75.0 [70.3, 79.1] | 84.0 [80.5, 87.2] | 88.4 [84.8, 91.5] | 83.4 [80.1, 86.5] | 70.7 [65.6, 75.6] |
| GNN part (Geo-PGA + ST-PGA) | 3/3 | 74.2 [69.3, 78.4] | 84.3 [80.5, 87.6] | 88.3 [85.2, 91.0] | 83.3 [80.2, 86.2] | 70.9 [65.5, 76.1] |
| *Fusions* |  |  |  |  |  |  |
| LaBraM + Geo-PGA | 3/3 | 77.1 [72.6, 81.0] | 84.1 [80.7, 87.2] | 90.2 [86.9, 93.0] | 84.8 [81.8, 87.4] | 71.2 [66.9, 75.4] |
| **GeoFusion** (LaBraM + Geo-PGA + ST-PGA) | 3/3/3 | 77.3 [72.5, 81.5] | 86.3 [82.6, 89.4] | 90.1 [86.8, 92.8] | 85.1 [82.0, 87.8] | 70.1 [65.1, 75.1] |
| LaBraM + Geo-GAT + ST-PGA | 3/3/3 | 77.9 [73.2, 81.8] | 86.5 [82.9, 89.7] | 90.0 [86.7, 92.8] | 85.5 [82.5, 88.2] | 69.6 [64.8, 74.3] |
| GeoFusion-GAT (LaBraM + Geo-GAT + ST-GAT) | 3/3/3 | 78.8 [74.2, 82.7] | **86.6 [83.0, 89.7]** | 90.5 [87.1, 93.2] | 87.1 [84.4, 89.5] | 69.6 [65.2, 74.0] |
| GeoFusion without geometry | 3/3/3 | 78.1 [73.5, 81.9] | 85.3 [81.8, 88.4] | 90.0 [86.6, 92.7] | 87.0 [84.2, 89.4] | 70.1 [65.2, 74.9] |
| GeoFusion with REVE (REVE + Geo-PGA + ST-PGA) | 3/3/3 | 78.1 [73.4, 82.1] | 85.9 [82.2, 89.1] | 91.8 [88.6, 94.3] | 86.4 [83.4, 89.3] | 72.3 [67.1, 77.2] |
| REVE + Geo-GAT + ST-GAT | 3/3/3 | **79.1 [74.6, 82.9]** | 86.4 [83.0, 89.4] | **92.4 [89.1, 95.1]** | **87.6 [84.9, 90.1]** | 73.4 [68.8, 78.0] |
| LaBraM + REVE | 3/3 | 74.1 [69.5, 78.0] | 81.7 [78.0, 85.1] | 91.7 [88.6, 94.2] | 84.5 [81.2, 87.5] | 70.9 [65.7, 75.9] |
| LaBraM + band-power LR | 3/1 | 73.4 [68.6, 77.5] | 83.4 [80.2, 86.3] | 86.7 [82.7, 90.0] | 85.7 [83.0, 88.0] | **81.6 [76.6, 86.3]** |
| *Differences (pp, p)* |  |  |  |  |  |  |
| GeoFusion − LaBraM |  | +6.0 (< 0.001) | +5.8 (< 0.001) | +1.8 (0.002) | +5.2 (< 0.001) | −0.8 (0.700) |
| GeoFusion-GAT − LaBraM |  | +7.5 (< 0.001) | +6.1 (< 0.001) | +2.1 (< 0.001) | +7.2 (< 0.001) | −1.4 (0.451) |
| GeoFusion-GAT − GeoFusion |  | +1.4 (< 0.001) | +0.3 (0.375) | +0.4 (0.325) | +2.0 (< 0.001) | −0.5 (0.761) |
| LaBraM + Geo-GAT + ST-PGA − GeoFusion |  | +0.5 (0.048) | +0.3 (0.219) | −0.1 (0.709) | +0.4 (0.320) | −0.5 (0.714) |
| *Expected calibration error (%)* |  |  |  |  |  |  |
| LaBraM |  | 3.1 | 7.0 | 2.3 | 5.3 | 5.5 |
| GeoFusion |  | 12.1 | 6.0 | 5.9 | 4.7 | 9.2 |
| GeoFusion-GAT |  | 12.1 | 5.9 | 4.9 | 5.4 | 8.3 |

**Table 4.** ToMCAT-adapted comparators and fusion models on identical folds (balanced accuracy, %, with 95% team-bootstrap intervals). Seeds: number of repeats per member/branch. Fusion networks and Geo-PGA (EEG + fNIRS) use the same two modalities; RGNN and Geo-PGA (EEG) use EEG only.

| **Model** | **Seeds** | **Six tasks** | **Rest vs View** | **Coop vs Comp** | **Alone vs Team (pictures)** | **Alone vs Team (tapping)** |
|---|---|---|---|---|---|---|
| DAMFNet (EEG + fNIRS) | 3 | 69.2 [65.0, 73.0] | 77.1 [73.7, 80.2] | 91.9 [88.5, 94.6] | 84.6 [81.9, 87.1] | 70.7 [65.2, 75.9] |
| TSFNet (EEG + fNIRS) | 3 | 58.2 [53.6, 62.4] | 73.6 [69.2, 77.6] | 74.0 [69.9, 77.5] | 77.6 [74.4, 80.5] | 68.5 [63.0, 73.7] |
| BiSTF-Net (EEG + fNIRS) | 3 | 59.0 [54.6, 62.9] | 69.9 [66.7, 72.9] | 70.2 [66.4, 73.4] | 75.0 [72.3, 77.5] | 63.8 [58.2, 69.2] |
| Geo-PGA (EEG + fNIRS) | 1 | 66.2 [61.6, 70.3] | 78.8 [75.3, 81.9] | 80.1 [76.4, 83.6] | 80.2 [77.1, 83.1] | 64.7 [60.3, 68.9] |
| RGNN (EEG band power) | 1 | 45.3 [42.3, 48.1] | 77.8 [75.1, 80.4] | 55.7 [52.8, 58.6] | 76.6 [73.4, 79.7] | 68.2 [62.6, 73.8] |
| Geo-PGA (EEG) | 1 | 65.0 [60.1, 69.3] | 76.8 [73.6, 79.7] | 80.3 [76.2, 84.0] | 75.5 [71.8, 78.9] | 63.3 [59.3, 67.3] |
| REVE (fine-tuned) | 3 | 71.4 [66.9, 75.3] | 78.2 [74.2, 82.0] | 90.9 [87.9, 93.4] | 83.6 [80.4, 86.6] | 73.1 [68.3, 77.7] |
| LaBraM (fine-tuned) | 3 | 71.3 [66.6, 75.4] | 80.4 [76.9, 83.7] | 88.4 [84.8, 91.3] | 79.9 [76.5, 83.1] | 70.9 [66.7, 75.1] |
| LaBraM + DAMFNet | 3/3 | 75.0 [70.3, 78.9] | 80.9 [77.6, 84.1] | **92.2 [88.9, 94.9]** | 86.1 [83.4, 88.3] | **73.9 [68.7, 78.8]** |
| LaBraM + TSFNet | 3/3 | 72.0 [67.3, 76.0] | 80.2 [76.5, 83.6] | 88.4 [84.8, 91.5] | 81.9 [78.5, 84.9] | 70.1 [65.5, 74.6] |
| LaBraM + BiSTF-Net | 3/3 | 72.4 [67.9, 76.4] | 79.8 [76.4, 82.9] | 87.7 [84.1, 90.8] | 82.1 [79.3, 84.7] | 70.7 [65.2, 76.1] |
| LaBraM + Geo-PGA (EEG + fNIRS) | 3/1 | 74.0 [69.4, 78.1] | 82.3 [79.1, 85.3] | 88.0 [84.5, 91.1] | 82.6 [79.6, 85.4] | 71.2 [67.5, 74.9] |
| LaBraM + REVE | 3/3 | 74.1 [69.5, 78.0] | 81.7 [78.0, 85.1] | 91.7 [88.6, 94.2] | 84.5 [81.2, 87.5] | 70.9 [65.7, 75.9] |
| **GeoFusion** | 3/3/3 | 77.3 [72.5, 81.5] | 86.3 [82.6, 89.4] | 90.1 [86.8, 92.8] | 85.1 [82.0, 87.8] | 70.1 [65.1, 75.1] |
| **GeoFusion-GAT** | 3/3/3 | **78.8 [74.2, 82.7]** | **86.6 [83.0, 89.7]** | 90.5 [87.1, 93.2] | **87.1 [84.4, 89.5]** | 69.6 [65.2, 74.0] |
| GeoFusion − (LaBraM + DAMFNet) |  | +2.3 (0.014) | +5.3 (< 0.001) | −2.1 (0.002) | −1.0 (0.333) | −3.8 (0.040) |
| GeoFusion-GAT − (LaBraM + DAMFNet) |  | +3.8 (< 0.001) | +5.6 (< 0.001) | −1.7 (< 0.001) | +1.0 (0.241) | −4.4 (0.008) |

**Table 5.**
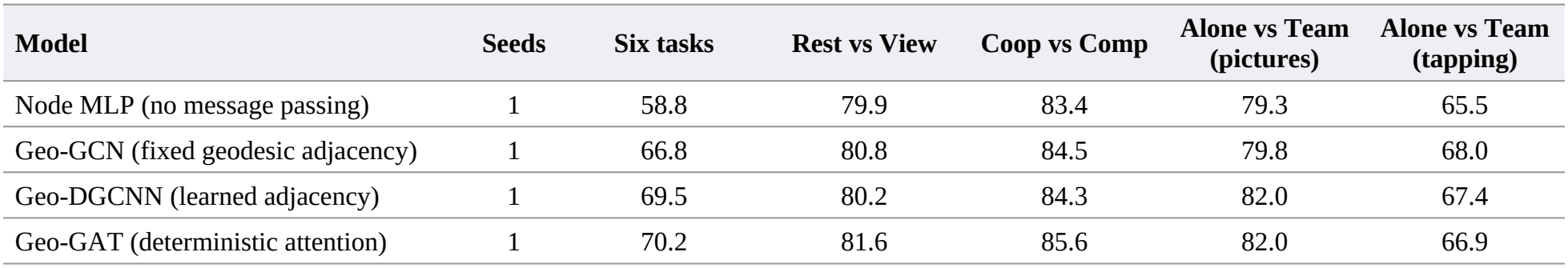
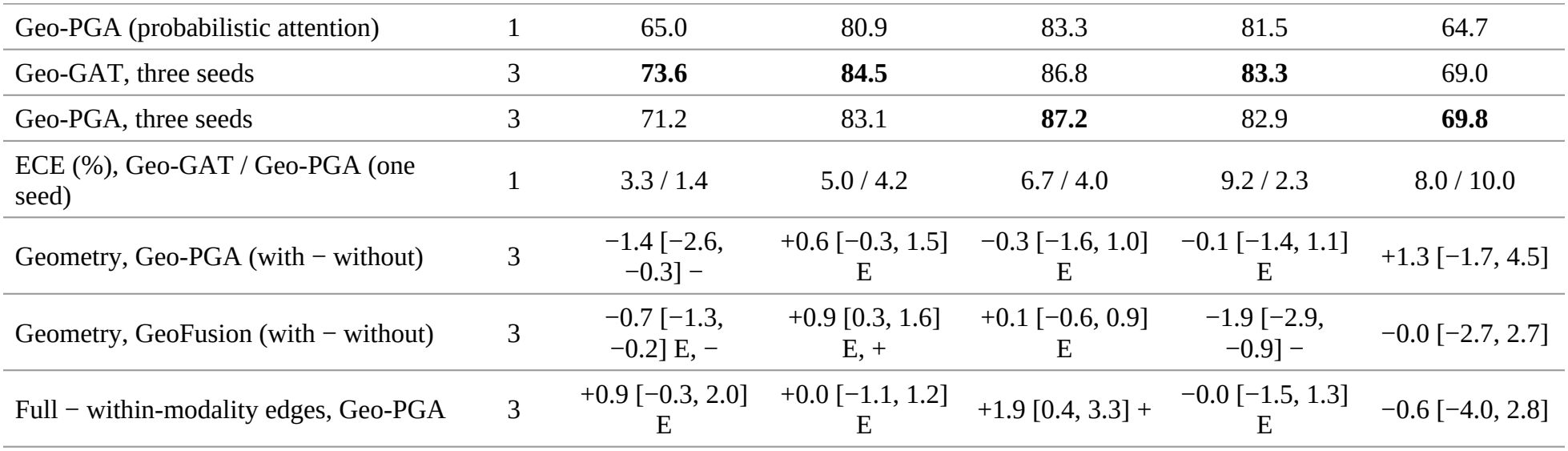
Graph operators and ablations. Upper rows: balanced accuracy (%) with identical encoders and readout. Lower rows: differences in pp (90% team-bootstrap interval) for geometry (with minus without) and full minus within-modality edges; E: equivalent within ±2 pp; +: interval above zero; −: interval below zero; no tag: not conclusive.

| **Model** | **Seeds** | **Six tasks** | **Rest vs View** | **Coop vs Comp** | **Alone vs Team (pictures)** | **Alone vs Team (tapping)** |
|---|---|---|---|---|---|---|
| Node MLP (no message passing) | 1 | 58.8 | 79.9 | 83.4 | 79.3 | 65.5 |
| Geo-GCN (fixed geodesic adjacency) | 1 | 66.8 | 80.8 | 84.5 | 79.8 | 68.0 |
| Geo-DGCNN (learned adjacency) | 1 | 69.5 | 80.2 | 84.3 | 82.0 | 67.4 |
| Geo-GAT (deterministic attention) | 1 | 70.2 | 81.6 | 85.6 | 82.0 | 66.9 |
| Geo-PGA (probabilistic attention) | 1 | 65.0 | 80.9 | 83.3 | 81.5 | 64.7 |
| Geo-GAT, three seeds | 3 | **73.6** | **84.5** | 86.8 | **83.3** | 69.0 |
| Geo-PGA, three seeds | 3 | 71.2 | 83.1 | **87.2** | 82.9 | **69.8** |
| ECE (%), Geo-GAT / Geo-PGA (one seed) | 1 | 3.3 / 1.4 | 5.0 / 4.2 | 6.7 / 4.0 | 9.2 / 2.3 | 8.0 / 10.0 |
| Geometry, Geo-PGA (with − without) | 3 | −1.4 [−2.6, −0.3] − | +0.6 [−0.3, 1.5] E | −0.3 [−1.6, 1.0] E | −0.1 [−1.4, 1.1] E | +1.3 [−1.7, 4.5] |
| Geometry, GeoFusion (with − without) | 3 | −0.7 [−1.3, −0.2] E, − | +0.9 [0.3, 1.6] E, + | +0.1 [−0.6, 0.9] E | −1.9 [−2.9, −0.9] − | −0.0 [−2.7, 2.7] |
| Full − within-modality edges, Geo-PGA | 3 | +0.9 [−0.3, 2.0] E | +0.0 [−1.1, 1.2] E | +1.9 [0.4, 3.3] + | −0.0 [−1.5, 1.3] E | −0.6 [−4.0, 2.8] |

### 3.11. Evaluation protocol and statistics

#### Cross-validation

We used repeated five-fold cross-validation grouped by team. Within each problem and repeat, we assigned eligible teams to five folds (eight teams per fold, except one fold of seven for tapping). For neural models, we reserved approximately 15% of the remaining teams for inner validation and used the branch-specific checkpoint-selection procedures described in Table A1. Models in matched comparisons shared the same outer partitions within a repeat. The repeat seed determined both the team partition and model initialization. For models evaluated across multiple repeats, we averaged each window’s out-of-fold class probabilities as described in Equation 8. The per-subject normalization (Section 3.3) is an offline calibration from each held-out subject’s own unlabeled windows of all six tasks. In deployment it corresponds to a short unlabeled calibration recording of a new user, which the other-task normalization (Section 3.12, Table B3) approximates more closely because it excludes the conditions being classified. Hardware and computing times are given in Appendix A.

#### Metrics

The primary metric is balanced accuracy pooled over all held-out windows,

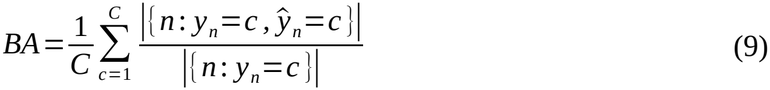

which weights every class equally regardless of its number of windows. We also report the area under the ROC curve, the expected calibration error (ECE: windows were grouped into 15 equal-width bins of the top-class probability on (0, 1], and the absolute difference between the mean top-class probability and the accuracy in each bin was weighted by the share of windows in that bin), the mean of per-team balanced accuracies, and a recording-level balanced accuracy for which the window probabilities of one subject in one task and condition are averaged into a single prediction.

#### Inference

Confidence intervals and paired differences come from a team bootstrap [75]: whole teams are resampled with replacement *n*_*boot*_ =10,000 times, and for each resample *T* ^(*b*)^ the difference between models A and B is recomputed; the two-sided *p* value is twice the smaller fraction of resamples on either side of zero:

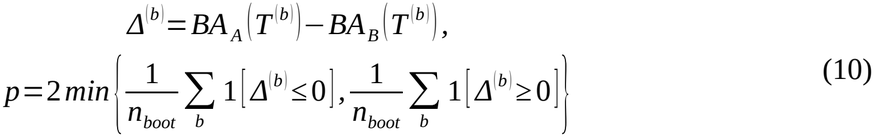

Differences are given in percentage points (pp), computed from unrounded values. The primary comparison, GeoFusion against LaBraM on five problems, is also reported with Holm correction. Two models were called equivalent when the 90% bootstrap interval of their difference lay inside (−*ε, ε*) with *ε*=2 pp, about one seed standard deviation on the binary problems, which corresponds to two one-sided tests at *α* =0.05 [76]. The intervals are conditional on the trained models and do not include seed variance [77].

#### Error diversity and calibration

To describe whether two models err on the same windows, we report their disagreement rate, their double-fault rate (both wrong), and Yule’s *Q* of their correctness (values near 1 indicate errors on the same windows, near 0 independent errors). Furthermore, because averaging can make probabilities underconfident [78], we also evaluated temperature scaling [79] retrospectively on pooled out-of-fold predictions: for each test fold, one temperature was fitted by maximum likelihood to the held-out predictions of the other four folds, which come from different teams, and applied to the test fold. We also calculated ECE before and after scaling on the same windows using 15 bins.

### 3.12. Controls and interpretability analyses

#### Ablations

Geo-PGA was retrained on identical windows with subsets of the signals, with message passing restricted to edges within a modality, and without geometry, which removes the distance term, makes the prior uniform and sets the positional encodings to zero.

#### Confound controls

Because ToMCAT has no short-separation fNIRS channels, we approximated a systemic correction by regressing, for each participant and chromophore, every fNIRS channel *c* on the mean signal of all channels *g* ( *t*), heart rate and skin conductance, and retraining on the residual *x̃*_*c*_ [56]:

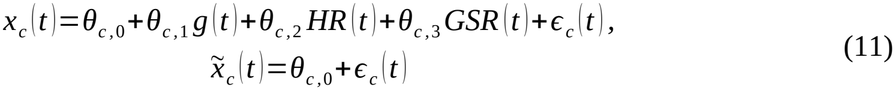

For *alone* versus *team* viewing we set all signals after the first 6 s of the window (5 s after picture onset) to zero, to exclude activity close to the discussion. In a separate sensitivity analysis, we retrained Geo-PGA and LaBraM without channels F7, F8, T7, T8, TP9 and TP10, the electrodes most exposed to eye and muscle activity. We also used independent component analysis (ICA) to assess sensitivity to these signals. We fitted extended Infomax ICA separately for each eligible subject [80] and used ICLabel [81] to identify components assigned to the eye or muscle class with probability ≥0.8. We removed the selected components where possible (Appendix A), recomputed the signal statistics and retrained LaBraM, Geo-PGA, and ST-PGA with the same windows, outer folds, inner validation teams, seeds and settings, using three repeats per branch. The normalization variants of Section 3.3 complete these controls. Table B3 reports the corresponding full-window and all-electrode reference results, and Table B11 the paired changes after ICA.

#### Model-free statistics

Using the available windows for each signal, we averaged standardized log band power, HbO, HbR, GSR, and HR per subject and task and computed paired contrasts, reported as *d_z_* (the mean within-person difference divided by its standard deviation) with Benjamini-Hochberg control of the false discovery rate [82]. These statistics describe the signals independently of any model and are the reference against which the attention is read.

#### Attention analysis

Geo-PGA was retrained once (seed 0) in each fold, and its attention, edge uncertainty and readout weights were collected only on the held-out windows and averaged per class. We report the share of attention that each receiver type takes from each sender type, the edges and readout weights that are higher in one class than in the others, and the correlation of the learned attention with the prior. The readout weight (node pooling weight) *β_i_* measures how much the final state of node *i* contributes to the pooled representation; because that state already mixes information from all nodes, *β_i_* shows where information is collected, not which sensor’s signal drives the decision. For display only, readout weights were summed over six sensor groups (frontal, central, temporal and parieto-occipital EEG, prefrontal fNIRS, and peripheral). To test whether the readout follows the model-free statistics, we correlated, across the 21 electrodes, each task’s readout deviation from the other tasks with the largest absolute *d_z_* of that electrode against rest, with a permutation test (10,000 permutations).

## 4. Results

### 4.1. GeoFusion, GeoFusion-GAT, and LaBraM

On the six-task classification problem, fine-tuned LaBraM reached 71.3% (95% CI, 66.6 to 75.4) balanced accuracy, the GNN part 74.2% (95% CI, 69.3 to 78.4) and GeoFusion 77.3% (95% CI, 72.5 to 81.5), a difference of +6.0 pp (95% CI, 4.5 to 7.5; *p* < 0.001) (Table 3, Figure 2). On the four contrasts GeoFusion differed from LaBraM by +5.8 pp (95% CI, 3.1 to 8.5; *p* < 0.001) (*rest* versus *picture viewing*); +1.8 pp (95% CI, 0.7 to 2.9; *p* = 0.002) (*cooperative* versus *competitive* play); +5.2 pp (95% CI, 3.0 to 7.6; *p* < 0.001) (*alone* versus *team* picture viewing); −0.8 pp (95% CI, −4.5 to 2.8; *p* = 0.700) (*alone* versus *team* finger tapping); with Holm correction across the five problems the improvement remained significant for the six-task problem, *rest* versus *picture viewing*, *cooperative* versus *competitive* play, and *alone* versus *team* picture viewing. GeoFusion had the higher team-level balanced accuracy in 35 of 39, 28 of 40, 25 of 39, 25 of 40, 10 of 39 teams. The GNN part differed from LaBraM by +2.9, +3.9, 0.0, +3.4, 0.0 pp. GeoFusion-GAT reached 78.8, 86.6, 90.5, 87.1, 69.6%, a difference from LaBraM of +7.5, +6.1, +2.1, +7.2, −1.4 pp and from GeoFusion of +1.4 (< 0.001); +0.3 (0.375); +0.4 (0.325); +2.0 (< 0.001); −0.5 (0.761) pp ( *p* in parentheses). Replacing Geo-PGA by Geo-GAT in the fusion (LaBraM + Geo-GAT + ST-PGA) gave 77.9, 86.5, 90.0, 85.5, 69.6%, a difference from GeoFusion of +0.5, +0.3, −0.1, +0.4, −0.5 pp ( *p* < 0.05 on 1 of 5 problems). Fine-tuned REVE (three seeds) reached 71.4, 78.2, 90.9, 83.6, 73.1%, GeoFusion with REVE in place of LaBraM 78.1, 85.9, 91.8, 86.4, 72.3%, REVE with Geo-GAT and ST-GAT 79.1, 86.4, 92.4, 87.6, 73.4%, and the average of LaBraM and REVE 74.1, 81.7, 91.7, 84.5, 70.9%. GeoFusion differed from the average of LaBraM and the multimodal band-power regression by +3.9, +2.9, +3.4, −0.6, −11.5 pp. With one seed per branch (three members), GeoFusion differed from the three-seed LaBraM by +4.6, +4.3, +1.2, +3.3, −2.7 pp. With the same two-branch structure and three seeds per branch, LaBraM + Geo-PGA differed from LaBraM + DAMFNet by +2.1, +3.2, −1.9, −1.3, −2.7 pp (*p* < 0.05 in favor of Geo-PGA on 2 and of DAMFNet on 1). Adding Geo-GAT to LaBraM + DAMFNet changed it by +3.8, +4.0, +0.4, +1.9, −0.3 pp ( *p* < 0.05 in favor of adding it on 3, against on 0). Secondary problems (four states, *valence* and *arousal*) are reported in Table B4 and the six-task confusion matrices in Figure B1.

**Figure 2.**
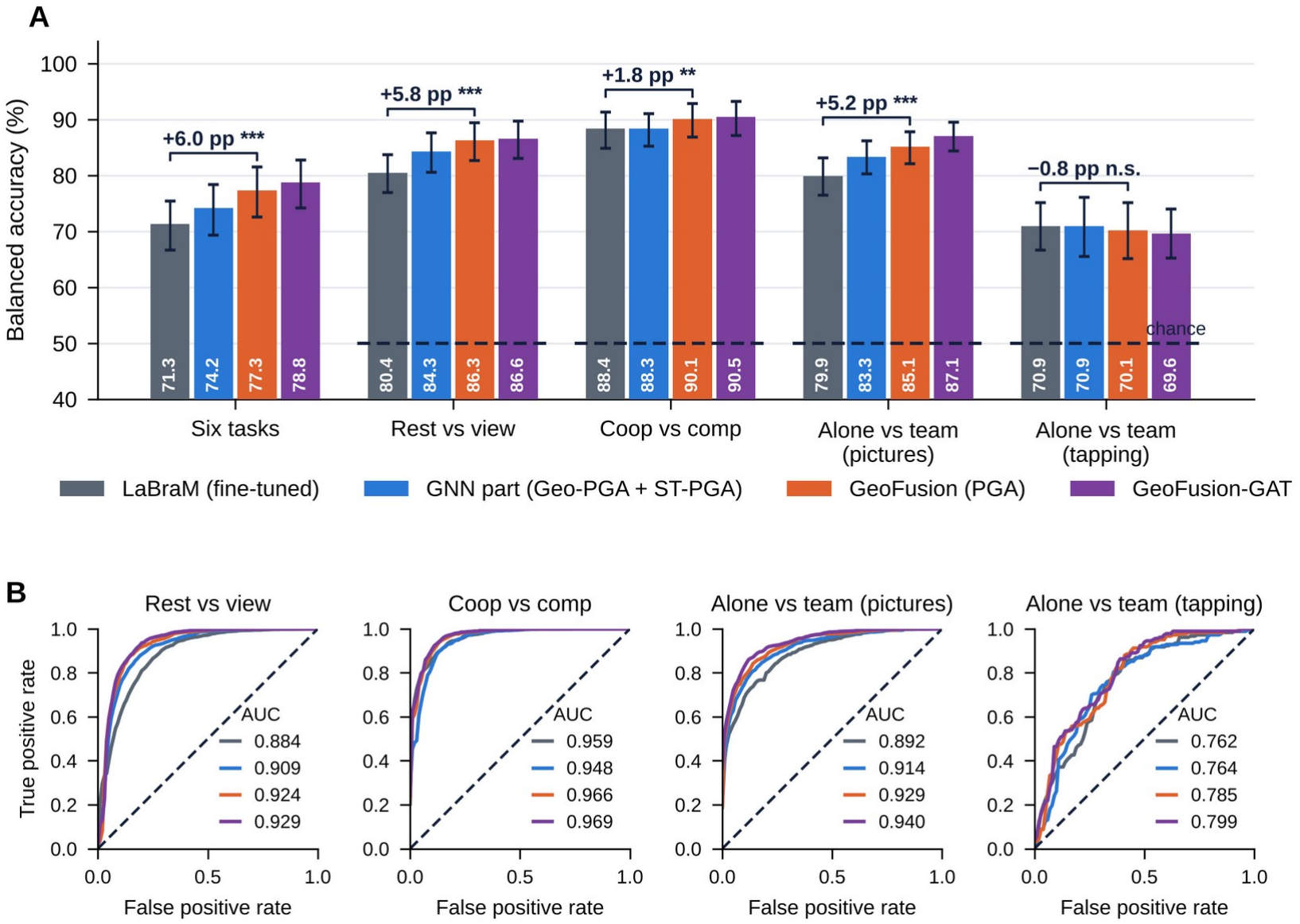
Main results. (A) Balanced accuracy of fine-tuned LaBraM, the GNN part, GeoFusion, and GeoFusion-GAT with 95% team-bootstrap intervals; brackets mark the tested comparison, GeoFusion minus LaBraM, with its difference and significance (∗∗ *p* < 0.01, ∗∗∗ *p* < 0.001, n.s. not significant); values inside the bars are balanced accuracies. Dashed lines: chance level (50%) of the binary problems; chance on the six-task problem (16.7%) lies below the axis. (B) ROC curves of the binary problems.

### 4.2. Error diversity and calibration

LaBraM and the GNN part disagreed on 13 to 29% of windows, and Yule’s *Q* of their correctness was 0.67 to 0.82, against 0.75 to 0.86 for LaBraM and REVE, and 0.58 to 0.78 for LaBraM and DAMFNet. The graph-only ensemble and LaBraM shared fewer errors than REVE and LaBraM on four of five problems: GNN part 16.2, 7.7, 5.2, 8.4, 16.4%; REVE 19.7, 10.3, 3.8, 8.6, 18.1%; DAMFNet 19.2, 11.2, 3.5, 6.4, 16.2% with LaBraM; it was lowest for the GNN part on 2 of 5 problems. Expected calibration errors (%) before recalibration were: LaBraM 3.1, 7.0, 2.3, 5.3, 5.5; Geo-PGA 6.8, 2.6, 4.6, 1.7, 7.8; Geo-GAT 5.3, 2.0, 2.0, 3.5, 9.0; GeoFusion 12.1, 6.0, 5.9, 4.7, 9.2; GeoFusion-GAT 12.1, 5.9, 4.9, 5.4, 8.3. Cross-fitted temperature scaling changed the expected calibration error of LaBraM (from 2.3 to 7.0% before to 2.1 to 4.3% after; fitted temperatures 0.87 to 1.59); GeoFusion (from 4.7 to 12.1% before to 1.5 to 8.3% after; fitted temperatures 0.58 to 0.86); GeoFusion-GAT (from 4.9 to 12.1% before to 1.6 to 7.4% after; fitted temperatures 0.62 to 0.84); balanced accuracy is unchanged by a single temperature (Table B7).

### 4.3. Comparison with published EEG-fNIRS networks, RGNN, and REVE

With three-seed repeats, DAMFNet reached 69.2, 77.1, 91.9, 84.6, 70.7%, TSFNet 58.2, 73.6, 74.0, 77.6, 68.5%, and BiSTF-Net 59.0, 69.9, 70.2, 75.0, 63.8% (Table 4, with 95% team-bootstrap intervals; adaptation details in Table A2; paired differences from GeoFusion and GeoFusion-GAT for every comparator in Table B9). With one seed, Geo-PGA on the same two modalities reached 66.2, 78.8, 80.1, 80.2, 64.7%, RGNN on EEG band power 45.3, 77.8, 55.7, 76.6, 68.2%, and Geo-PGA on EEG alone 65.0, 76.8, 80.3, 75.5, 63.3%. Averaged with LaBraM, DAMFNet changed LaBraM by +3.7, +0.5, +3.8, +6.2, +3.0 pp, TSFNet by +0.7, −0.3, +0.1, +2.0, −0.8 pp, BiSTF-Net by +1.1, −0.6, −0.6, +2.2, −0.3 pp, and the two-modality Geo-PGA by +2.7, +1.9, −0.3, +2.7, +0.3 pp. GeoFusion differed from LaBraM + DAMFNet by +2.3 (0.014); +5.3 (< 0.001); −2.1 (0.002); −1.0 (0.333); −3.8 (0.040) pp and GeoFusion-GAT by +3.8 (< 0.001); +5.6 (< 0.001); −1.7 (< 0.001); +1.0 (0.241); −4.4 (0.008) pp ( *p* in parentheses).

### 4.4. Graph operators and ablations

With one seed each and identical encoders (Table 5), the node MLP reached 58.8, 79.9, 83.4, 79.3, 65.5%, Geo-GCN 66.8, 80.8, 84.5, 79.8, 68.0%, Geo-DGCNN 69.5, 80.2, 84.3, 82.0, 67.4%, Geo-GAT 70.2, 81.6, 85.6, 82.0, 66.9%, and Geo-PGA 65.0, 80.9, 83.3, 81.5, 64.7%. With three seeds each, Geo-GAT differed from Geo-PGA by −0.8 to +2.4 pp (higher on 3 of 5 problems; *p* < 0.05 in favor of Geo-GAT on 2 and of Geo-PGA on 0). The standard deviation of single-seed balanced accuracy was 0.4 to 2.9 pp for Geo-PGA and 0.3 to 2.9 pp for Geo-GAT, and 1.5 to 2.8 pp for ST-PGA and 0.4 to 3.3 pp for ST-GAT. With message passing restricted to edges within each modality, Geo-PGA (three seeds) differed from the full graph by −0.9, 0.0, −1.9, 0.0, +0.6 pp; the full graph was at least 0.5 pp higher on 2 of 5 problems ( *p* < 0.05 on 1). Removing the geometry (Table 5, Table B6; three seeds per model, equivalence margin ±2 pp) left the models Geo-PGA equivalent on 3, higher with geometry on 0 and lower on 1; ST-PGA equivalent on 1, higher with geometry on 1 and lower on 1; GeoFusion equivalent on 3, higher with geometry on 1 and lower on 2 of the five problems. GeoFusion without geometry reached 78.1, 85.3, 90.0, 87.0, 70.1%. Geo-PGA on all signals differed from Geo-PGA on EEG alone by 0.0, +4.0, +3.1, +6.0, +1.4 pp (one seed; Table B1). Over three seeds, the standard deviation of single-seed balanced accuracy of the signal subsets was 0.2 to 8.9 pp. Geo-PGA on GSR alone reached 35.4, 71.7, 64.4, 69.5, 58.0% and on HR alone 26.0, 50.1, 55.8, 64.1, 48.9% (seed 0).

Averaging the three-seed LaBraM with three-seed variants of Geo-PGA (Table B8) changed LaBraM by +5.8, +3.7, +1.9, +4.9, +0.3 pp with all signals, +3.0, +2.4, +0.5, +1.8, −0.3 pp with EEG alone, +4.0, +3.4, +0.6, +4.4, −0.3 pp with fNIRS, GSR and HR, +2.9, +3.1, +0.7, +3.8, +1.4 pp with GSR and HR, +2.4, +3.1, +0.8, +3.6, +3.0 pp with GSR and +0.4, −0.3, −0.3, +1.1, +0.3 pp with HR. The all-signal fusion exceeded the fusion without EEG by +1.8, +0.3, +1.3, +0.5, +0.5 pp (p < 0.05 on 2), the EEG-only fusion by +2.8, +1.3, +1.4, +3.1, +0.5 pp (p < 0.05 on 4), the fusion with the node MLP (no message passing) by +3.0, +1.0, +1.2, +1.6, +1.9 pp (p < 0.05 on 4), and the fusion with edges only within each modality by +1.5, +0.6, +1.5, +1.4, +1.4 pp (p < 0.05 on 3).

### 4.5. Controls

At the recording level (Table B2), GeoFusion differed from LaBraM by +8.5 pp (95% CI, 5.2 to 11.9; *p* < 0.001) (the six-task problem); +5.3 pp (95% CI, 0.5 to 10.6; *p* = 0.046) (*rest* versus *picture viewing*); +1.1 pp (95% CI, −1.1 to 3.3; p = 0.420) (*cooperative* versus *competitive* play); +8.5 pp (95% CI, 3.8 to 13.8; *p* < 0.001) (*alone* versus *team* picture viewing); −0.5 pp (95% CI, −5.3 to 4.3; *p* = 0.865) (*alone* versus *team* finger tapping). Team-averaged balanced accuracies of the two models were 0.9 to 2.3 pp lower than the pooled values, and the order of the two models was the same on every problem. With other-task normalization (one seed per branch), the differences were +3.8 pp (95% CI, 1.5 to 6.3; *p* = 0.001) (*rest* versus *picture viewing*); +2.0 pp (95% CI, 0.5 to 3.5; *p* = 0.009) (*cooperative* versus *competitive* play); +3.9 pp (95% CI, 1.4 to 6.5; *p* = 0.002) (*alone* versus *team* picture viewing); +4.1 pp (95% CI, 0.3 to 8.1; *p* = 0.036) (*alone* versus *team* finger tapping). Without per-person normalization, Geo-PGA changed by −6.0, −10.6, −25.6, −8.9, +1.6 pp relative to the same seed with normalization, LaBraM by −1.3, +0.2, +1.0, −3.8, +2.2 pp (two seeds), and the average of Geo-PGA and LaBraM without normalization differed from LaBraM without normalization by −0.8 to +1.8 pp. Zeroing the signals after 6 s of the alone versus team windows gave 82.5% for GeoFusion (one seed; 83.2% with the full window) and 72.8% for LaBraM (78.9%). Without channels F7, F8, T7, T8, TP9 and TP10 (one seed), the average of Geo-PGA and LaBraM differed from LaBraM by +5.0 pp (95% CI, 3.6 to 6.6; *p* < 0.001) (*rest* versus *picture viewing*); +0.7 pp (95% CI, −0.4 to 1.6; *p* = 0.206) (*cooperative* versus *competitive* play); +5.2 pp (95% CI, 3.9 to 6.5; *p* < 0.001) (*alone* versus *team* picture viewing), and Geo-PGA changed from 83.3% to 76.4% on *cooperative* versus *competitive* play (Table B3). The global fNIRS signal explained a median of 56% (interquartile range 35 to 71%) of the within-person variance of an HbO channel and 34% of an HbR channel; adding HR and GSR raised this to 57% and 36%. After the correction, fNIRS-only Geo-PGA reached 26.1, 49.9, 51.1, 68.9, 50.0% (uncorrected 28.3, 52.5, 51.7, 72.1, 53.2%; difference −2.2, −2.5, −0.6, −3.2, −3.2 pp, *p* < 0.05 on 3), and Geo-PGA with all signals and corrected fNIRS reached 70.3, 80.3, 82.7, 80.0, 65.5% (same seed uncorrected 65.0, 80.9, 83.3, 81.5, 64.7%; *p* < 0.05 on 1). Table B6 reports the geometry ablation for each branch. Excluding flat EEG windows (robust standard deviation <0.5 µV; 362 of 12,197 six-task windows from four subjects in three teams; two subjects had flat EEG in every window and two in part of their windows (67 of 134 and 23 of 113 six-task windows), and three subjects in two teams contributed flat windows to each contrast) left GeoFusion gains over LaBraM of +6.2, +6.5, +1.7, +5.4, and −0.8 pp (Table B3).

We removed a median of 3 components among the 81 subjects whose EEG was modified (Appendix A). After ICA, lateral delta and theta differences between cooperative and competitive play were attenuated (Figure B4; theta d_z_ at FC5, F8, FC6 and F7 ranged from +0.69 to +0.94 before ICA and from −0.09 to +0.13 after ICA). Theta remained lower during cooperation at Cz and FCz (−0.59 and −0.54 after ICA). The broadband increase for team versus individual picture viewing persisted (mean gamma d_z_ +0.90 before, +0.84 after), while the frontal delta difference for team versus individual tapping decreased in magnitude (AFF1h: −1.30 to −0.65). After retraining with ICA (three repeats; Table B3), balanced accuracy for the six tasks, rest versus viewing, the two games, picture viewing alone versus in teams and tapping alone versus in teams was 48.2%, 73.3%, 56.8%, 78.3% and 60.3% for LaBraM and 60.5%, 82.7%, 68.0%, 83.8% and 61.9% for GeoFusion. Relative to the original analysis, LaBraM changed by −23.1 pp (95% CI, −25.6 to −20.6), −7.2 pp (−9.0 to −5.3), −31.5 pp (−34.9 to −28.1), −1.6 pp (−4.2 to 1.0) and −10.7 pp (−15.0 to −6.2), respectively (*p* < 0.05 on four problems, all except picture viewing alone versus in teams, *p* = 0.231), and GeoFusion by −16.8 pp (−18.9 to −14.6), −3.6 pp (−5.0 to −2.4), −22.1 pp (−26.4 to −17.9), −1.2 pp (−2.9 to 0.3) and −8.2 pp (−13.2 to −3.2) (*p* < 0.05 on the same four problems; *p* = 0.118 for picture viewing). After ICA, GeoFusion exceeded LaBraM by +12.3, +9.4, +11.2 and +5.5 pp (each *p* < 0.001) and +1.7 pp for tapping (*p* = 0.425). Relative to the original analysis, the GeoFusion minus LaBraM gap changed by +6.3 pp (95% CI, 4.9 to 7.6), +3.6 pp (1.9 to 5.2), +9.4 pp (5.5 to 13.2), +0.3 pp (−1.8 to 2.4) and +2.5 pp (−3.0 to 7.9), respectively (paired team bootstrap with the same resampled teams for all four scores; *p* < 0.001 for the first three, *p* = 0.753 and 0.364 for the last two; Table B11). In the three repeats analyzed separately (one seed per branch), the gap after ICA was +12.7, +12.0 and +12.7 pp for the six tasks, +7.2, +9.1 and +9.0 pp for rest versus viewing, +9.6, +10.6 and +11.8 pp for the games, +6.6, +6.4 and +6.8 pp for picture viewing and +1.7, −1.4 and +0.6 pp for tapping (*p* < 0.001 in every repeat of the first four problems). Fusing the cleaned LaBraM with Geo-PGA without EEG (fNIRS, GSR and HR, whose inputs ICA does not change; same folds and repeats) gave 55.1%, 79.3%, 66.2%, 82.3% and 59.4%, a difference from the cleaned LaBraM of +6.9, +6.1, +9.4, +4.0 and −0.8 pp, compared with +4.0, +3.4, +0.6, +4.4 and −0.3 pp when the same graph was fused with the original LaBraM (change +2.9, +2.6 and +8.8 pp for the first three problems, each *p* < 0.001, and −0.4 and −0.5 pp for the last two). With the cleaned LaBraM, the ICA-cleaned multimodal Geo-PGA differed from Geo-PGA without EEG by +1.9, +0.5, −2.5, +1.1 and +3.0 pp (*p* = 0.010, 0.616, 0.017, 0.098 and 0.022).

### 4.6. Signal statistics per task

Compared with rest (Figure 3; all tasks followed rest in a fixed order), every task showed lower alpha power, with mean *d*_z_ over electrodes of −0.72 for viewing alone, −0.22 for the team task, −0.68 and −0.63 for competitive and cooperative ping-pong and −0.60 for finger tapping. During finger tapping the alpha decrease was spread over the scalp (−0.78 to −0.42; −0.42 at Cz and −0.45 at C4), beta did not change (mean −0.02) and delta decreased (mean −0.40). Viewing alone showed the largest alpha decreases at P3, P7, FCz and C3 (−1.24, −1.11, −1.00, −0.98) and theta increases at O1 and O2 (+0.78, +0.81), and competitive and cooperative play parietal and central alpha decreases. The team-task state windows, which include discussion, showed increases at every electrode in delta (mean +1.06), theta (+0.86) and gamma (+0.97). GSR was higher than at rest in every task (*d*_z_ +0.77, +1.15, +1.03, +0.48, +0.84), whereas HR was lower during finger tapping (−0.35), did not change significantly during viewing alone (−0.15) and was higher in the team task (+0.30). HbO increased in 10 of 20 channels during finger tapping and HbR decreased in 6 during cooperative ping-pong.

**Figure 3.**
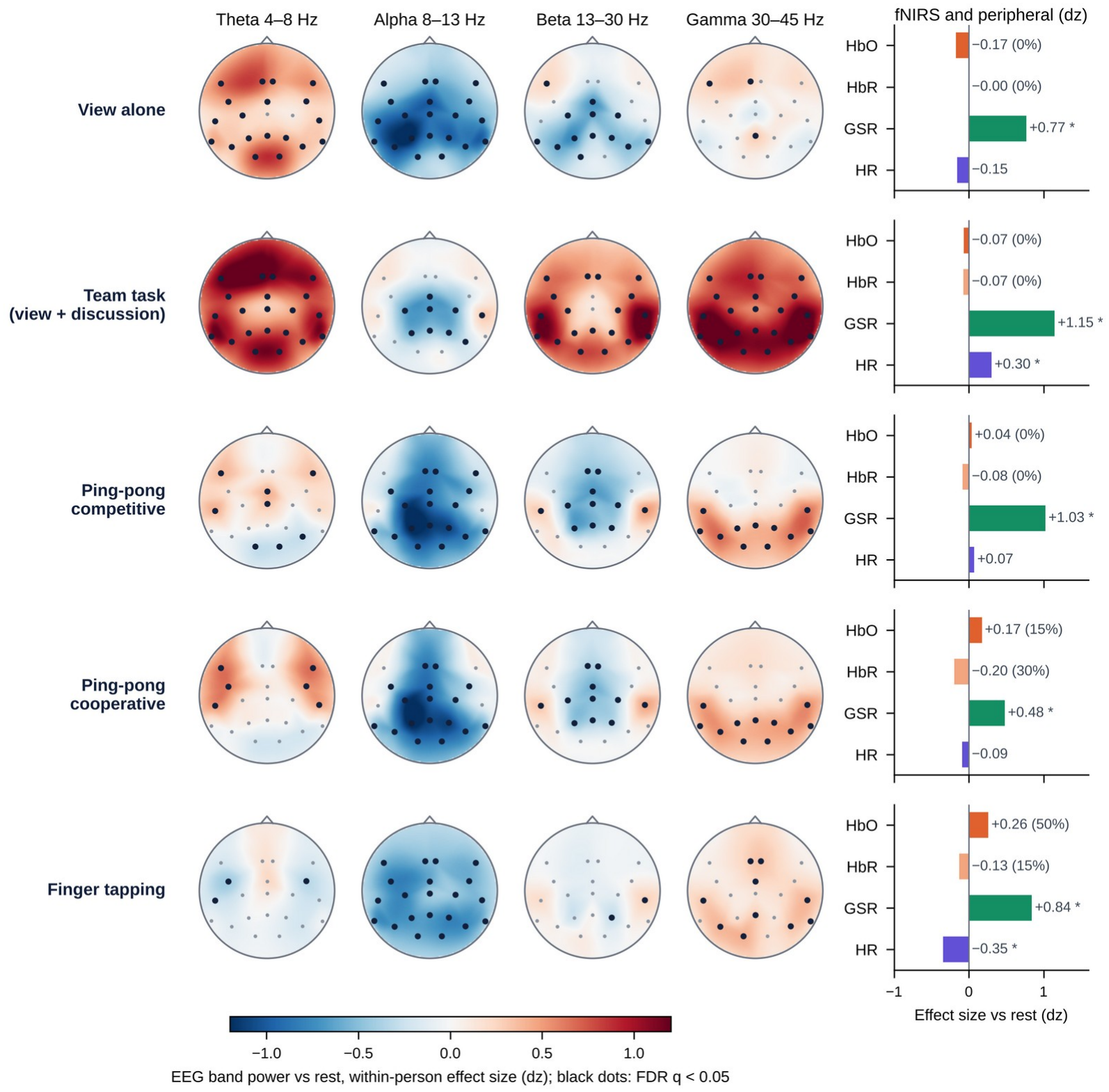
Model-free statistics of each task compared with rest within subjects. Topographies: paired effect size *d_z_* of per-subject standardized log band power (black dots: FDR *q* < 0.05). Bars: mean *d_z_* over fNIRS channels for HbO and HbR (in parentheses, percentage of channels with *q* < 0.05) and *d_z_* of GSR and HR (∗ *q* < 0.05).

Within the binary contrasts (Figure B2), cooperative compared with competitive play showed more delta and theta at FC5, F8, FC6 and F7 (theta +0.94, +0.89, +0.83, +0.69) but less theta at Cz and FCz (−0.59 and −0.46, q < 0.001), with lower GSR (−0.32) and HR (−0.41). *Team* compared with *alone* picture windows showed higher power at all electrodes in delta (mean +0.85, largest at AFF1h +1.44), beta (+0.87) and gamma (+0.90), higher alpha at 18 electrodes, and higher GSR (+0.62). *Team* compared with *alone* finger tapping showed lower frontal delta and theta (AFF1h −1.30 and −1.06) and lower GSR (−0.37).

### 4.7. Held-out attention

In the six-task attention run (a separate retraining of Geo-PGA used only for this analysis, held-out balanced accuracy 70.4%), EEG nodes gave about 67% of their attention to other EEG nodes and 27% to the two peripheral nodes, and fNIRS nodes gave 45% to other fNIRS channels, 25% to EEG and 30% to the peripheral. In every task the strongest edges carried HR and GSR to Cz and FCz and F7 and F8 to the adjacent prefrontal channels, and the last-layer attention correlated with the prior at *r* = 0.50 to 0.62. Relative to the other tasks (Figure 4), the team task used +5.1 pp more attention among fNIRS channels; competitive ping-pong used +2.8 pp more EEG-to-fNIRS attention, mainly from F7; and finger tapping used +3.1 pp more EEG-to-fNIRS attention from right frontal sites. Readout weights were close to uniform (largest 0.033 against 0.023 for equal weights). AFF1h and AFF2h (the electrodes nearest the eyes): at least one of them ranked among the five highest readout weights in 6 of 6 tasks and both in 4. Across electrodes, the readout deviation of a task correlated with its largest effect size against rest at *r* = +0.43 (viewing alone, permutation *p* = 0.055); *r* = −0.45 (team task, permutation *p* = 0.043); *r* = −0.53 (competitive play, permutation *p* = 0.013); *r* = +0.06 (cooperative play, permutation *p* = 0.811); *r* = −0.06 (finger tapping, permutation *p* = 0.791). The edge uncertainty *s*_*ij*_ had a median of 0.85 (interquartile range 0.77 to 0.92, range 0.16 to 1.50). Held-out attention for the binary contrasts is shown in Figure B3.

**Figure 4.**
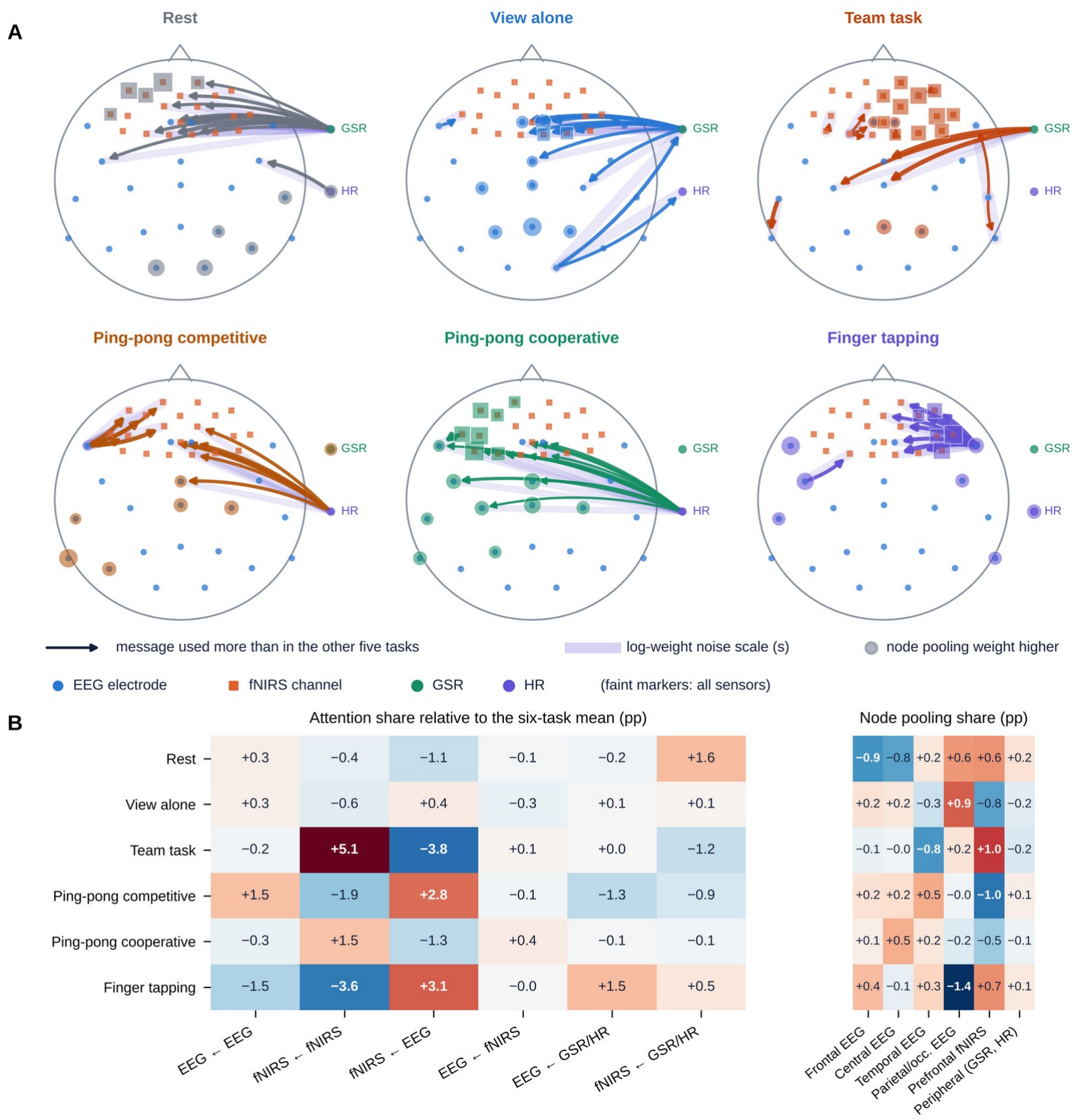
Held-out attention of Geo-PGA for the six tasks. (A) Edges with higher last-layer attention in a task than the mean of the other five (arrows from sender to receiver; width proportional to the increase), their log-weight noise scale s (violet bands) and sensors with a higher node pooling weight (colored markers); circles mark EEG electrodes and squares fNIRS channels, with GSR and HR to the right of each head. (B) Attention share by sender and receiver type and node pooling share by sensor group, relative to the six-task mean (pp).

## 5. Discussion

We asked whether a small graph model of one subject’s EEG, fNIRS, and peripheral sensors adds information to an EEG foundation model when task conditions are classified in teams that were never seen in training. It does on most problems with a 6.0 percentage-point gain on ToMCAT six-task classification (Table 3), and the way it does so is informative about both the models and the signals. Below we discuss why late fusion works here, what the comparison of graph operators teaches about graph design for multimodal physiology, how GeoFusion relates to feature-level EEG-fNIRS fusion, what the attention and uncertainty maps can and cannot explain, and what the signals tell us about the tasks and the social conditions.

### 5.1. Why a small multimodal graph complements EEG foundation models

LaBraM and REVE were pretrained on large EEG corpora and read raw EEG patches, which gives them strong representations of spectral and temporal EEG structure but no access to hemodynamic or peripheral information like skin conductance (GSR) and heart rate (HR). The graph branches see a different and partly orthogonal description of each window: per-subject standardized band power, the slow hemodynamic response, GSR and HR, and the relations among these sensors. Ensembles help when their members are accurate and fail on different examples [83, 84], and both conditions held. The GNN part was as accurate as LaBraM or more accurate on its own, and the windows that both LaBraM and the GNN part misclassified were fewer than those that both LaBraM and REVE misclassified on four of five problems, and about as many as for DAMFNet (Section 4.2). This is why a plain probability average, without any learned fusion weight, improved the six-task problem by several points and why the same branches also improved REVE: the benefit lies in what the graph reads, not in a particular partner. Table B8 shows that the graph adds both other signals and relations, the signals more. A graph without EEG gave most of the gain of the full graph on the six tasks, rest versus viewing and alone versus team viewing, and skin conductance alone gave most of it on the latter two, whereas heart rate alone added nothing significant. The relational structure added the rest: the full graph exceeded the same encoders without message passing on four problems and the graph with edges only within each modality on three, and a graph on EEG alone, which adds relations but no new signal, still improved LaBraM on three problems. With REVE as the foundation model, the deterministic graph branches gave the most accurate model overall on 3 of 5 problems, so the graph branches transfer across foundation models. Matched-member controls support this reading. GeoFusion with only one seed per branch, three members in total, still exceeded the three-seed LaBraM significantly on three problems: the six tasks, rest versus viewing and alone versus team viewing. So, the gain is not an artifact of averaging more models, although seed ensembling added accuracy to every branch and was needed for the smaller gain on *cooperative* versus *competitive* play.

The problems where the graph did not help are as instructive. For *alone* versus *team* finger tapping, a logistic regression on multimodal band power averaged with LaBraM was the best model (Table 3), which suggests that the information is carried by a few simple summaries, mainly widespread low-frequency power and GSR (Section 4.6), and that the learned models overfit the small set of tapping windows. Cooperative versus competitive play is the problem where the graph added least. On its own, the GNN part was no more accurate than LaBraM (88.3% versus 88.4%), whereas REVE (90.9%) and DAMFNet (91.9%) were more accurate than LaBraM, and averaged with LaBraM they reached 91.7% and 92.2%, against 90.1% for GeoFusion (Tables 3 and 4). One explanation is that this contrast is carried by fast lateral EEG transients, which models that read the raw EEG resolve in time, whereas the graph encoders summarize each sensor over the window (Geo-PGA) or per second (ST-PGA). In line with this, the graph’s advantage depended on the lateral frontal and temporal electrodes, as discussed in Section 5.6. The recording-level analysis points in the same direction: the gain was robust for the six tasks, *rest* versus *viewing* and *alone* versus *team* viewing, and not for the two contrasts in which the classes differ least in gross behavior.

### 5.2. From GeoFusion to GeoFusion-GAT: what the comparison of graph operators shows

GeoFusion was designed around probabilistic geometric attention because we expected anatomical priors and edge uncertainty to help with small, noisy multimodal data. Replacing only the graph operator by the main alternatives used in EEG graph models (graph convolution [34], a learned adjacency as in DGCNN [26] and deterministic graph attention [28, 29]), with encoders, readout and data fixed, tested this expectation directly (Table 5). Three conclusions follow. First, message passing matters mainly when many classes must be separated: on the six-task problem, every graph operator clearly exceeded the node MLP, whereas on the binary contrasts the per-node features already carried most of the information. Second, attention computed from the signals was the most accurate operator on most problems, which fits the fact that the relevant sensor relations change from window to window and from task to task, whereas a fixed or freely learned adjacency cannot follow them. Third, the deterministic form of attention was at least as accurate as the probabilistic form for single branches and gave the most accurate LaBraM-graph fusion on four of five problems; this is the finding that defines GeoFusion-GAT.

Then, why would deterministic attention win? The noise injected into the log weights and the geodesic prior both act as regularizers that push attention toward local, stable patterns. With 43 nodes, a complete graph and type embeddings that already separate the modalities, this regularization appears to remove useful long-range and cross-modal flexibility rather than prevent overfitting. On the six-task problem the stochastic branches were also more variable across seeds (Section 4.4), so they gained more from seed ensembling while remaining less accurate as single models, and averaging class probabilities over attention samples is not equivalent to using the expected attention. The comparison cannot separate the effect of the noise from that of the prior, because Geo-GAT removes both. The geometry ablation adds that the distance terms themselves are not a consistent source of accuracy: removing them helped on some problems and hurt on others by at most about two points. Scalp distance shapes the attention but is not needed for accuracy. What geometry provides is an anatomical reference frame for the attention, which matters for interpretation (Section 5.4).

GeoFusion and GeoFusion-GAT are therefore two points on a trade-off rather than competitors. GeoFusion keeps a per-edge uncertainty and an anatomically anchored attention, which is what we use to read the model; GeoFusion-GAT gives up the uncertainty for accuracy. Because its operator was chosen on the same held-out teams, the advantage of GeoFusion-GAT (−0.5 to +2.0 pp) is optimistic and needs confirmation on independent data. Probabilistic attention offers other properties instead: a distribution over each attention weight, whose spread can flag uncertain sensor relations, and a prior that anchors the attention to scalp geometry and keeps it comparable across folds and tasks; its lower single-branch calibration error with one seed (Table 5) did not hold with three seeds or after fusion (Section 4.2). The general lesson for multimodal graph design is that an operator comparison inside a fixed framework is cheap and revealing, and that multimodal inputs, content-based attention and late pairing with a foundation model contribute more than hand-specified geometric structure.

### 5.3. Late fusion and feature-level EEG-fNIRS fusion

The published EEG-fNIRS networks fuse the modalities inside one network, after mapping sensors onto images or channel strips, and are trained from scratch. On their own, TSFNet and BiSTF-Net were less accurate than our graph on four of five problems, whereas DAMFNet was more accurate than Geo-PGA on three and a strong partner for LaBraM and the better one for *cooperative* versus *competitive* play and finger tapping (Table 4). Two properties may explain this. DAMFNet’s strip convolutions preserve the time course of every channel, which suits contrasts driven by movement-related and ocular transients, and its errors overlapped little with LaBraM’s. TSFNet and BiSTF-Net, in contrast, depend on lagged fNIRS windows and on interpolated scalp images, and both assumptions fit ToMCAT’s 8-s windows and sparse prefrontal array poorly. Adding Geo-GAT to LaBraM + DAMFNet improved it significantly on three problems and harmed it on none (Section 4.1), so feature-level fusion and the sensor graph capture partly different information. The approaches are complementary: a sensor graph could replace the convolutional branches of these networks, and their cross-attention could replace our probability average, ideally with fusion weights and temperatures fitted by cross-fitting rather than fixed.

### 5.4. Uncertainty, calibration and what the attention maps can explain

Averaging branches of different confidence made the fused probabilities underconfident, a known effect of ensembling label-smoothed members [78]: the fitted temperatures were below one and cross-fitted temperature scaling reduced the calibration error of both fusions to the level of LaBraM on four of five problems, all but the small finger tapping set (Section 4.2; Table B7). Calibration of the fused output is therefore a property to be fitted, not one inherited from the branches, and the per-branch calibration advantage of probabilistic attention was not consistent. The per-edge uncertainty of PGA is the property that deterministic attention cannot provide. Its values lay mostly in a narrow band below the prior scale (median 0.85), with a few edges much more or much less certain, and we have not shown that high-uncertainty edges replicate less across folds or predict errors, so it remains a description of the model rather than a validated reliability measure.

The attention maps should be read with three constraints in mind. They are shaped by the prior, with which the learned attention correlated substantially, and by a structural advantage of the peripheral nodes, which have no explicit distance penalty and a prior mean equivalent to that of a 4-cm scalp edge; the strongest edges, from HR and GSR to Cz and FCz, were the same in every task and largely reflect this design. Attention weights also ignore the norm of the transformed values, which changes how much each message contributes [85], and attention is not explanation in the causal sense [32, 33]. Finally, the readout weights were close to uniform, and after two layers of a complete graph every node state mixes all sensors, so the readout shows where information is collected, not which sensor drives the decision. Within these limits, the maps are useful. The task-specific differences in attention between modality blocks, for example more exchange among fNIRS channels in the team task and more EEG-to-fNIRS messages from F7 in competition, point to signal relations that the model-free statistics can then examine, and the prominence of AFF1h and AFF2h in the readout flags reliance on electrodes exposed to ocular activity. The correspondence between readout and model-free effects across electrodes was significant only for the team task and competitive play, and there it was negative (Section 4.7), so the maps complement rather than replace the statistics of the signals.

### 5.5. What separates the tasks: engagement, visual and sensorimotor signatures

The six-task problem is dominated by a shared engagement axis. Every task suppressed alpha relative to rest, most strongly over parietal and central cortex, the classic signature of visual and attentional engagement [35, 36]. This axis, together with blink-related low-frequency power at the frontopolar electrodes, separates rest from all other tasks and, we suspect, accounts for much of the six-task accuracy; it is not social. On top of it the tasks have their own signatures. Viewing pictures alone produced parietal and central alpha desynchronization, as expected from visual processing of affective pictures [37], and occipital theta increases that fit picture-onset responses and saccade-related activity; frontopolar theta in this task is more likely ocular than frontal-midline. Ping-pong produced strong parietal and central alpha suppression, consistent with continuous visuomotor control, together with reduced frontopolar delta, consistent with blink suppression during tracking. Finger tapping did not show a focal sensorimotor desynchronization: alpha decreased diffusely and was least reduced at Cz and C4, and beta did not change, so the effect reflects general engagement rather than a mu or beta rhythm specific to the tapping hand, which in any case cannot be separated cleanly from posterior alpha with this montage [39]. The 8 to 13 Hz band also cannot resolve the phi complex [41]. Prefrontal HbO rose during tapping, but the motor cortex is not covered by the array and tapping had the largest share of variance explained by the global fNIRS signal, so this response is prefrontal or systemic rather than motor. Rest, finally, had the highest alpha, and its readout favored the frontopolar electrodes AFF1h and AFF2h, which suggests that blink-related activity helps the model recognize it.

### 5.6. What separates the social conditions, and what is not neural

The social contrasts are where the distinction between neural and non-neural signals matters most. *Cooperative* and *competitive* play differed in lateral delta and theta power, a pattern consistent with horizontal eye movements [7]. In the single-repeat control, masking six lateral electrodes reduced Geo-PGA accuracy from 83.3% to 76.4%, but LaBraM accuracy rose from 87.0% to 89.5% (Table B3; Section 4.5). After common average referencing, masking individual channels can leave shared signals on other electrodes. ICA instead removes components that can project to many electrodes. The lateral differences were smaller after ICA, while the midline theta difference persisted (Figure B4). Higher theta at Cz and FCz during competition is consistent with a role for performance monitoring [40]. HR and GSR were also higher during competition. The games differed in opponent, motor demands and order, so we cannot attribute these observations to competition alone.

*Team* compared with *alone* picture viewing increased delta, beta and gamma power at every electrode, and alpha and theta at most, with a frontopolar maximum in delta. This global, broadband lift is compatible with ocular, facial, and head movements and of muscle activity spread by the common average reference [8, 51, 52], not of a focal cortical process. It survived the removal of eye and muscle components by ICA (Figure B4), so head and facial movements, which ICA separates poorly, and cortical activity remain candidates. The windows end before the discussion, and removing their last two seconds changed GeoFusion little, so speech itself is unlikely, but viewing with teammates evokes facial expressions, glances and preparation to speak, and skin conductance in these windows may also carry over from the previous discussion. These events do not establish when speech began. Skin conductance may also reflect the preceding discussion. The two picture tasks also used disjoint sets of 15 IAPS pictures each [15]; because whole teams, not pictures, were held out, the contrast also separates two stimulus sets, and picture identity may contribute to its classification. In finger tapping, the team condition reduced low-frequency power at almost every electrode, most frontally, and skin conductance, consistent with fewer blinks and steadier visual monitoring of partners [43].

LaBraM was most sensitive to ICA for the games (−31.5 pp) and the six tasks (−23.1 pp), but changed little for picture viewing alone versus in teams (−1.6 pp). The attenuation of lateral differences between the games supports an ocular or muscular contribution. Retraining, however, measures how well a new model can classify the transformed recordings. It cannot quantify how much the original model relied on any one source. Components may contain both neural and non-neural signals, artifacts below the threshold can remain, and EEG was modified for only a subset of participants. GeoFusion also lost accuracy. Its advantage over LaBraM widened by 9.4 pp for the games (from 1.8 to 11.2 pp) and by 6.3 pp for the six tasks (from 6.0 to 12.3 pp), but changed little for picture viewing (+0.3 pp; Table B11). The smaller losses are consistent with complementary information from fNIRS, GSR and HR, although the graph branches also encode EEG differently from LaBraM. A graph without EEG, whose input ICA leaves unchanged, added 8.8 pp more to the cleaned LaBraM than to the original LaBraM on the games, and with the cleaned LaBraM it exceeded the ICA-cleaned multimodal graph on that problem (66.2% versus 63.7%). The wider gap for the games therefore came mainly from fNIRS, GSR and HR rather than from a different encoding of the cleaned EEG. For the six tasks and tapping, the cleaned multimodal graph added 1.9 and 3.0 pp beyond the graph without EEG, so its EEG input still contributed there. Table B8 decomposes the graph contribution on the original recordings only; an EEG-only graph retrained on the cleaned recordings would be needed to separate the contribution of the cleaned EEG from that of the other signals more completely.

Two further sources of non-neural variance affect all contrasts. The tasks ran in the same order in every session, so differences between tasks are confounded with time on task; tonic skin conductance rose relative to rest in every task while heart rate fell during tapping, a dissociation that argues against a single arousal account and is compatible with slow electrodermal drift [49]. For fNIRS, a component shared by the whole array explained about half of the variance of an HbO channel and correlated only weakly with HR and GSR, pointing to extracerebral or systemic sources such as blood pressure, respiration and end-tidal CO_2_ [11, 54, 55]. Because the array covers only a small prefrontal patch, removing this component also removes widespread cortical activation, so the drop in fNIRS-only accuracy after the correction is ambiguous; HbR, which is less affected by scalp flow [54], changed in fewer channels but more plausibly reflects cortex. Taken together, decodable social context in single-subject recordings is to a large extent behavior-linked physiology. This does not make the decoding less useful for applications, but it means that “decodable” should not be read as “neural”, and that multimodal decoders should report artifact controls of the kind used here. Linking the graphs of teammates would allow inter-brain measures [4, 5] that a single-subject model cannot provide.

### 5.7. Applications, translation and feasibility

The most direct clinical application of classifying task conditions may be neurological rehabilitation, where engagement and the social format of therapy affect participation and brain-computer interfaces already support training after stroke [86]; a system could, for example, track engagement during an exercise or adapt a group exercise. Our results do not show that this is possible. ToMCAT recorded young healthy adults (Table B10) in laboratory tasks, whereas patients have altered EEG, hemodynamic and autonomic signals, often take medication that affects them and perform different tasks, so recordings from patients during rehabilitation and validation on unseen patients are needed. Feasibility is a second obstacle: the full montage has 43 signals, which take time to place. Table B8 indicates where it could be reduced. Averaging predictions from 19-electrode LaBraM and a graph using only skin conductance retained much of the full graph’s gain on rest versus viewing and alone versus team viewing (+3.1 and +3.6 pp against +3.7 and +4.9 pp) and improved finger tapping (+3.0 pp), whereas the full graph gave higher point estimates for the six tasks and the games. With batched inference, GeoFusion averaged about 5 ms of GPU time or 36 ms of desktop CPU time per 8-s window (Appendix A). Whether a reduced montage keeps these gains outside the laboratory remains to be tested.

### 5.8. Limitations and outlook

The results come from one dataset of 40 teams with wide team-level intervals [87], and the finger tapping set is small. Several controls used one seed, and the intervals do not include seed variance [77]. Meanwhile, the comparisons involving GeoFusion-GAT were post hoc and should be confirmed on independent data. The fusion networks were adapted without lagged fNIRS. The cohort consisted of young adults, comorbidities and the names of medications were not recorded, and no clinical population was included (Table B10). The task conditions differ in more than the social setting (disjoint picture sets, game rules and opponents, and a fixed task order), so the contribution of the social setting itself cannot be isolated. Further, the graph models depended on per-subject normalization much more than LaBraM did; statistics from other tasks, closer to a separate calibration recording, preserved the advantage. Also, the 15 to 25 Hz notch is set per recording and may differ between tasks. The clustering of subjects with no flagged ocular component in later sessions (Appendix A) raises the possibility that cleaning varied across recording periods. Further work could distinguish phasic from tonic electrodermal responses, analyze heart-rate variability, separate periodic from aperiodic spectral power and assess drift over time.

## 6. Conclusion

In this work, we proposed GeoFusion, which combines a fine-tuned EEG foundation model with two sensor-level graph classifiers that use EEG, fNIRS, skin conductance and heart rate to classify task conditions across held-out teams. On held-out ToMCAT teams, the proposed model achieved 77.3% balanced accuracy on six-task classification, a gain of 6.0 percentage points over fine-tuned LaBraM (95% team-bootstrap CI, 4.5 to 7.5). Improvements remained statistically significant on four of five classification problems after Holm correction. Pairing the same graph branches with fine-tuned REVE also improved balanced accuracy on four of five problems relative to REVE alone, significantly on three. Furthermore, GeoFusion-GAT reached 78.8% balanced accuracy on six-task classification after its graph operators were selected post hoc using the same held-out results, a result that needs confirmation on independent data. Scalp geometry provided an anatomical reference for the attention maps, and its effect on accuracy varied by task. The signal summaries and attention maps characterized task-associated physiological differences and model behavior, respectively. The results therefore concern the classification of task conditions: because stimuli, gameplay and timing also varied across conditions, the contribution of the social setting itself cannot be separated. After ICA targeting eye and muscle activity, both models lost the most accuracy on the games and the six-task problem. GeoFusion lost less than LaBraM on both. This pattern is consistent with an ocular or muscular contribution to classification, but it does not isolate cortical activity.

## Data and code availability

The ToMCAT dataset is publicly available from its authors at https://tomcat.ivilab.org [15]. Code for preprocessing, models, re-implementations, and analyses is available at https://github.com/jouninLRMD/GeoFusion-ToMCAT.

## Ethics statement

This study is a secondary analysis of the de-identified, publicly released ToMCAT dataset [15]. The original data collection was approved by the Institutional Review Board of the University of Arizona (protocol 2001272896), and participants gave informed consent [15]. No new data were collected for this study.

## Author contributions

L.M.D.: conceptualization, methodology, software, analysis, writing. Z.L.: LaBraM adaptation to ToMCAT, methodology review, software review, writing (review and editing). S.M. and M.G.: methodology review, writing (review and editing). K.Y.: supervision, conceptualization, writing (review and editing), funding.

## Acknowledgements

We thank the creators of the ToMCAT dataset for making it publicly available.

## Appendices

### Appendix A. Implementation details

#### Periodic artifact near 20 Hz

Many recordings contained a narrow periodic artifact whose frequency drifted between 19.9 and 21.5 Hz and that the common average did not fully remove. For each recording (one subject and task), we located the largest peak between 15 and 25 Hz in the median spectrum of the first two minutes and, only when it exceeded five times the median power of the band, applied notch filters (quality factor 8, about 2.5 Hz wide) at the peak and its harmonics below 95 Hz. The filter is fixed within a recording, removes a small part of the beta band, and can differ between tasks.

#### Electrodes

The 21 EEG electrodes were AFF1h, F7, FC5, C3, T7, TP9, Pz, P3, P7, O1, O2, P8, P4, TP10, Cz, C4, T8, FC6, FCz, F8 and AFF2h; the 20 fNIRS channels are the source-detector pairs of the ToMCAT prefrontal array [15, Appendix H].

#### LaBraM adaptation to ToMCAT

We matched 19 of the 21 EEG electrodes to the pretrained channel embeddings by name, in the following input order: F7, FC5, C3, T7, TP9, Pz, P3, P7, O1, O2, P8, P4, TP10, Cz, C4, T8, FC6, FCz and F8. AFF1h and AFF2h had no matching embeddings. After the rescaling in Section 3.3, we divided amplitudes in µV by 100 and clipped the result to [−10, 10]. Each 8-s window at 200 Hz yielded eight nonoverlapping 200-sample patches per electrode (19 × 8 × 200). We initialized the encoder with the student weights of LaBraM-Base [18]. We averaged the 152 output patch tokens across electrodes and time, excluding the class token, and applied layer normalization to the resulting 200-dimensional vector before a linear classification head. For each problem and fold, we fine-tuned the encoder and head together and selected the checkpoint with the highest balanced accuracy on the inner validation teams (Table A1).

#### Encoders and training

EEG: the 1,600-sample signal passes three one-dimensional convolutions (16 filters, the first with stride 8) and is cut into eight patches; each patch is concatenated with its log power in delta (1 to 4 Hz), theta (4 to 8 Hz), alpha (8 to 13 Hz), beta (13 to 30 Hz) and gamma (30 to 45 Hz), projected to 64 dimensions, given a time embedding and mixed by a feed-forward layer; the mean and maximum over patches and the standardized band power of the window form the electrode vector. fNIRS: HbO and HbR (2 by 80 samples) pass two strided convolutions with adaptive pooling and are concatenated with the level, variability and slope of each trace; GSR and heart rate (HR) use the same encoder with one channel. Training used AdamW (learning rate 10^−3^, weight decay 0.01, batch 128), a one-cycle schedule, class-weighted cross-entropy with label smoothing 0.05, modality dropout 0.1 and early stopping on the inner validation balanced accuracy (patience 8 and at most 40 epochs for the node-level graphs; 12 and 60 for the spatio-temporal graphs and the comparison networks), on one NVIDIA RTX 4000 Ada GPU (Table A1). The comparison networks are described in Table A2. REVE: each window was scaled by its robust standard deviation and clipped at 15, cut into patches of 200 samples with an overlap of 20, and the tokens were pooled by attention with a learned query and classified by a linear head (AdamW, learning rate 2 *×* 10^−4^, layer-wise decay 0.8, 20 epochs).

#### Hardware and computing time

All models were trained on one NVIDIA RTX 4000 Ada Generation GPU (20 GB) with PyTorch 2.11 and CUDA 12.8 under Windows 11. Training one repeat of a branch on the six-task problem (five folds, including inner validation and early stopping) took a median of 28.8 min for LaBraM, 14.7 min for Geo-PGA and 28.5 min for ST-PGA over the three repeats, against 46.9 min for REVE and 30.0 min for DAMFNet; one repeat of GeoFusion therefore took about 72 min, and all experiments of this study together about 52 GPU hours. Inference with the stored models (batch of 256 windows on the GPU, 32 on a 24-thread Intel desktop CPU; PGA branches with their 10 attention samples) took 0.6, 0.7 and 3.8 ms per window on the GPU and 4.2, 5.7 and 26.6 ms on the CPU for LaBraM (5.8 million parameters), Geo-PGA (0.17 million) and ST-PGA (0.52 million), so about 5 and 36 ms for GeoFusion; Geo-GAT and ST-GAT took 0.2 and 0.3 ms on the GPU, and REVE (69 million parameters) took 1.3 ms on the GPU and 28 ms on the CPU. Each window covers 8 s.

#### ICA cleaning

The ICA was computed with MNE-Python (Picard, extended Infomax with ortho = False) and labelled with mne-icalabel. Each subject’s decomposition used up to 150 evenly spaced state windows from all six tasks with a robust standard deviation between 0.5 and 60 µV, high-passed at 1 Hz, and re-referenced to the common average; at least 30 such windows (4 min) were required. The selected components were removed from the stored 0.1–75 Hz windows. ICA was fitted for 91 of the 101 subjects (the others had less than 4 min of usable EEG, including the two subjects whose EEG was flat in every window). A decomposition whose removal increased the total EEG power was discarded (two subjects), and in eight subjects no component reached the threshold. In the remaining 81 subjects a median of 3 components (interquartile range 2–5; median 1 ocular and 2 muscle) was removed, which removed a median of 44% of the delta, 24% of the theta, 16% of the alpha, 19% of the beta and 22% of the gamma power. 14 of the 15 subjects in whom no ocular component reached the threshold were recorded in the last group of sessions (April and May 2023), in which ICLabel assigned most components to the "other" class. Windows, metadata, fNIRS, GSR and HR were copied unchanged, so models trained on the cleaned EEG are scored on the same windows as the original ones. The retrained models used the same code, settings and pretrained LaBraM checkpoint and adapter (LaBraM adaptation, this appendix), and the same outer folds, inner validation teams and seeds as the original analysis; only the EEG input differed. The per-subject EEG scales and their median over the cohort (Section 3.3) were recomputed from the cleaned EEG, whereas the fNIRS, GSR and HR inputs and their normalization were unchanged.

**Table A1.**
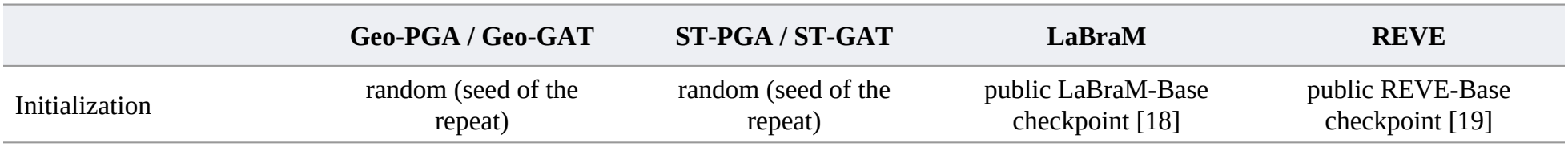
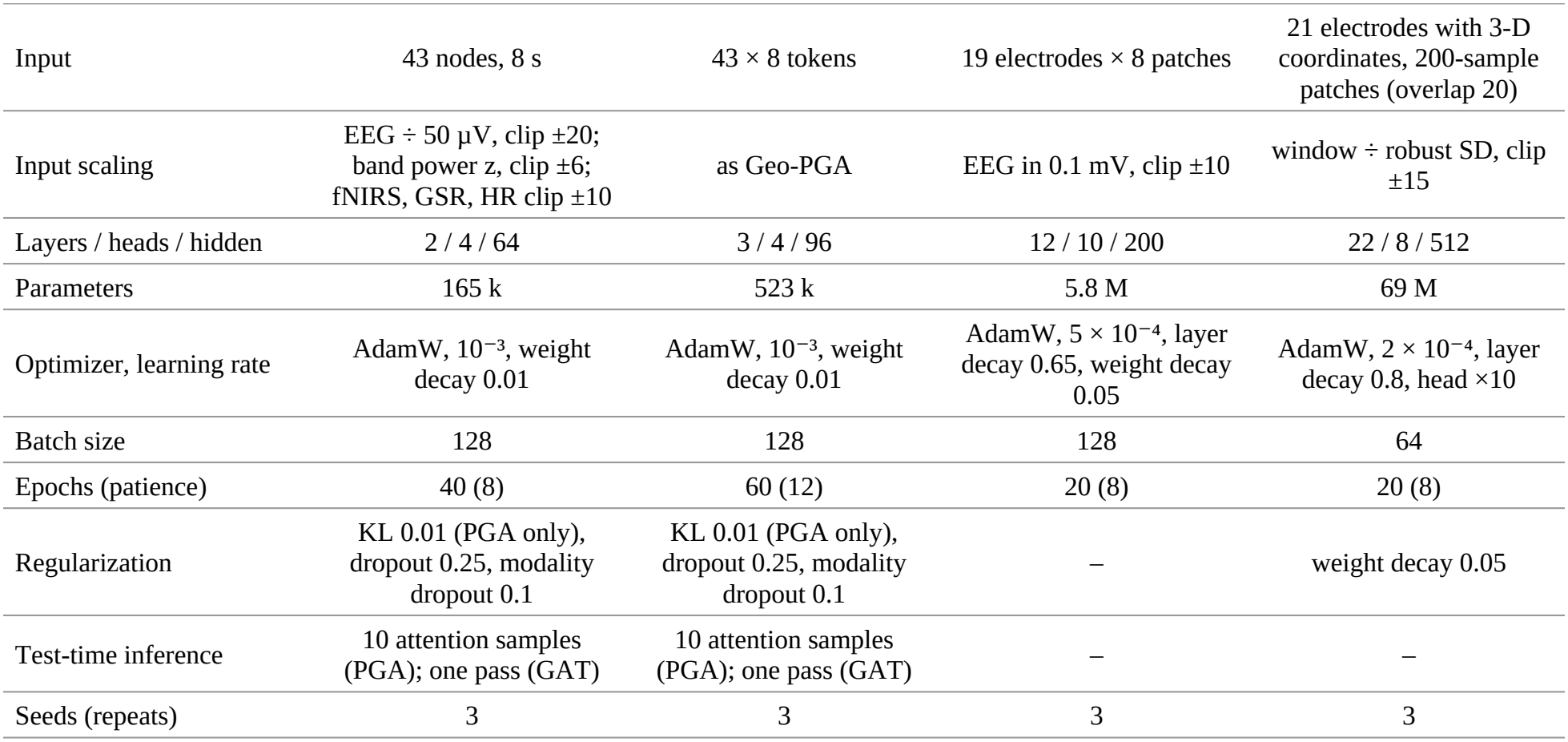
Initialization, input scaling and training settings of the four branches. Geo-GAT and ST-GAT use the same settings as Geo-PGA and ST-PGA without the KL term and attention sampling. All branches used class-weighted cross-entropy with label smoothing 0.05, a one-cycle learning-rate schedule, gradient clipping at 1.0 and checkpoint selection by inner-validation balanced accuracy (one deterministic pass, patience in parentheses); 15% of the training teams formed the inner validation set.

**Table A2.**
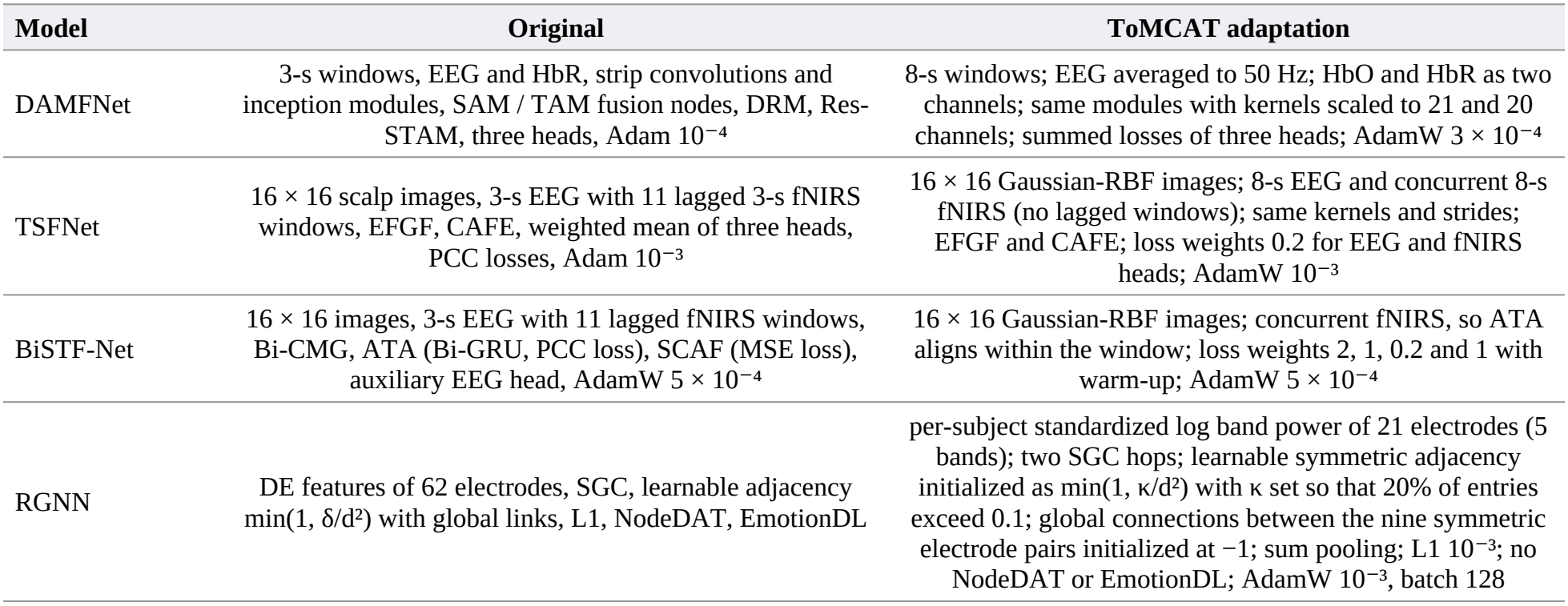
Re-implementation of the comparison networks and RGNN for ToMCAT. Original: setting in the source publication. ToMCAT: our adaptation. All models used the same folds, windows, per-person normalization, inner validation and early stopping.

**Table A3.**
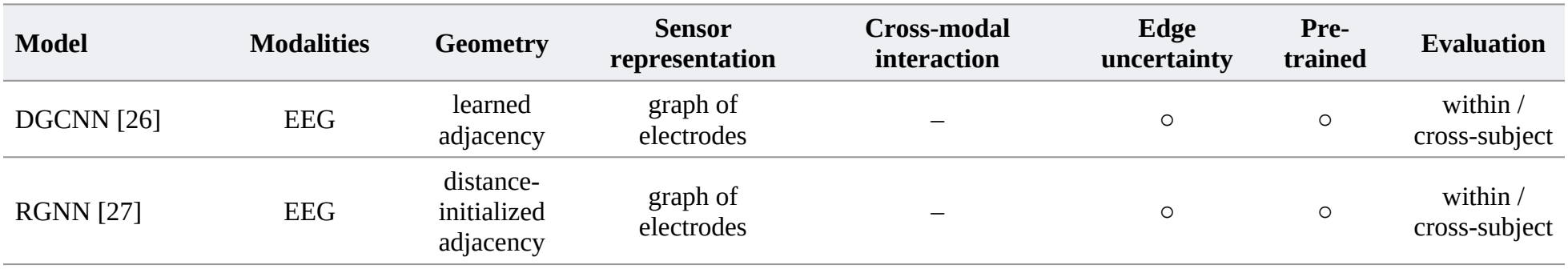
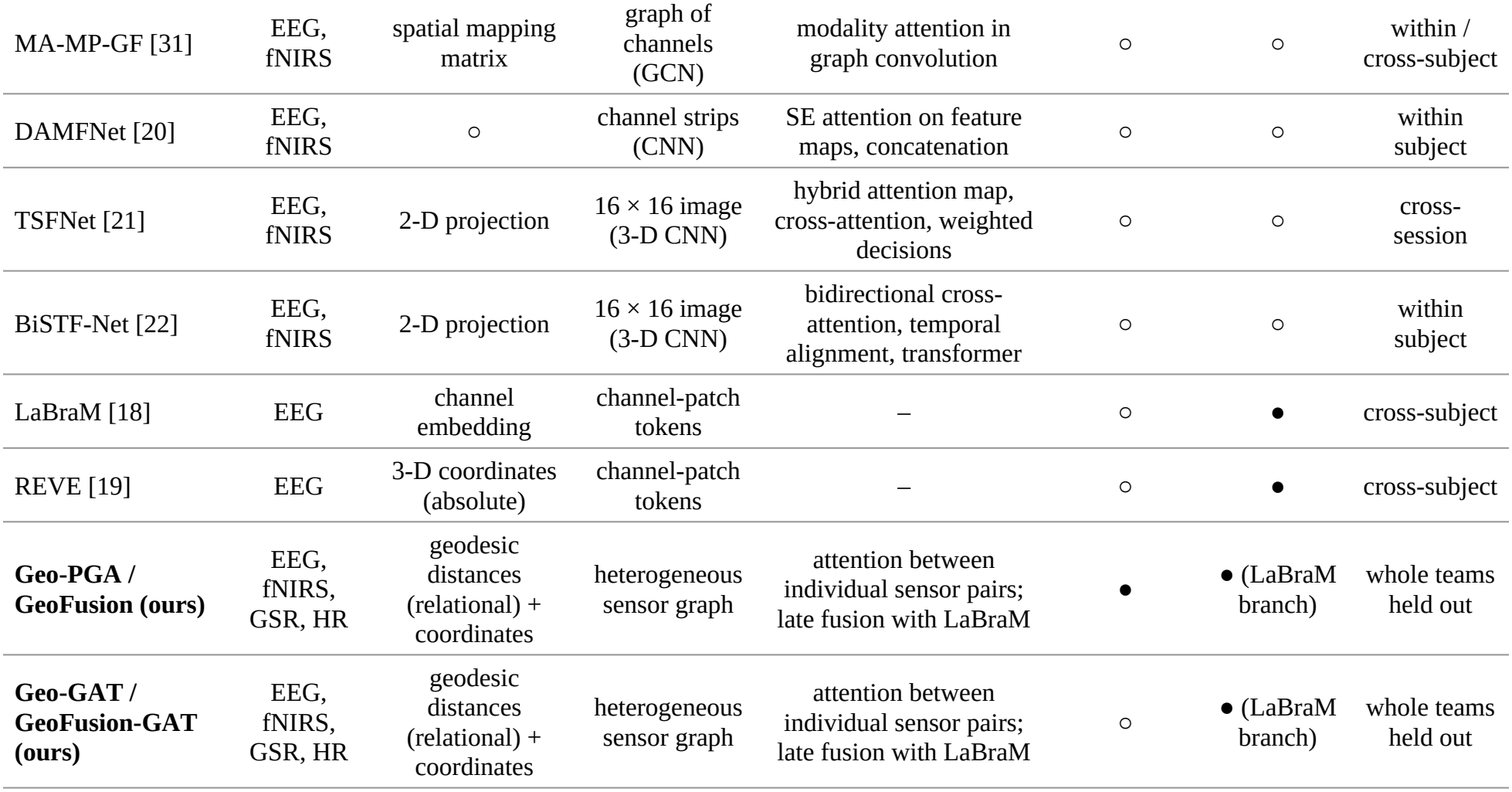
Properties of related models. Geometry: how sensor positions enter the model. Cross-modal interaction: where EEG and fNIRS (or peripheral) information is combined.

**Figure A1.**
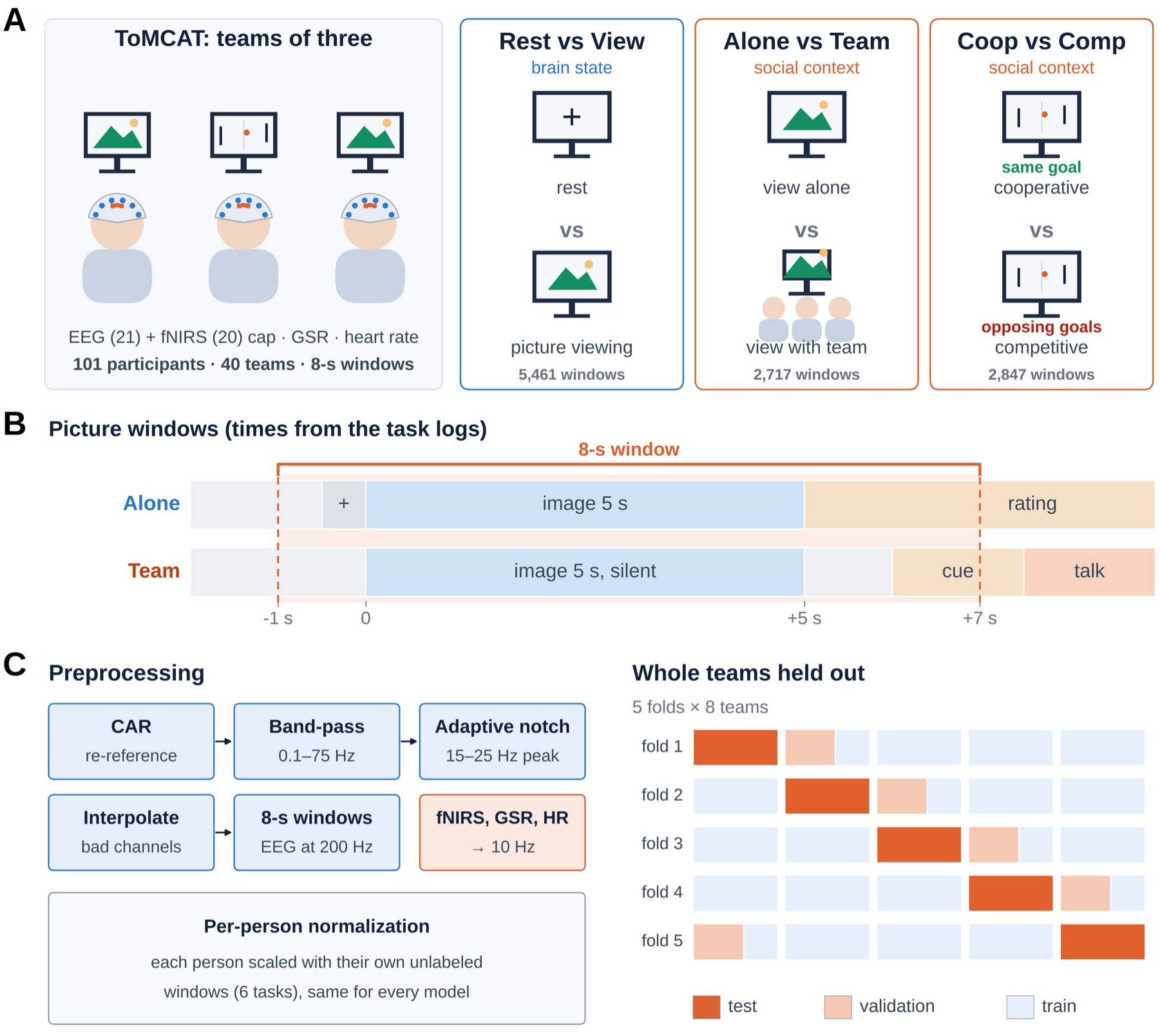
Overview of the data. (A) The ToMCAT tasks and the three binary contrasts designed to vary the social setting. (B) Alignment of the picture-locked windows with picture presentation; the team discussion starts after the window ends. (C) Preprocessing and the team-held-out cross-validation.

**Figure A2.**
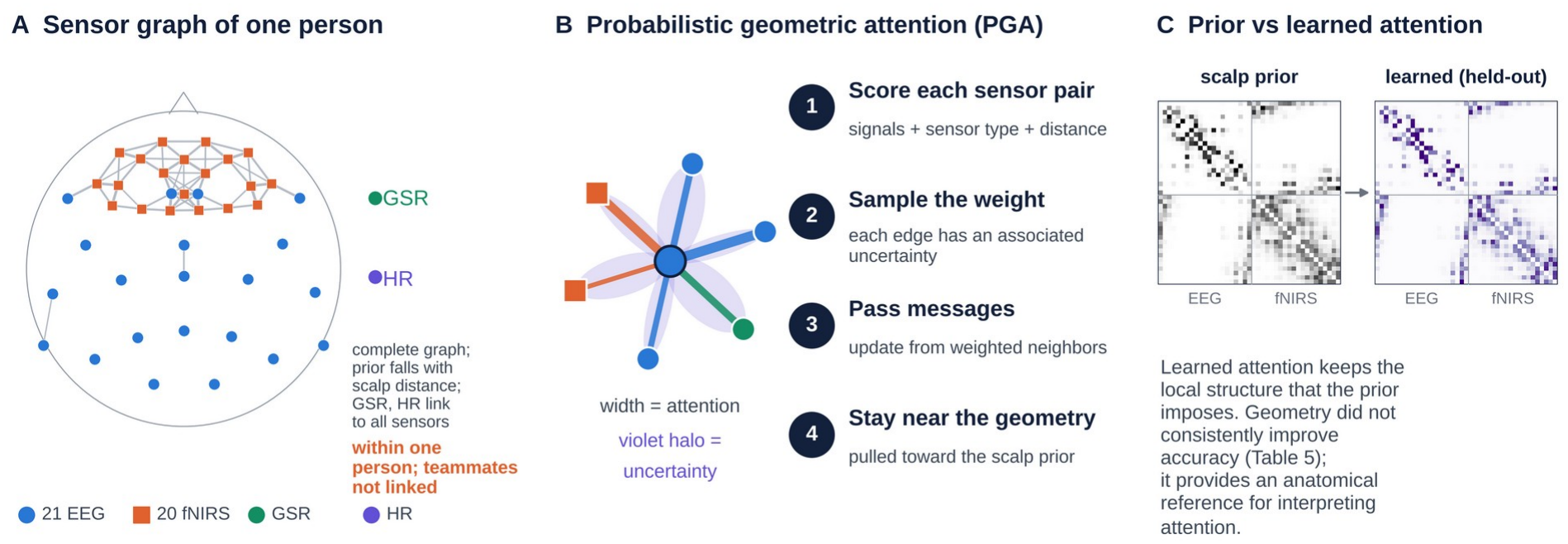
The sensor graph and probabilistic attention. (A) Graph of one person, drawn with the scalp prior; the graph is complete, GSR and heart rate are linked to all sensors, and teammates are not linked. (B) The steps of probabilistic geometric attention. (C) The scalp-distance prior and the attention learned on held-out teams for the 41 scalp sensors (last layer, mean over the binary contrasts).

#### Appendix B. Additional results

**Figure B1.**
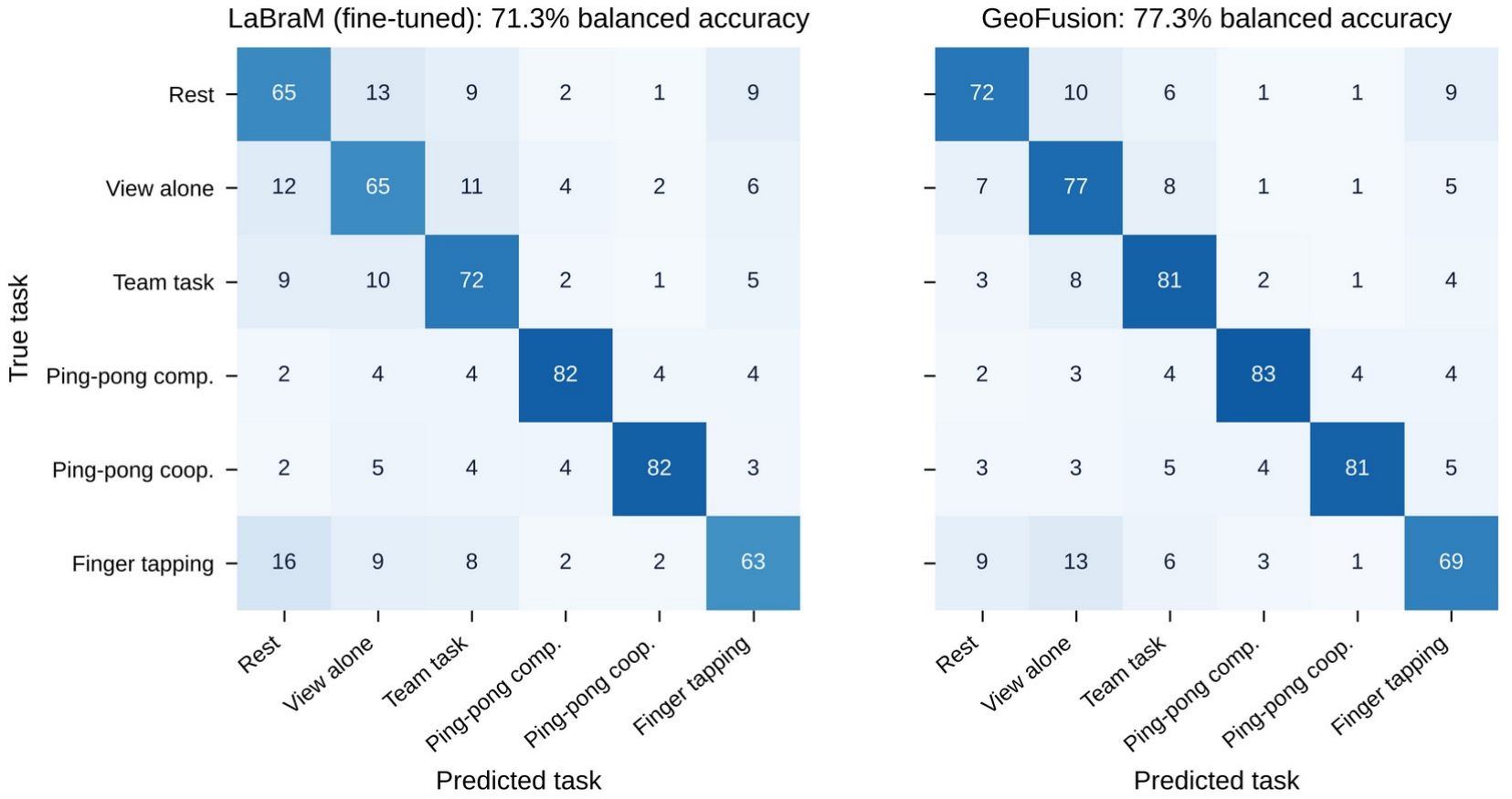
Confusion matrices of the six-task problem for LaBraM and GeoFusion (row-normalized, %).

**Figure B2.**
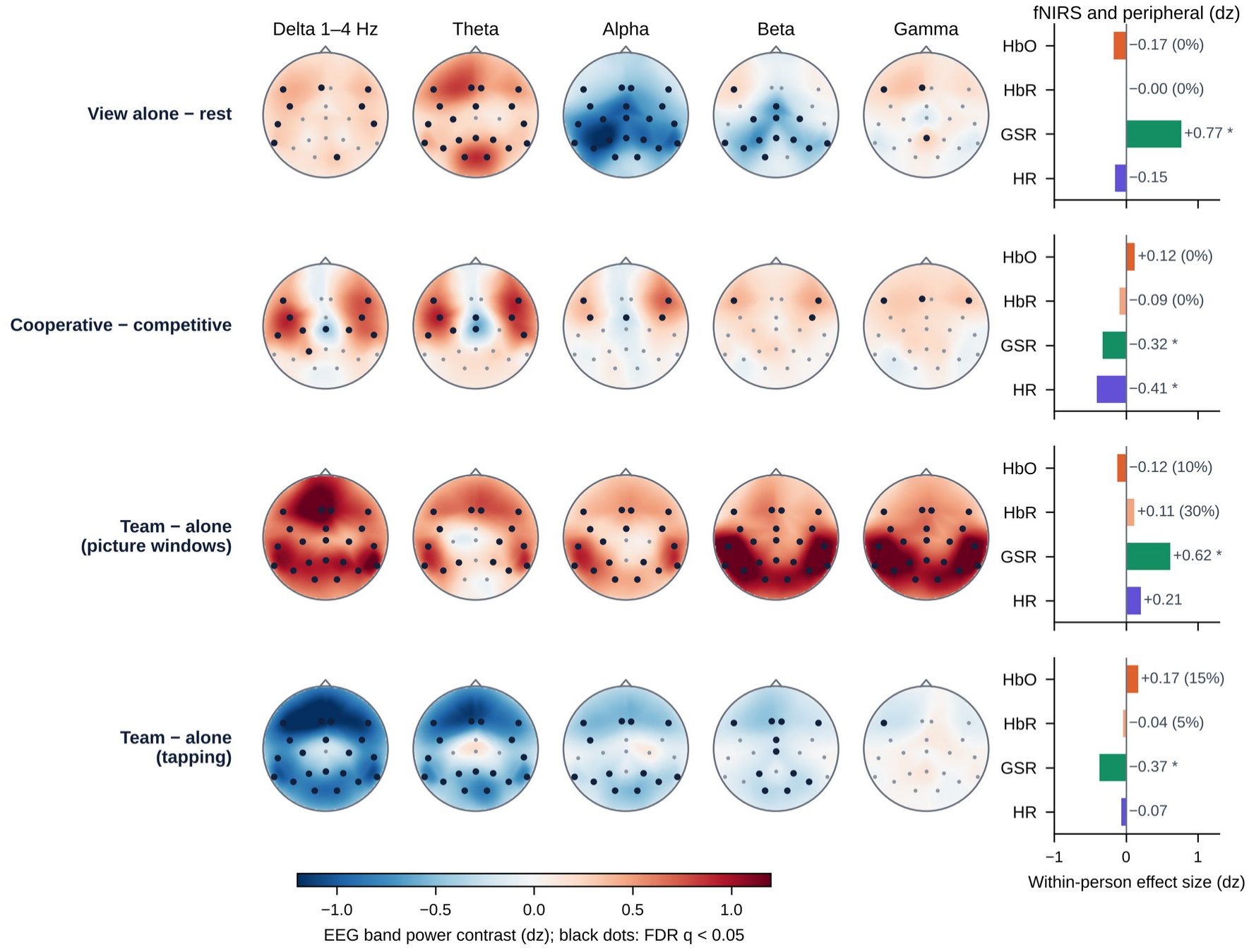
Within-subject contrasts for the four binary problems on the windows used by the classifiers. Conventions as in Figure 3.

**Figure B3.**
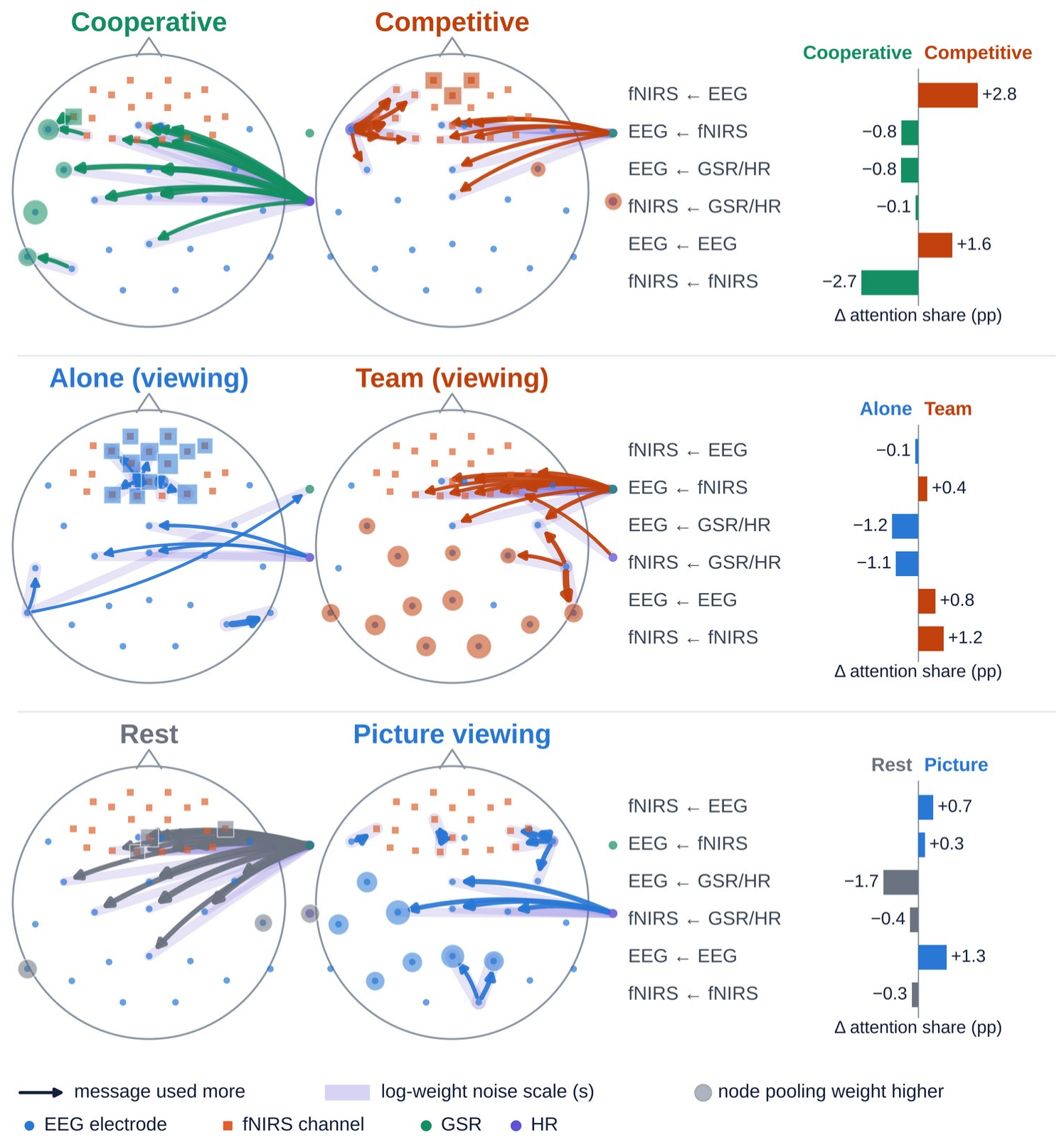
Held-out attention for the binary contrasts: edges each class uses more than the other (arrows), their log-weight noise scale s (violet bands) and sensors with a higher node pooling weight; bars give the difference in attention share between sender and receiver types (pp). Held-out maps correlated with all-data maps at *r* = 0.94 to 0.97, and class differences replicated for *cooperative* versus *competitive* play (*r* = 0.68) and *rest* versus *viewing* (*r* = 0.73) more than for *alone* versus *team* viewing (*r* = 0.30).

**Figure B4.**
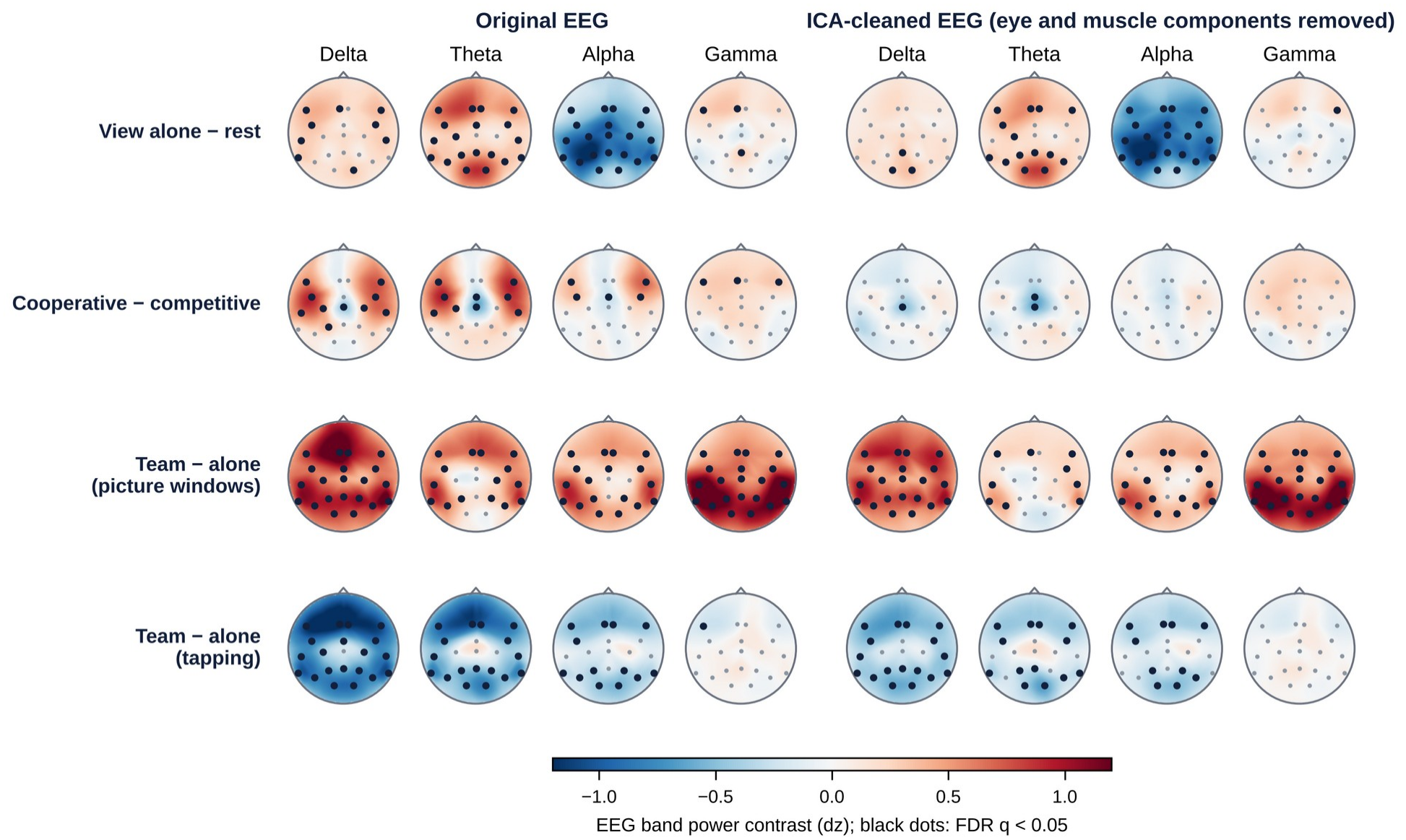
Model-free EEG contrasts before (left) and after (right) removal of the independent components classified as eye or muscle activity (ICLabel probability at least 0.8), on the same windows and with the same statistics as Figure B2: paired effect size d_z_ of per-subject standardized log band power; black dots: FDR q < 0.05. The alpha decrease of picture viewing and the midline theta difference between the games remain after cleaning, the lateral delta and theta differences between the games disappear, and the broadband increase in team picture viewing remains.

**Table B1.**
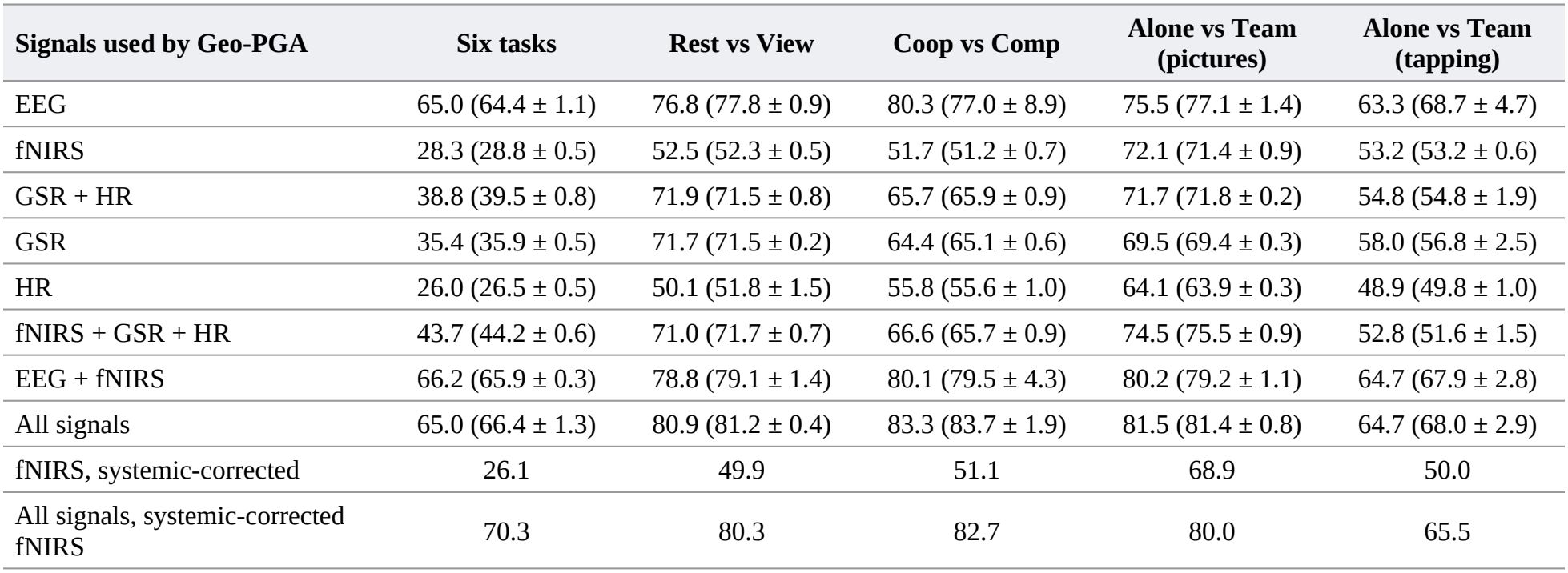
Geo-PGA with subsets of the signals and with fNIRS after global-component regression (one seed). Balanced accuracy (%). For the signal subsets: seed 0 (mean ± standard deviation of three seeds).

**Table B2.**
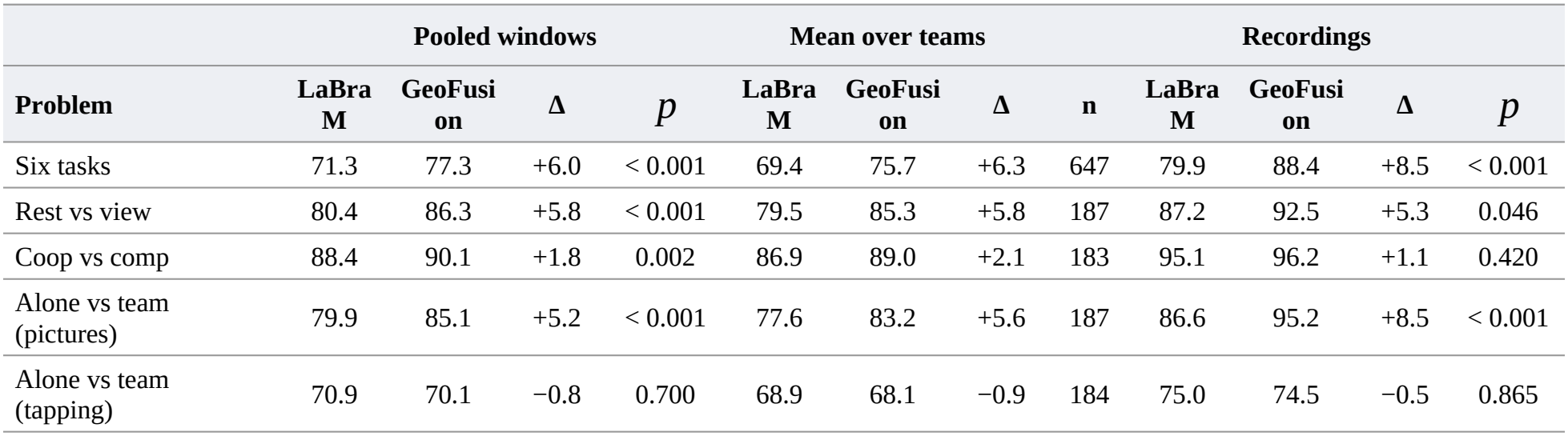
GeoFusion and LaBraM at three levels: pooled windows, mean over test teams, and recordings (probabilities averaged per participant, task and condition). Δ in pp with team-bootstrap *p*. Pooled-window intervals and p values use 10,000 team resamples; team-mean intervals and recording-level intervals and p values use 2,000. Scorable teams (with windows of every class): 39, 40, 39, 40 and 39 for the five problems.

**Table B3.**
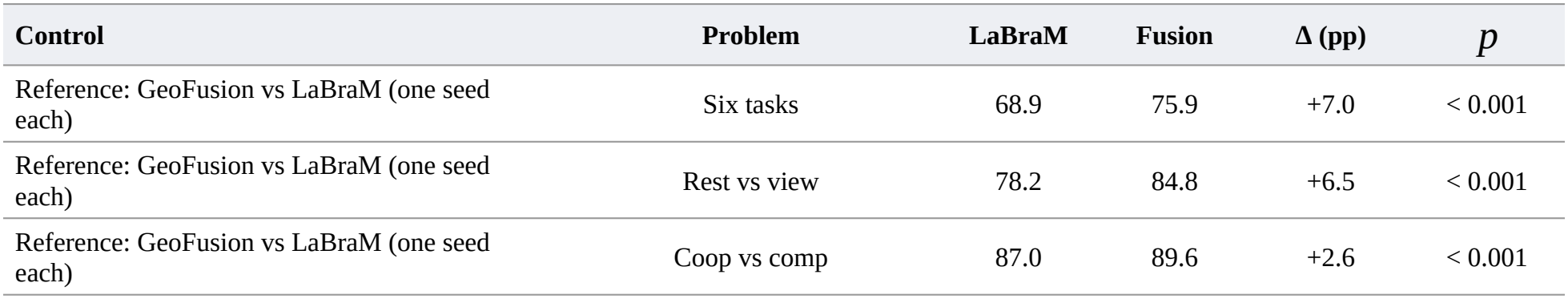
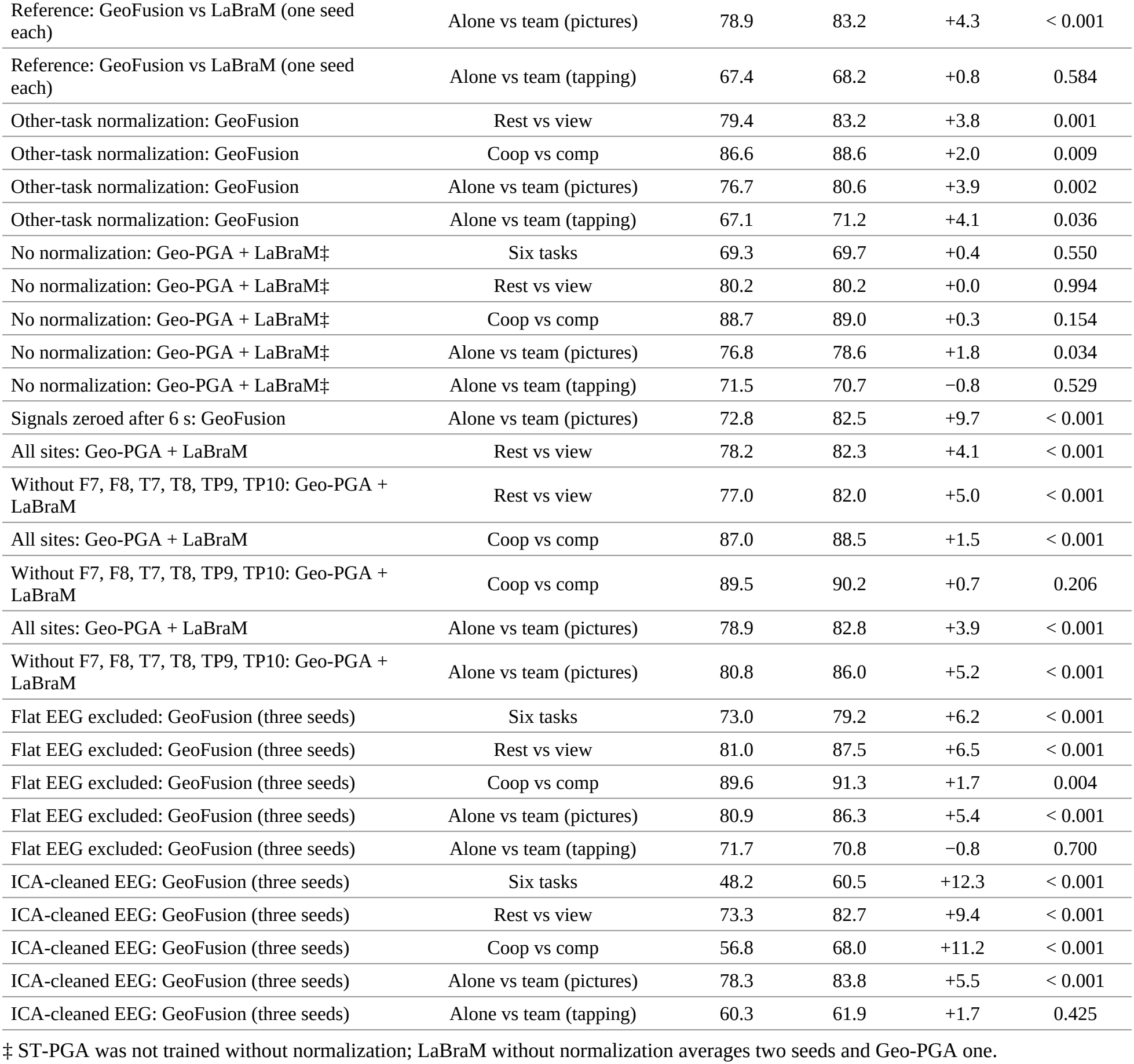
Normalization, timing and artifact controls (one seed per branch unless stated). Balanced accuracy (%) of LaBraM and of the fusion named in each row, and their difference (pp). ICA rows: three repeats per branch; changes from the original analysis, the separate repeats and a graph without EEG are given in Table B11.

**Table B4.**
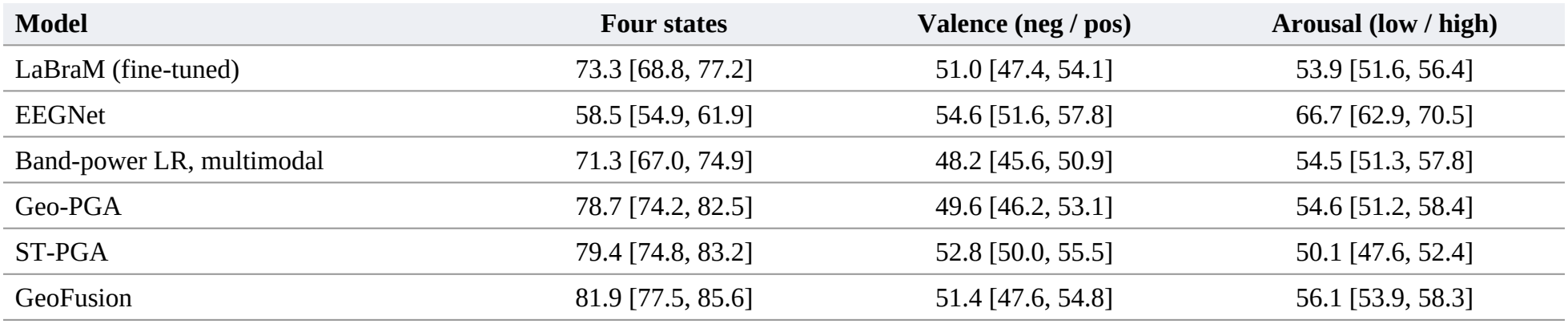
Secondary problems: four states, and valence and arousal of individual pictures (neutral ratings removed). Balanced accuracy (%) with 95% intervals; Geo-PGA and ST-PGA used one seed for valence and arousal.

**Table B5.**
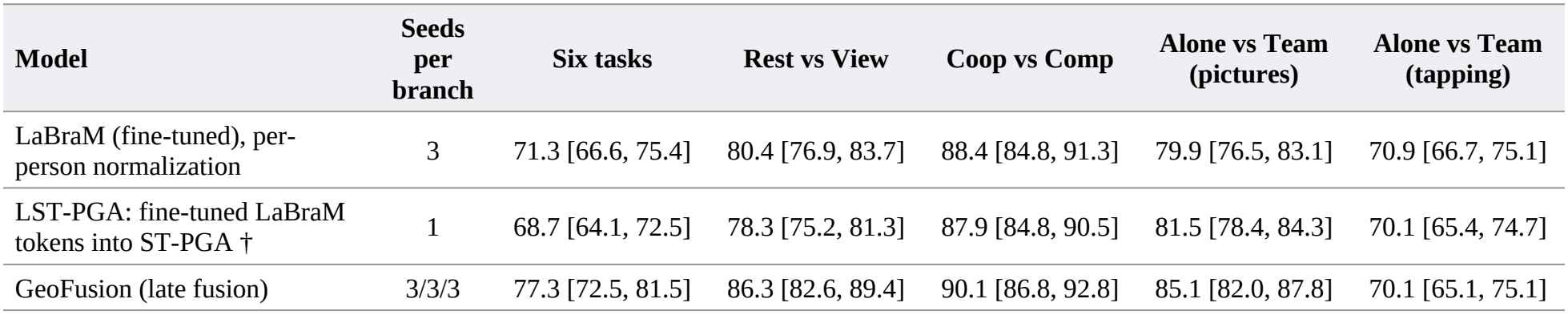
Two-stage feature fusion with frozen LaBraM tokens: LST-PGA feeds the patch tokens of the LaBraM fine-tuned on the same training teams into ST-PGA (one seed).

**Table B6.**
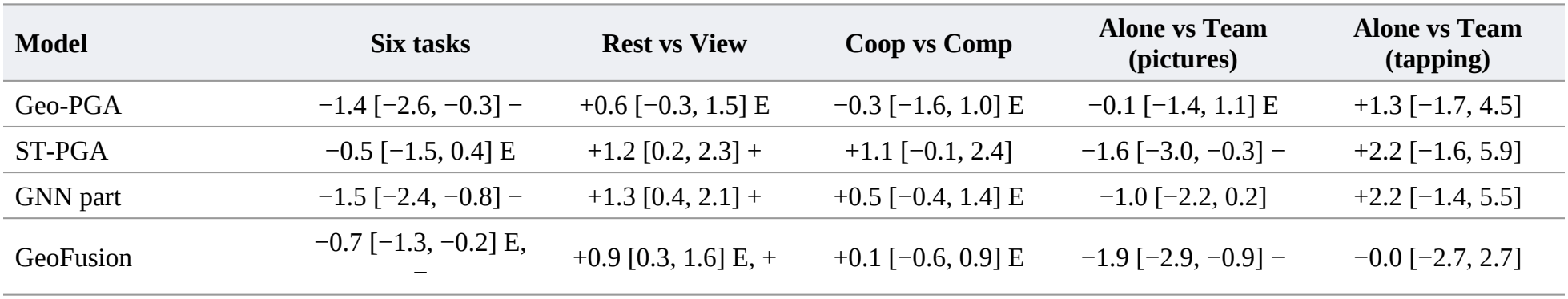
Geometry ablation for every model: with minus without geometry (pp) and 90% team-bootstrap interval (three seeds per model). E: equivalent within ±2 pp; +: interval above zero; −: below zero.

**Table B7.**
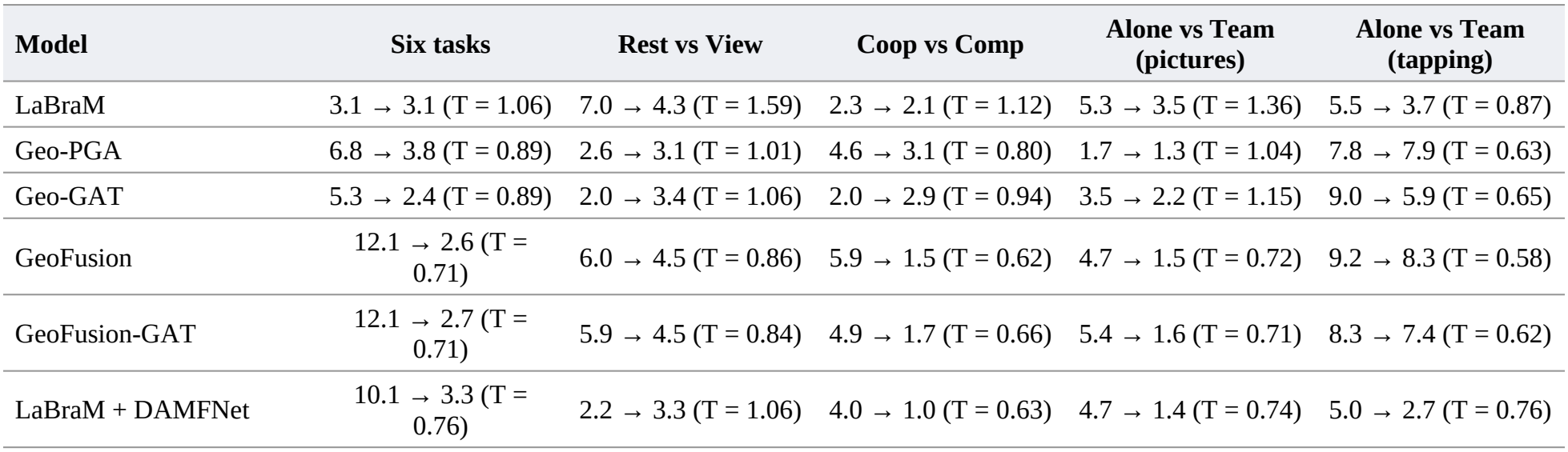
Retrospective temperature scaling of pooled out-of-fold probabilities: expected calibration error (%, 15 bins) and mean fitted temperature (T < 1 sharpens the probabilities).

**Table B8.**
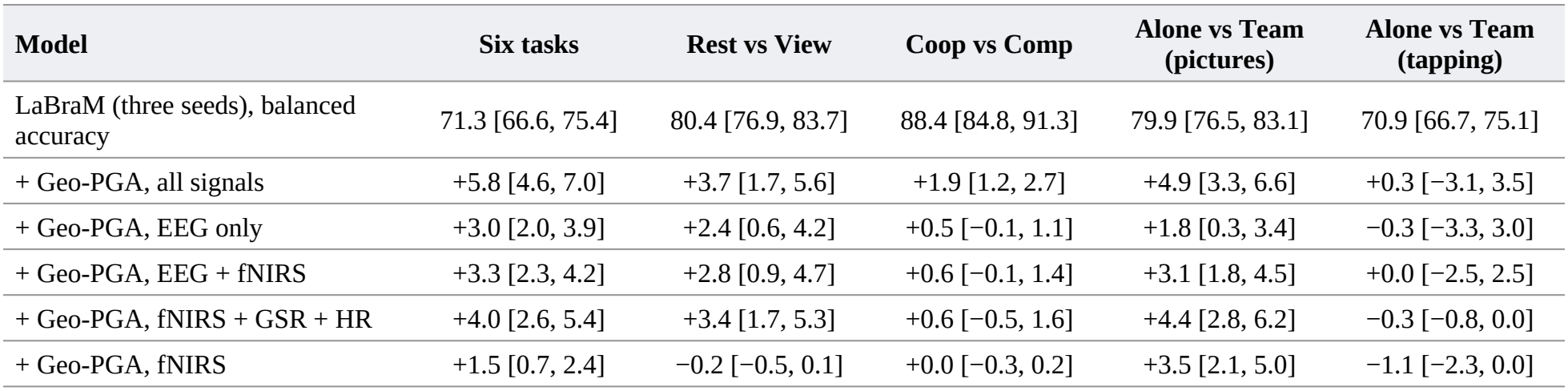
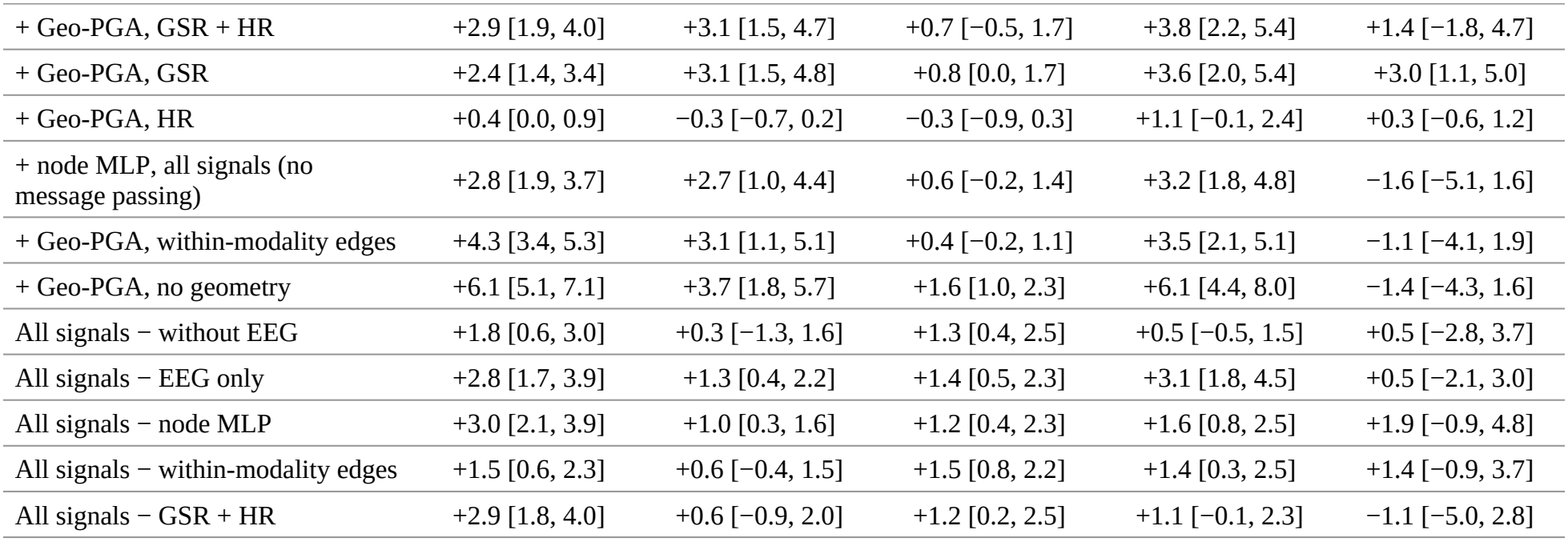
What the graph branch adds to LaBraM. First row: balanced accuracy (%) of the three-seed LaBraM with 95% team-bootstrap interval. Rows starting with +: difference (pp, 95% interval) between LaBraM averaged with the named graph branch (three seeds) and LaBraM alone. Last five rows: differences between two of these fusions. Intervals that exclude zero correspond to p < 0.05.

**Table B9.**
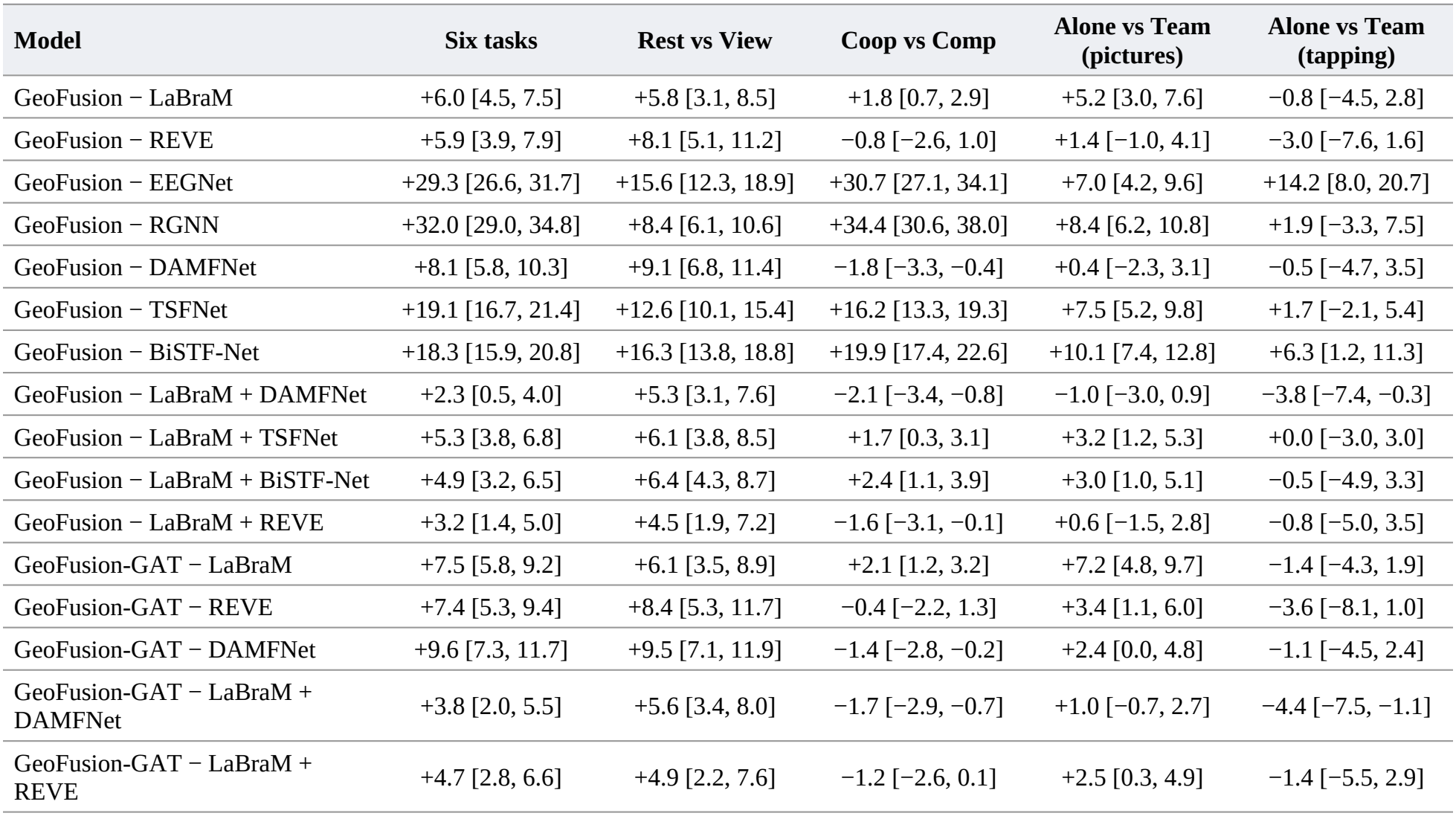
Paired differences between GeoFusion or GeoFusion-GAT and each comparison model on identical windows. Differences in pp with 95% team-bootstrap intervals (10,000 resamples); intervals that exclude zero correspond to p < 0.05. EEGNet, RGNN and the comparators with one seed are as in Tables 3 and 4.

**Table B10.**
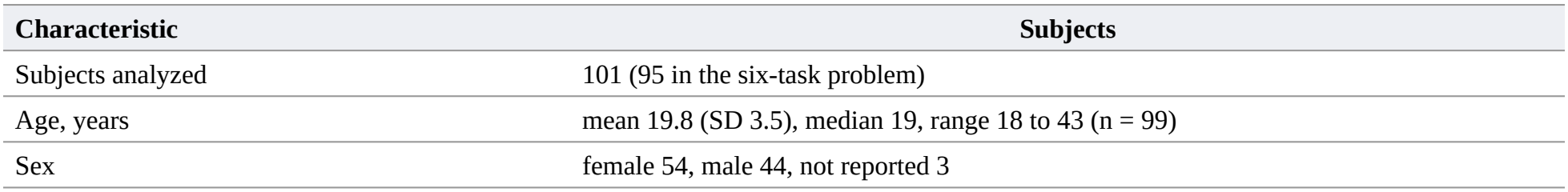
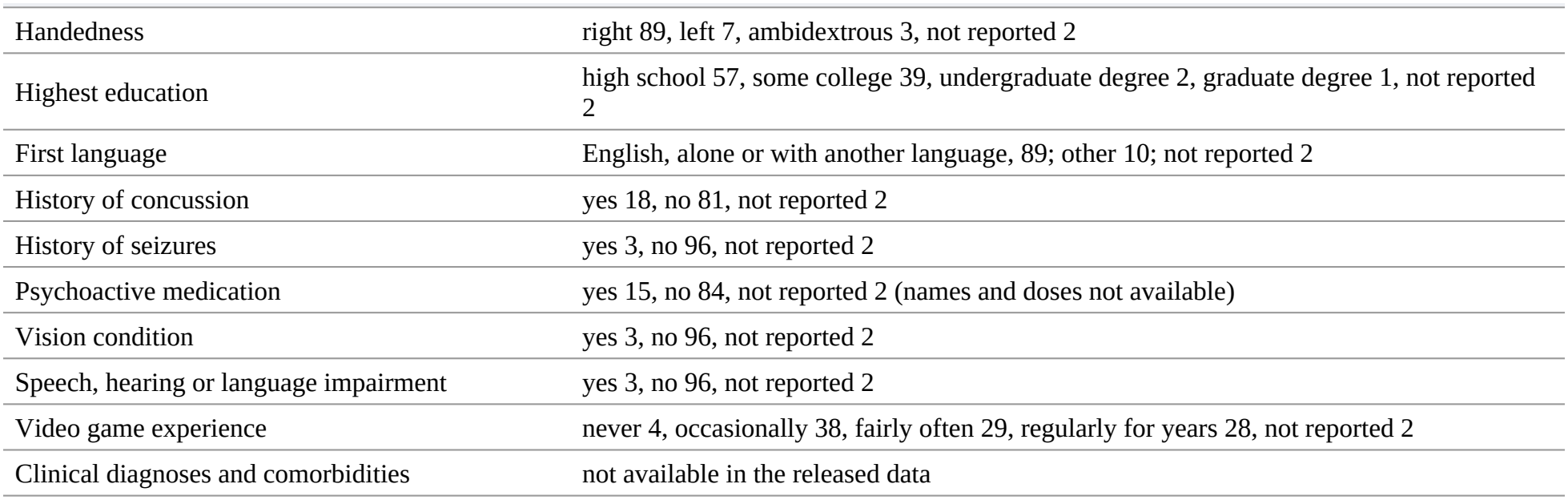
Self-reported characteristics of the analyzed subjects. Answers to the ToMCAT pre-session questionnaire [15]. Counts unless stated. The subjects were healthy adult volunteers recruited at the University of Arizona; no clinical population was recorded.

**Table B11.**
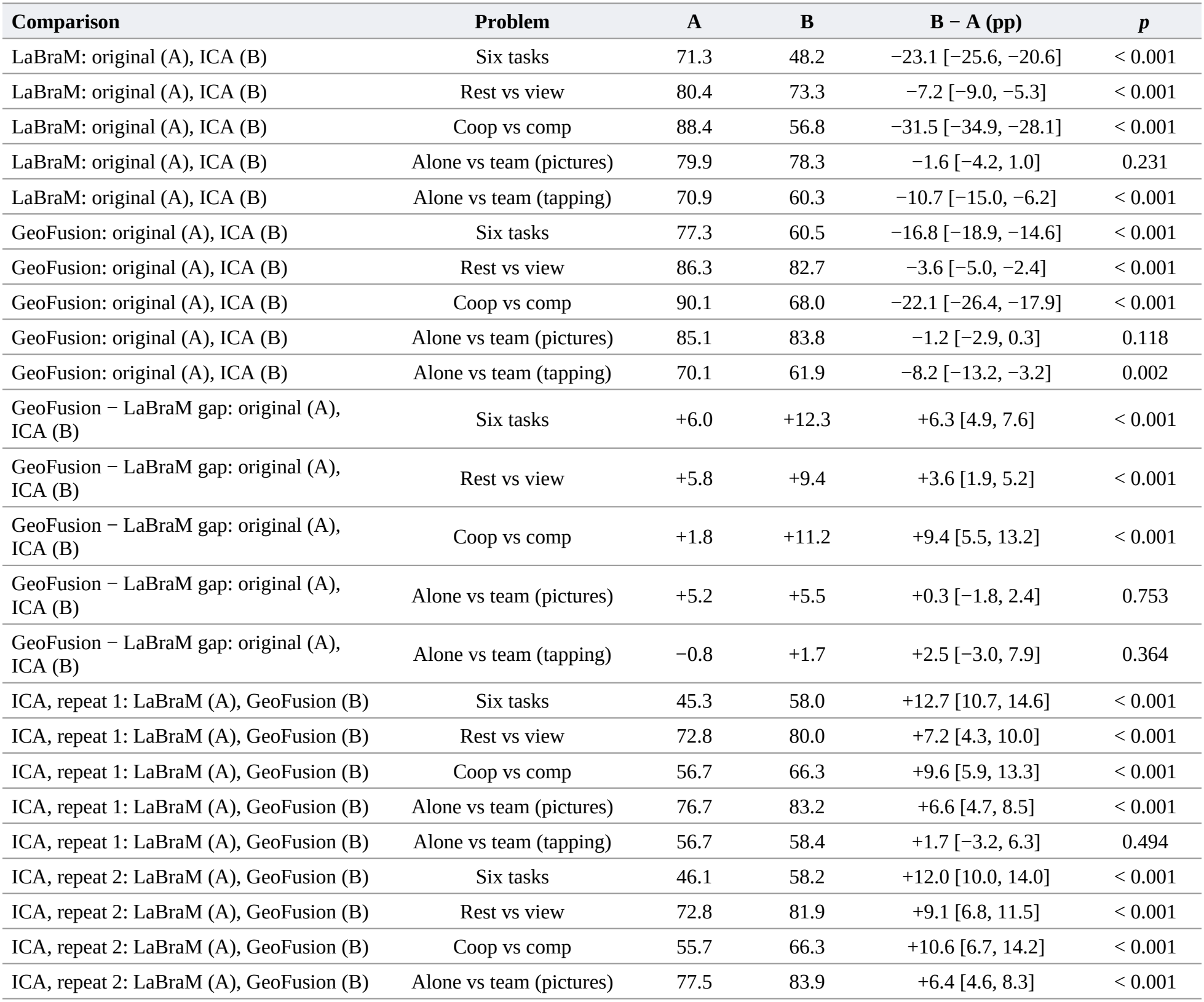
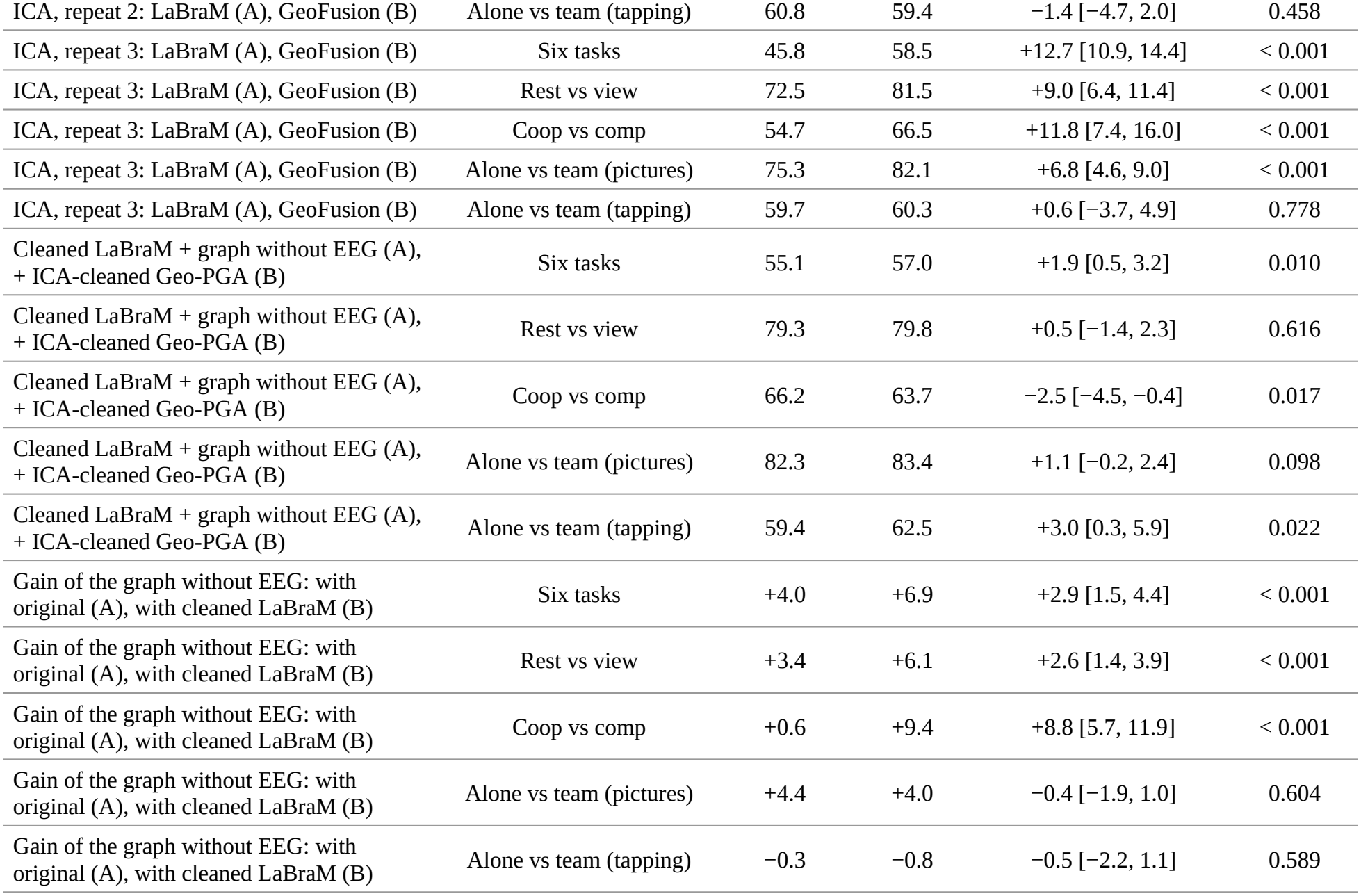
ICA control in detail. All models were retrained on the ICA-cleaned EEG with the same windows, outer folds, inner validation teams and seeds as the original analysis. A and B: balanced accuracy (%), or GeoFusion minus LaBraM and graph gains (pp) in the gap and gain rows; B − A in pp with 95% paired team-bootstrap interval (10,000 resamples, the same resampled teams for every score of a problem). Rows without a repeat number use the three-seed probability ensembles; repeat rows use one seed per branch. The graph without EEG is Geo-PGA with fNIRS, GSR and HR (three seeds), whose input is the same in both analyses.

