## Appendices and Supplemental materials for "GeoFusion: Fusing a sensor-level EEG, fNIRS and physiology graph with EEG foundation models to classify task conditions across held-out teams"

**Table A1.** Initialization, input scaling and training settings of the four branches. Geo-GAT and ST-GAT use the same settings as Geo-PGA and ST-PGA without the KL term and attention sampling. All branches used class-weighted cross-entropy with label smoothing 0.05, a one-cycle learning-rate schedule, gradient clipping at 1.0 and checkpoint selection by inner-validation balanced accuracy (one deterministic pass, patience in parentheses); 15% of the training teams formed the inner validation set.

| | Geo-PGA / Geo-GAT | ST-PGA / ST-GAT | LaBraM | REVE |
| --- | --- | --- | --- | --- |
| Initialization | random (seed of the repeat) | random (seed of the repeat) | public LaBraM-Base checkpoint [18] | public REVE-Base checkpoint [19] |

| | Geo-PGA / Geo-GAT | ST-PGA / ST-GAT | LaBraM | REVE |
|---|---|---|---|---|
| Input | 43 nodes, 8 s | 43 × 8 tokens | 19 electrodes × 8 patches | 21 electrodes with 3-D coordinates, 200-sample patches (overlap 20) |
| Input scaling | EEG ÷ 50 µV, clip ±20; band power z, clip ±6; fNIRS, GSR, HR clip ±10 | as Geo-PGA | EEG in 0.1 mV, clip ±10 | window ÷ robust SD, clip ±15 |
| Layers / heads / hidden | 2 / 4 / 64 | 3 / 4 / 96 | 12 / 10 / 200 | 22 / 8 / 512 |
| Parameters | 165 k | 523 k | 5.8 M | 69 M |
| Optimizer, learning rate | AdamW, $10^{-3}$, weight decay 0.01 | AdamW, $10^{-3}$, weight decay 0.01 | AdamW, $5 \times 10^{-4}$, layer decay 0.65, weight decay 0.05 | AdamW, $2 \times 10^{-4}$, layer decay 0.8, head ×10 |
| Batch size | 128 | 128 | 128 | 64 |
| Epochs (patience) | 40 (8) | 60 (12) | 20 (8) | 20 (8) |
| Regularization | KL 0.01 (PGA only), dropout 0.25, modality dropout 0.1 | KL 0.01 (PGA only), dropout 0.25, modality dropout 0.1 | – | weight decay 0.05 |
| Test-time inference | 10 attention samples (PGA); one pass (GAT) | 10 attention samples (PGA); one pass (GAT) | – | – |
| Seeds (repeats) | 3 | 3 | 3 | 3 |

**Table A2.** Re-implementation of the comparison networks and RGNN for ToMCAT. Original: setting in the source publication. ToMCAT: our adaptation. All models used the same folds, windows, per-person normalization, inner validation and early stopping.

| Model | Original | ToMCAT adaptation |
|---|---|---|
| DAMFNet | 3-s windows, EEG and HbR, strip convolutions and inception modules, SAM / TAM fusion nodes, DRM, Res-STAM, three heads, Adam $10^{-4}$ | 8-s windows; EEG averaged to 50 Hz; HbO and HbR as two channels; same modules with kernels scaled to 21 and 20 channels; summed losses of three heads; AdamW $3 \times 10^{-4}$ |
| TSFNet | 16 × 16 scalp images, 3-s EEG with 11 lagged 3-s fNIRS windows, EFGF, CAFE, weighted mean of three heads, PCC losses, Adam $10^{-3}$ | 16 × 16 Gaussian-RBF images; 8-s EEG and concurrent 8-s fNIRS (no lagged windows); same kernels and strides; EFGF and CAFE; loss weights 0.2 for EEG and fNIRS heads; AdamW $10^{-3}$ |
| BiSTF-Net | 16 × 16 images, 3-s EEG with 11 lagged fNIRS windows, Bi-CMG, ATA (Bi-GRU, PCC loss), SCAF (MSE loss), auxiliary EEG head, AdamW $5 \times 10^{-4}$ | 16 × 16 Gaussian-RBF images; concurrent fNIRS, so ATA aligns within the window; loss weights 2, 1, 0.2 and 1 with warm-up; AdamW $5 \times 10^{-4}$ |
| RGNN | DE features of 62 electrodes, SGC, learnable adjacency $\min(1, \delta/d^2)$ with global links, L1, NodeDAT, EmotionDL | per-subject standardized log band power of 21 electrodes (5 bands); two SGC hops; learnable symmetric adjacency initialized as $\min(1, \kappa/d^2)$ with $\kappa$ set so that 20% of entries exceed 0.1; global connections between the nine symmetric electrode pairs initialized at −1; sum pooling; L1 $10^{-3}$; no NodeDAT or EmotionDL; AdamW $10^{-3}$, batch 128 |

**Table A3.** Properties of related models. Geometry: how sensor positions enter the model. Cross-modal interaction: where EEG and fNIRS (or peripheral) information is combined.

| Model | Modalities | Geometry | Sensor representation | Cross-modal interaction | Edge uncertainty | Pre-trained | Evaluation |
|---|---|---|---|---|---|---|---|
| DGCNN [26] | EEG | learned adjacency | graph of electrodes | – | ○ | ○ | within / cross-subject |
| RGNN [27] | EEG | distance-initialized adjacency | graph of electrodes | – | ○ | ○ | within / cross-subject |

| Model | Modalities | Geometry | Sensor representation | Cross-modal interaction | Edge uncertainty | Pre-trained | Evaluation |
|---|---|---|---|---|---|---|---|
| MA-MP-GF [31] | EEG, fNIRS | spatial mapping matrix | graph of channels (GCN) | modality attention in graph convolution | ○ | ○ | within / cross-subject |
| DAMFNet [20] | EEG, fNIRS | ○ | channel strips (CNN) | SE attention on feature maps, concatenation | ○ | ○ | within subject |
| TSFNet [21] | EEG, fNIRS | 2-D projection | $16 \times 16$ image (3-D CNN) | hybrid attention map, cross-attention, weighted decisions | ○ | ○ | cross-session |
| BiSTF-Net [22] | EEG, fNIRS | 2-D projection | $16 \times 16$ image (3-D CNN) | bidirectional cross-attention, temporal alignment, transformer | ○ | ○ | within subject |
| LaBraM [18] | EEG | channel embedding | channel-patch tokens | – | ○ | ● | cross-subject |
| REVE [19] | EEG | 3-D coordinates (absolute) | channel-patch tokens | – | ○ | ● | cross-subject |
| **Geo-PGA / GeoFusion (ours)** | EEG, fNIRS, GSR, HR | geodesic distances (relational) + coordinates | heterogeneous sensor graph | attention between individual sensor pairs; late fusion with LaBraM | ● | ● (LaBraM branch) | whole teams held out |
| **Geo-GAT / GeoFusion-GAT (ours)** | EEG, fNIRS, GSR, HR | geodesic distances (relational) + coordinates | heterogeneous sensor graph | attention between individual sensor pairs; late fusion with LaBraM | ○ | ● (LaBraM branch) | whole teams held out |

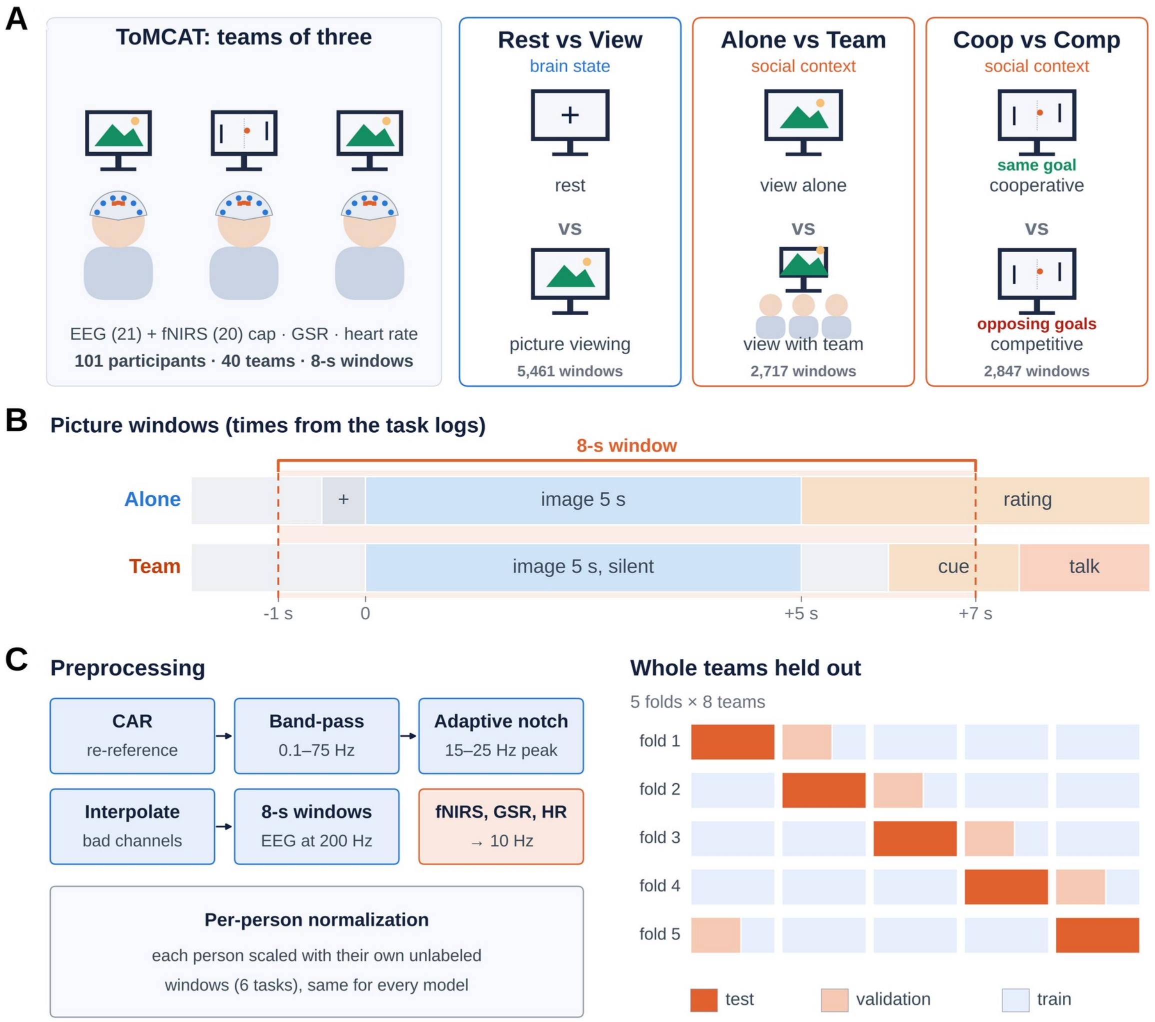


**Figure A1.** Overview of the data. (A) The ToMCAT tasks and the three binary contrasts designed to vary the social setting. (B) Alignment of the picture-locked windows with picture presentation; the team discussion starts after the window ends. (C) Preprocessing and the team-held-out cross-validation.

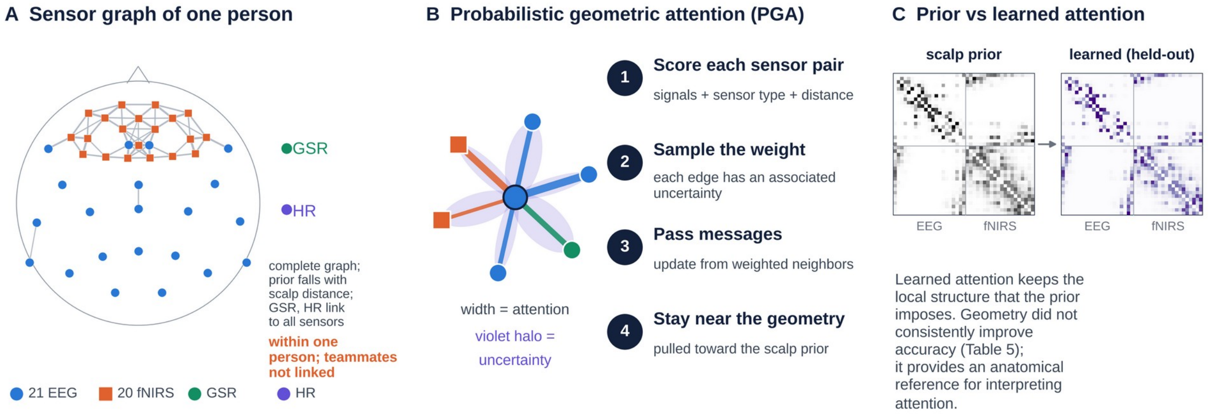


**Figure A2.** The sensor graph and probabilistic attention. (A) Graph of one person, drawn with the scalp prior; the graph is complete, GSR and heart rate are linked to all sensors, and teammates are not linked. (B) The steps of probabilistic geometric attention. (C) The scalp-distance prior and the attention learned on held-out teams for the 41 scalp sensors (last layer, mean over the binary contrasts).

### Appendix B. Additional results

**Table B1.** Geo-PGA with subsets of the signals and with fNIRS after global-component regression (one seed). Balanced accuracy (%). For the signal subsets: seed 0 (mean ± standard deviation of three seeds).

| Signals used by Geo-PGA | Six tasks | Rest vs View | Coop vs Comp | Alone vs Team (pictures) | Alone vs Team (tapping) |
|---|---|---|---|---|---|
| EEG | 65.0 (64.4 ± 1.1) | 76.8 (77.8 ± 0.9) | 80.3 (77.0 ± 8.9) | 75.5 (77.1 ± 1.4) | 63.3 (68.7 ± 4.7) |
| fNIRS | 28.3 (28.8 ± 0.5) | 52.5 (52.3 ± 0.5) | 51.7 (51.2 ± 0.7) | 72.1 (71.4 ± 0.9) | 53.2 (53.2 ± 0.6) |
| GSR + HR | 38.8 (39.5 ± 0.8) | 71.9 (71.5 ± 0.8) | 65.7 (65.9 ± 0.9) | 71.7 (71.8 ± 0.2) | 54.8 (54.8 ± 1.9) |
| GSR | 35.4 (35.9 ± 0.5) | 71.7 (71.5 ± 0.2) | 64.4 (65.1 ± 0.6) | 69.5 (69.4 ± 0.3) | 58.0 (56.8 ± 2.5) |
| HR | 26.0 (26.5 ± 0.5) | 50.1 (51.8 ± 1.5) | 55.8 (55.6 ± 1.0) | 64.1 (63.9 ± 0.3) | 48.9 (49.8 ± 1.0) |
| fNIRS + GSR + HR | 43.7 (44.2 ± 0.6) | 71.0 (71.7 ± 0.7) | 66.6 (65.7 ± 0.9) | 74.5 (75.5 ± 0.9) | 52.8 (51.6 ± 1.5) |
| EEG + fNIRS | 66.2 (65.9 ± 0.3) | 78.8 (79.1 ± 1.4) | 80.1 (79.5 ± 4.3) | 80.2 (79.2 ± 1.1) | 64.7 (67.9 ± 2.8) |
| All signals | 65.0 (66.4 ± 1.3) | 80.9 (81.2 ± 0.4) | 83.3 (83.7 ± 1.9) | 81.5 (81.4 ± 0.8) | 64.7 (68.0 ± 2.9) |
| fNIRS, systemic-corrected | 26.1 | 49.9 | 51.1 | 68.9 | 50.0 |
| All signals, systemic-corrected fNIRS | 70.3 | 80.3 | 82.7 | 80.0 | 65.5 |

**Table B2.** GeoFusion and LaBraM at three levels: pooled windows, mean over test teams, and recordings (probabilities averaged per participant, task and condition). Δ in pp with team-bootstrap $p$. Pooled-window intervals and p values use 10,000 team resamples; team-mean intervals and recording-level intervals and p values use 2,000. Scorable teams (with windows of every class): 39, 40, 39, 40 and 39 for the five problems.

| | Pooled windows | | | | Mean over teams | | | Recordings | | | | |
|---|---|---|---|---|---|---|---|---|---|---|---|---|
| **Problem** | **LaBraM** | **GeoFusion** | **Δ** | $p$ | **LaBraM** | **GeoFusion** | **Δ** | **n** | **LaBraM** | **GeoFusion** | **Δ** | $p$ |
| Six tasks | 71.3 | 77.3 | +6.0 | < 0.001 | 69.4 | 75.7 | +6.3 | 647 | 79.9 | 88.4 | +8.5 | < 0.001 |
| Rest vs view | 80.4 | 86.3 | +5.8 | < 0.001 | 79.5 | 85.3 | +5.8 | 187 | 87.2 | 92.5 | +5.3 | 0.046 |
| Coop vs comp | 88.4 | 90.1 | +1.8 | 0.002 | 86.9 | 89.0 | +2.1 | 183 | 95.1 | 96.2 | +1.1 | 0.420 |
| Alone vs team (pictures) | 79.9 | 85.1 | +5.2 | < 0.001 | 77.6 | 83.2 | +5.6 | 187 | 86.6 | 95.2 | +8.5 | < 0.001 |
| Alone vs team (tapping) | 70.9 | 70.1 | −0.8 | 0.700 | 68.9 | 68.1 | −0.9 | 184 | 75.0 | 74.5 | −0.5 | 0.865 |

**Table B3.** Normalization, timing and artifact controls (one seed per branch unless stated). Balanced accuracy (%) of LaBraM and of the fusion named in each row, and their difference (pp). ICA rows: three repeats per branch; changes from the original analysis, the separate repeats and a graph without EEG are given in Table B11.

| Control | Problem | LaBraM | Fusion | Δ (pp) | $p$ |
|---|---|---|---|---|---|
| Reference: GeoFusion vs LaBraM (one seed each) | Six tasks | 68.9 | 75.9 | +7.0 | < 0.001 |
| Reference: GeoFusion vs LaBraM (one seed each) | Rest vs view | 78.2 | 84.8 | +6.5 | < 0.001 |
| Reference: GeoFusion vs LaBraM (one seed each) | Coop vs comp | 87.0 | 89.6 | +2.6 | < 0.001 |

| Control | Problem | LaBraM | Fusion | Δ (pp) | $p$ |
|---|---|---|---|---|---|
| Reference: GeoFusion vs LaBraM (one seed each) | Alone vs team (pictures) | 78.9 | 83.2 | +4.3 | < 0.001 |
| Reference: GeoFusion vs LaBraM (one seed each) | Alone vs team (tapping) | 67.4 | 68.2 | +0.8 | 0.584 |
| Other-task normalization: GeoFusion | Rest vs view | 79.4 | 83.2 | +3.8 | 0.001 |
| Other-task normalization: GeoFusion | Coop vs comp | 86.6 | 88.6 | +2.0 | 0.009 |
| Other-task normalization: GeoFusion | Alone vs team (pictures) | 76.7 | 80.6 | +3.9 | 0.002 |
| Other-task normalization: GeoFusion | Alone vs team (tapping) | 67.1 | 71.2 | +4.1 | 0.036 |
| No normalization: Geo-PGA + LaBraM‡ | Six tasks | 69.3 | 69.7 | +0.4 | 0.550 |
| No normalization: Geo-PGA + LaBraM‡ | Rest vs view | 80.2 | 80.2 | +0.0 | 0.994 |
| No normalization: Geo-PGA + LaBraM‡ | Coop vs comp | 88.7 | 89.0 | +0.3 | 0.154 |
| No normalization: Geo-PGA + LaBraM‡ | Alone vs team (pictures) | 76.8 | 78.6 | +1.8 | 0.034 |
| No normalization: Geo-PGA + LaBraM‡ | Alone vs team (tapping) | 71.5 | 70.7 | −0.8 | 0.529 |
| Signals zeroed after 6 s: GeoFusion | Alone vs team (pictures) | 72.8 | 82.5 | +9.7 | < 0.001 |
| All sites: Geo-PGA + LaBraM | Rest vs view | 78.2 | 82.3 | +4.1 | < 0.001 |
| Without F7, F8, T7, T8, TP9, TP10: Geo-PGA + LaBraM | Rest vs view | 77.0 | 82.0 | +5.0 | < 0.001 |
| All sites: Geo-PGA + LaBraM | Coop vs comp | 87.0 | 88.5 | +1.5 | < 0.001 |
| Without F7, F8, T7, T8, TP9, TP10: Geo-PGA + LaBraM | Coop vs comp | 89.5 | 90.2 | +0.7 | 0.206 |
| All sites: Geo-PGA + LaBraM | Alone vs team (pictures) | 78.9 | 82.8 | +3.9 | < 0.001 |
| Without F7, F8, T7, T8, TP9, TP10: Geo-PGA + LaBraM | Alone vs team (pictures) | 80.8 | 86.0 | +5.2 | < 0.001 |
| Flat EEG excluded: GeoFusion (three seeds) | Six tasks | 73.0 | 79.2 | +6.2 | < 0.001 |
| Flat EEG excluded: GeoFusion (three seeds) | Rest vs view | 81.0 | 87.5 | +6.5 | < 0.001 |
| Flat EEG excluded: GeoFusion (three seeds) | Coop vs comp | 89.6 | 91.3 | +1.7 | 0.004 |
| Flat EEG excluded: GeoFusion (three seeds) | Alone vs team (pictures) | 80.9 | 86.3 | +5.4 | < 0.001 |
| Flat EEG excluded: GeoFusion (three seeds) | Alone vs team (tapping) | 71.7 | 70.8 | −0.8 | 0.700 |
| ICA-cleaned EEG: GeoFusion (three seeds) | Six tasks | 48.2 | 60.5 | +12.3 | < 0.001 |
| ICA-cleaned EEG: GeoFusion (three seeds) | Rest vs view | 73.3 | 82.7 | +9.4 | < 0.001 |
| ICA-cleaned EEG: GeoFusion (three seeds) | Coop vs comp | 56.8 | 68.0 | +11.2 | < 0.001 |
| ICA-cleaned EEG: GeoFusion (three seeds) | Alone vs team (pictures) | 78.3 | 83.8 | +5.5 | < 0.001 |
| ICA-cleaned EEG: GeoFusion (three seeds) | Alone vs team (tapping) | 60.3 | 61.9 | +1.7 | 0.425 |

‡ ST-PGA was not trained without normalization; LaBraM without normalization averages two seeds and Geo-PGA one.

**Table B4.** Secondary problems: four states, and valence and arousal of individual pictures (neutral ratings removed). Balanced accuracy (%) with 95% intervals; Geo-PGA and ST-PGA used one seed for valence and arousal.

| Model | Four states | Valence (neg / pos) | Arousal (low / high) |
|---|---|---|---|
| LaBraM (fine-tuned) | 73.3 [68.8, 77.2] | 51.0 [47.4, 54.1] | 53.9 [51.6, 56.4] |
| EEGNet | 58.5 [54.9, 61.9] | 54.6 [51.6, 57.8] | 66.7 [62.9, 70.5] |
| Band-power LR, multimodal | 71.3 [67.0, 74.9] | 48.2 [45.6, 50.9] | 54.5 [51.3, 57.8] |
| Geo-PGA | 78.7 [74.2, 82.5] | 49.6 [46.2, 53.1] | 54.6 [51.2, 58.4] |
| ST-PGA | 79.4 [74.8, 83.2] | 52.8 [50.0, 55.5] | 50.1 [47.6, 52.4] |
| GeoFusion | 81.9 [77.5, 85.6] | 51.4 [47.6, 54.8] | 56.1 [53.9, 58.3] |

**Table B5.** Two-stage feature fusion with frozen LaBraM tokens: LST-PGA feeds the patch tokens of the LaBraM fine-tuned on the same training teams into ST-PGA (one seed).

| Model | Seeds per branch | Six tasks | Rest vs View | Coop vs Comp | Alone vs Team (pictures) | Alone vs Team (tapping) |
|---|---|---|---|---|---|---|
| LaBraM (fine-tuned), per-person normalization | 3 | 71.3 [66.6, 75.4] | 80.4 [76.9, 83.7] | 88.4 [84.8, 91.3] | 79.9 [76.5, 83.1] | 70.9 [66.7, 75.1] |
| LST-PGA: fine-tuned LaBraM tokens into ST-PGA † | 1 | 68.7 [64.1, 72.5] | 78.3 [75.2, 81.3] | 87.9 [84.8, 90.5] | 81.5 [78.4, 84.3] | 70.1 [65.4, 74.7] |
| GeoFusion (late fusion) | 3/3/3 | 77.3 [72.5, 81.5] | 86.3 [82.6, 89.4] | 90.1 [86.8, 92.8] | 85.1 [82.0, 87.8] | 70.1 [65.1, 75.1] |

**Table B6.** Geometry ablation for every model: with minus without geometry (pp) and 90% team-bootstrap interval (three seeds per model). E: equivalent within ±2 pp; +: interval above zero; −: below zero.

| Model | Six tasks | Rest vs View | Coop vs Comp | Alone vs Team (pictures) | Alone vs Team (tapping) |
|---|---|---|---|---|---|
| Geo-PGA | −1.4 [−2.6, −0.3] − | +0.6 [−0.3, 1.5] E | −0.3 [−1.6, 1.0] E | −0.1 [−1.4, 1.1] E | +1.3 [−1.7, 4.5] |
| ST-PGA | −0.5 [−1.5, 0.4] E | +1.2 [0.2, 2.3] + | +1.1 [−0.1, 2.4] | −1.6 [−3.0, −0.3] − | +2.2 [−1.6, 5.9] |
| GNN part | −1.5 [−2.4, −0.8] − | +1.3 [0.4, 2.1] + | +0.5 [−0.4, 1.4] E | −1.0 [−2.2, 0.2] | +2.2 [−1.4, 5.5] |
| GeoFusion | −0.7 [−1.3, −0.2] E, − | +0.9 [0.3, 1.6] E, + | +0.1 [−0.6, 0.9] E | −1.9 [−2.9, −0.9] − | −0.0 [−2.7, 2.7] |

**Table B7.** Retrospective temperature scaling of pooled out-of-fold probabilities: expected calibration error (%, 15 bins) and mean fitted temperature ($T < 1$ sharpens the probabilities).

| Model | Six tasks | Rest vs View | Coop vs Comp | Alone vs Team (pictures) | Alone vs Team (tapping) |
|---|---|---|---|---|---|
| LaBraM | 3.1 → 3.1 (T = 1.06) | 7.0 → 4.3 (T = 1.59) | 2.3 → 2.1 (T = 1.12) | 5.3 → 3.5 (T = 1.36) | 5.5 → 3.7 (T = 0.87) |
| Geo-PGA | 6.8 → 3.8 (T = 0.89) | 2.6 → 3.1 (T = 1.01) | 4.6 → 3.1 (T = 0.80) | 1.7 → 1.3 (T = 1.04) | 7.8 → 7.9 (T = 0.63) |
| Geo-GAT | 5.3 → 2.4 (T = 0.89) | 2.0 → 3.4 (T = 1.06) | 2.0 → 2.9 (T = 0.94) | 3.5 → 2.2 (T = 1.15) | 9.0 → 5.9 (T = 0.65) |
| GeoFusion | 12.1 → 2.6 (T = 0.71) | 6.0 → 4.5 (T = 0.86) | 5.9 → 1.5 (T = 0.62) | 4.7 → 1.5 (T = 0.72) | 9.2 → 8.3 (T = 0.58) |
| GeoFusion-GAT | 12.1 → 2.7 (T = 0.71) | 5.9 → 4.5 (T = 0.84) | 4.9 → 1.7 (T = 0.66) | 5.4 → 1.6 (T = 0.71) | 8.3 → 7.4 (T = 0.62) |
| LaBraM + DAMFNet | 10.1 → 3.3 (T = 0.76) | 2.2 → 3.3 (T = 1.06) | 4.0 → 1.0 (T = 0.63) | 4.7 → 1.4 (T = 0.74) | 5.0 → 2.7 (T = 0.76) |

**Table B8. What the graph branch adds to LaBraM.** First row: balanced accuracy (%) of the three-seed LaBraM with 95% team-bootstrap interval. Rows starting with +: difference (pp, 95% interval) between LaBraM averaged with the named graph branch (three seeds) and LaBraM alone. Last five rows: differences between two of these fusions. Intervals that exclude zero correspond to $p < 0.05$.

| Model | Six tasks | Rest vs View | Coop vs Comp | Alone vs Team (pictures) | Alone vs Team (tapping) |
|---|---|---|---|---|---|
| LaBraM (three seeds), balanced accuracy | 71.3 [66.6, 75.4] | 80.4 [76.9, 83.7] | 88.4 [84.8, 91.3] | 79.9 [76.5, 83.1] | 70.9 [66.7, 75.1] |
| + Geo-PGA, all signals | +5.8 [4.6, 7.0] | +3.7 [1.7, 5.6] | +1.9 [1.2, 2.7] | +4.9 [3.3, 6.6] | +0.3 [−3.1, 3.5] |
| + Geo-PGA, EEG only | +3.0 [2.0, 3.9] | +2.4 [0.6, 4.2] | +0.5 [−0.1, 1.1] | +1.8 [0.3, 3.4] | −0.3 [−3.3, 3.0] |
| + Geo-PGA, EEG + fNIRS | +3.3 [2.3, 4.2] | +2.8 [0.9, 4.7] | +0.6 [−0.1, 1.4] | +3.1 [1.8, 4.5] | +0.0 [−2.5, 2.5] |
| + Geo-PGA, fNIRS + GSR + HR | +4.0 [2.6, 5.4] | +3.4 [1.7, 5.3] | +0.6 [−0.5, 1.6] | +4.4 [2.8, 6.2] | −0.3 [−0.8, 0.0] |
| + Geo-PGA, fNIRS | +1.5 [0.7, 2.4] | −0.2 [−0.5, 0.1] | +0.0 [−0.3, 0.2] | +3.5 [2.1, 5.0] | −1.1 [−2.3, 0.0] |

| Model | Six tasks | Rest vs View | Coop vs Comp | Alone vs Team (pictures) | Alone vs Team (tapping) |
| --- | --- | --- | --- | --- | --- |
| + Geo-PGA, GSR + HR | +2.9 [1.9, 4.0] | +3.1 [1.5, 4.7] | +0.7 [−0.5, 1.7] | +3.8 [2.2, 5.4] | +1.4 [−1.8, 4.7] |
| + Geo-PGA, GSR | +2.4 [1.4, 3.4] | +3.1 [1.5, 4.8] | +0.8 [0.0, 1.7] | +3.6 [2.0, 5.4] | +3.0 [1.1, 5.0] |
| + Geo-PGA, HR | +0.4 [0.0, 0.9] | −0.3 [−0.7, 0.2] | −0.3 [−0.9, 0.3] | +1.1 [−0.1, 2.4] | +0.3 [−0.6, 1.2] |
| + node MLP, all signals (no message passing) | +2.8 [1.9, 3.7] | +2.7 [1.0, 4.4] | +0.6 [−0.2, 1.4] | +3.2 [1.8, 4.8] | −1.6 [−5.1, 1.6] |
| + Geo-PGA, within-modality edges | +4.3 [3.4, 5.3] | +3.1 [1.1, 5.1] | +0.4 [−0.2, 1.1] | +3.5 [2.1, 5.1] | −1.1 [−4.1, 1.9] |
| + Geo-PGA, no geometry | +6.1 [5.1, 7.1] | +3.7 [1.8, 5.7] | +1.6 [1.0, 2.3] | +6.1 [4.4, 8.0] | −1.4 [−4.3, 1.6] |
| All signals − without EEG | +1.8 [0.6, 3.0] | +0.3 [−1.3, 1.6] | +1.3 [0.4, 2.5] | +0.5 [−0.5, 1.5] | +0.5 [−2.8, 3.7] |
| All signals − EEG only | +2.8 [1.7, 3.9] | +1.3 [0.4, 2.2] | +1.4 [0.5, 2.3] | +3.1 [1.8, 4.5] | +0.5 [−2.1, 3.0] |
| All signals − node MLP | +3.0 [2.1, 3.9] | +1.0 [0.3, 1.6] | +1.2 [0.4, 2.3] | +1.6 [0.8, 2.5] | +1.9 [−0.9, 4.8] |
| All signals − within-modality edges | +1.5 [0.6, 2.3] | +0.6 [−0.4, 1.5] | +1.5 [0.8, 2.2] | +1.4 [0.3, 2.5] | +1.4 [−0.9, 3.7] |
| All signals − GSR + HR | +2.9 [1.8, 4.0] | +0.6 [−0.9, 2.0] | +1.2 [0.2, 2.5] | +1.1 [−0.1, 2.3] | −1.1 [−5.0, 2.8] |

**Table B9. Paired differences between GeoFusion or GeoFusion-GAT and each comparison model on identical windows.** Differences in pp with 95% team-bootstrap intervals (10,000 resamples); intervals that exclude zero correspond to $p < 0.05$. EEGNet, RGNN and the comparators with one seed are as in Tables 3 and 4.

| Model | Six tasks | Rest vs View | Coop vs Comp | Alone vs Team (pictures) | Alone vs Team (tapping) |
| --- | --- | --- | --- | --- | --- |
| GeoFusion − LaBraM | +6.0 [4.5, 7.5] | +5.8 [3.1, 8.5] | +1.8 [0.7, 2.9] | +5.2 [3.0, 7.6] | −0.8 [−4.5, 2.8] |
| GeoFusion − REVE | +5.9 [3.9, 7.9] | +8.1 [5.1, 11.2] | −0.8 [−2.6, 1.0] | +1.4 [−1.0, 4.1] | −3.0 [−7.6, 1.6] |
| GeoFusion − EEGNet | +29.3 [26.6, 31.7] | +15.6 [12.3, 18.9] | +30.7 [27.1, 34.1] | +7.0 [4.2, 9.6] | +14.2 [8.0, 20.7] |
| GeoFusion − RGNN | +32.0 [29.0, 34.8] | +8.4 [6.1, 10.6] | +34.4 [30.6, 38.0] | +8.4 [6.2, 10.8] | +1.9 [−3.3, 7.5] |
| GeoFusion − DAMFNet | +8.1 [5.8, 10.3] | +9.1 [6.8, 11.4] | −1.8 [−3.3, −0.4] | +0.4 [−2.3, 3.1] | −0.5 [−4.7, 3.5] |
| GeoFusion − TSFNet | +19.1 [16.7, 21.4] | +12.6 [10.1, 15.4] | +16.2 [13.3, 19.3] | +7.5 [5.2, 9.8] | +1.7 [−2.1, 5.4] |
| GeoFusion − BiSTF-Net | +18.3 [15.9, 20.8] | +16.3 [13.8, 18.8] | +19.9 [17.4, 22.6] | +10.1 [7.4, 12.8] | +6.3 [1.2, 11.3] |
| GeoFusion − LaBraM + DAMFNet | +2.3 [0.5, 4.0] | +5.3 [3.1, 7.6] | −2.1 [−3.4, −0.8] | −1.0 [−3.0, 0.9] | −3.8 [−7.4, −0.3] |
| GeoFusion − LaBraM + TSFNet | +5.3 [3.8, 6.8] | +6.1 [3.8, 8.5] | +1.7 [0.3, 3.1] | +3.2 [1.2, 5.3] | +0.0 [−3.0, 3.0] |
| GeoFusion − LaBraM + BiSTF-Net | +4.9 [3.2, 6.5] | +6.4 [4.3, 8.7] | +2.4 [1.1, 3.9] | +3.0 [1.0, 5.1] | −0.5 [−4.9, 3.3] |
| GeoFusion − LaBraM + REVE | +3.2 [1.4, 5.0] | +4.5 [1.9, 7.2] | −1.6 [−3.1, −0.1] | +0.6 [−1.5, 2.8] | −0.8 [−5.0, 3.5] |
| GeoFusion-GAT − LaBraM | +7.5 [5.8, 9.2] | +6.1 [3.5, 8.9] | +2.1 [1.2, 3.2] | +7.2 [4.8, 9.7] | −1.4 [−4.3, 1.9] |
| GeoFusion-GAT − REVE | +7.4 [5.3, 9.4] | +8.4 [5.3, 11.7] | −0.4 [−2.2, 1.3] | +3.4 [1.1, 6.0] | −3.6 [−8.1, 1.0] |
| GeoFusion-GAT − DAMFNet | +9.6 [7.3, 11.7] | +9.5 [7.1, 11.9] | −1.4 [−2.8, −0.2] | +2.4 [0.0, 4.8] | −1.1 [−4.5, 2.4] |
| GeoFusion-GAT − LaBraM + DAMFNet | +3.8 [2.0, 5.5] | +5.6 [3.4, 8.0] | −1.7 [−2.9, −0.7] | +1.0 [−0.7, 2.7] | −4.4 [−7.5, −1.1] |
| GeoFusion-GAT − LaBraM + REVE | +4.7 [2.8, 6.6] | +4.9 [2.2, 7.6] | −1.2 [−2.6, 0.1] | +2.5 [0.3, 4.9] | −1.4 [−5.5, 2.9] |

**Table B10. Self-reported characteristics of the analyzed subjects.** Answers to the ToMCAT pre-session questionnaire [15]. Counts unless stated. The subjects were healthy adult volunteers recruited at the University of Arizona; no clinical population was recorded.

| Characteristic | Subjects |
| --- | --- |
| Subjects analyzed | 101 (95 in the six-task problem) |
| Age, years | mean 19.8 (SD 3.5), median 19, range 18 to 43 (n = 99) |
| Sex | female 54, male 44, not reported 3 |

| Characteristic | Subjects |
|---|---|
| Handedness | right 89, left 7, ambidextrous 3, not reported 2 |
| Highest education | high school 57, some college 39, undergraduate degree 2, graduate degree 1, not reported 2 |
| First language | English, alone or with another language, 89; other 10; not reported 2 |
| History of concussion | yes 18, no 81, not reported 2 |
| History of seizures | yes 3, no 96, not reported 2 |
| Psychoactive medication | yes 15, no 84, not reported 2 (names and doses not available) |
| Vision condition | yes 3, no 96, not reported 2 |
| Speech, hearing or language impairment | yes 3, no 96, not reported 2 |
| Video game experience | never 4, occasionally 38, fairly often 29, regularly for years 28, not reported 2 |
| Clinical diagnoses and comorbidities | not available in the released data |

**Table B11.** ICA control in detail. All models were retrained on the ICA-cleaned EEG with the same windows, outer folds, inner validation teams and seeds as the original analysis. A and B: balanced accuracy (%), or GeoFusion minus LaBraM and graph gains (pp) in the gap and gain rows; B − A in pp with 95% paired team-bootstrap interval (10,000 resamples, the same resampled teams for every score of a problem). Rows without a repeat number use the three-seed probability ensembles; repeat rows use one seed per branch. The graph without EEG is Geo-PGA with fNIRS, GSR and HR (three seeds), whose input is the same in both analyses.

| Comparison | Problem | A | B | B − A (pp) | $p$ |
|---|---|---|---|---|---|
| LaBraM: original (A), ICA (B) | Six tasks | 71.3 | 48.2 | −23.1 [−25.6, −20.6] | < 0.001 |
| LaBraM: original (A), ICA (B) | Rest vs view | 80.4 | 73.3 | −7.2 [−9.0, −5.3] | < 0.001 |
| LaBraM: original (A), ICA (B) | Coop vs comp | 88.4 | 56.8 | −31.5 [−34.9, −28.1] | < 0.001 |
| LaBraM: original (A), ICA (B) | Alone vs team (pictures) | 79.9 | 78.3 | −1.6 [−4.2, 1.0] | 0.231 |
| LaBraM: original (A), ICA (B) | Alone vs team (tapping) | 70.9 | 60.3 | −10.7 [−15.0, −6.2] | < 0.001 |
| GeoFusion: original (A), ICA (B) | Six tasks | 77.3 | 60.5 | −16.8 [−18.9, −14.6] | < 0.001 |
| GeoFusion: original (A), ICA (B) | Rest vs view | 86.3 | 82.7 | −3.6 [−5.0, −2.4] | < 0.001 |
| GeoFusion: original (A), ICA (B) | Coop vs comp | 90.1 | 68.0 | −22.1 [−26.4, −17.9] | < 0.001 |
| GeoFusion: original (A), ICA (B) | Alone vs team (pictures) | 85.1 | 83.8 | −1.2 [−2.9, 0.3] | 0.118 |
| GeoFusion: original (A), ICA (B) | Alone vs team (tapping) | 70.1 | 61.9 | −8.2 [−13.2, −3.2] | 0.002 |
| GeoFusion − LaBraM gap: original (A), ICA (B) | Six tasks | +6.0 | +12.3 | +6.3 [4.9, 7.6] | < 0.001 |
| GeoFusion − LaBraM gap: original (A), ICA (B) | Rest vs view | +5.8 | +9.4 | +3.6 [1.9, 5.2] | < 0.001 |
| GeoFusion − LaBraM gap: original (A), ICA (B) | Coop vs comp | +1.8 | +11.2 | +9.4 [5.5, 13.2] | < 0.001 |
| GeoFusion − LaBraM gap: original (A), ICA (B) | Alone vs team (pictures) | +5.2 | +5.5 | +0.3 [−1.8, 2.4] | 0.753 |
| GeoFusion − LaBraM gap: original (A), ICA (B) | Alone vs team (tapping) | −0.8 | +1.7 | +2.5 [−3.0, 7.9] | 0.364 |
| ICA, repeat 1: LaBraM (A), GeoFusion (B) | Six tasks | 45.3 | 58.0 | +12.7 [10.7, 14.6] | < 0.001 |
| ICA, repeat 1: LaBraM (A), GeoFusion (B) | Rest vs view | 72.8 | 80.0 | +7.2 [4.3, 10.0] | < 0.001 |
| ICA, repeat 1: LaBraM (A), GeoFusion (B) | Coop vs comp | 56.7 | 66.3 | +9.6 [5.9, 13.3] | < 0.001 |
| ICA, repeat 1: LaBraM (A), GeoFusion (B) | Alone vs team (pictures) | 76.7 | 83.2 | +6.6 [4.7, 8.5] | < 0.001 |
| ICA, repeat 1: LaBraM (A), GeoFusion (B) | Alone vs team (tapping) | 56.7 | 58.4 | +1.7 [−3.2, 6.3] | 0.494 |
| ICA, repeat 2: LaBraM (A), GeoFusion (B) | Six tasks | 46.1 | 58.2 | +12.0 [10.0, 14.0] | < 0.001 |
| ICA, repeat 2: LaBraM (A), GeoFusion (B) | Rest vs view | 72.8 | 81.9 | +9.1 [6.8, 11.5] | < 0.001 |
| ICA, repeat 2: LaBraM (A), GeoFusion (B) | Coop vs comp | 55.7 | 66.3 | +10.6 [6.7, 14.2] | < 0.001 |
| ICA, repeat 2: LaBraM (A), GeoFusion (B) | Alone vs team (pictures) | 77.5 | 83.9 | +6.4 [4.6, 8.3] | < 0.001 |

| Comparison | Problem | A | B | B − A (pp) | *p* |
|---|---|---|---|---|---|
| ICA, repeat 2: LaBraM (A), GeoFusion (B) | Alone vs team (tapping) | 60.8 | 59.4 | −1.4 [−4.7, 2.0] | 0.458 |
| ICA, repeat 3: LaBraM (A), GeoFusion (B) | Six tasks | 45.8 | 58.5 | +12.7 [10.9, 14.4] | < 0.001 |
| ICA, repeat 3: LaBraM (A), GeoFusion (B) | Rest vs view | 72.5 | 81.5 | +9.0 [6.4, 11.4] | < 0.001 |
| ICA, repeat 3: LaBraM (A), GeoFusion (B) | Coop vs comp | 54.7 | 66.5 | +11.8 [7.4, 16.0] | < 0.001 |
| ICA, repeat 3: LaBraM (A), GeoFusion (B) | Alone vs team (pictures) | 75.3 | 82.1 | +6.8 [4.6, 9.0] | < 0.001 |
| ICA, repeat 3: LaBraM (A), GeoFusion (B) | Alone vs team (tapping) | 59.7 | 60.3 | +0.6 [−3.7, 4.9] | 0.778 |
| Cleaned LaBraM + graph without EEG (A), + ICA-cleaned Geo-PGA (B) | Six tasks | 55.1 | 57.0 | +1.9 [0.5, 3.2] | 0.010 |
| Cleaned LaBraM + graph without EEG (A), + ICA-cleaned Geo-PGA (B) | Rest vs view | 79.3 | 79.8 | +0.5 [−1.4, 2.3] | 0.616 |
| Cleaned LaBraM + graph without EEG (A), + ICA-cleaned Geo-PGA (B) | Coop vs comp | 66.2 | 63.7 | −2.5 [−4.5, −0.4] | 0.017 |
| Cleaned LaBraM + graph without EEG (A), + ICA-cleaned Geo-PGA (B) | Alone vs team (pictures) | 82.3 | 83.4 | +1.1 [−0.2, 2.4] | 0.098 |
| Cleaned LaBraM + graph without EEG (A), + ICA-cleaned Geo-PGA (B) | Alone vs team (tapping) | 59.4 | 62.5 | +3.0 [0.3, 5.9] | 0.022 |
| Gain of the graph without EEG: with original (A), with cleaned LaBraM (B) | Six tasks | +4.0 | +6.9 | +2.9 [1.5, 4.4] | < 0.001 |
| Gain of the graph without EEG: with original (A), with cleaned LaBraM (B) | Rest vs view | +3.4 | +6.1 | +2.6 [1.4, 3.9] | < 0.001 |
| Gain of the graph without EEG: with original (A), with cleaned LaBraM (B) | Coop vs comp | +0.6 | +9.4 | +8.8 [5.7, 11.9] | < 0.001 |
| Gain of the graph without EEG: with original (A), with cleaned LaBraM (B) | Alone vs team (pictures) | +4.4 | +4.0 | −0.4 [−1.9, 1.0] | 0.604 |
| Gain of the graph without EEG: with original (A), with cleaned LaBraM (B) | Alone vs team (tapping) | −0.3 | −0.8 | −0.5 [−2.2, 1.1] | 0.589 |

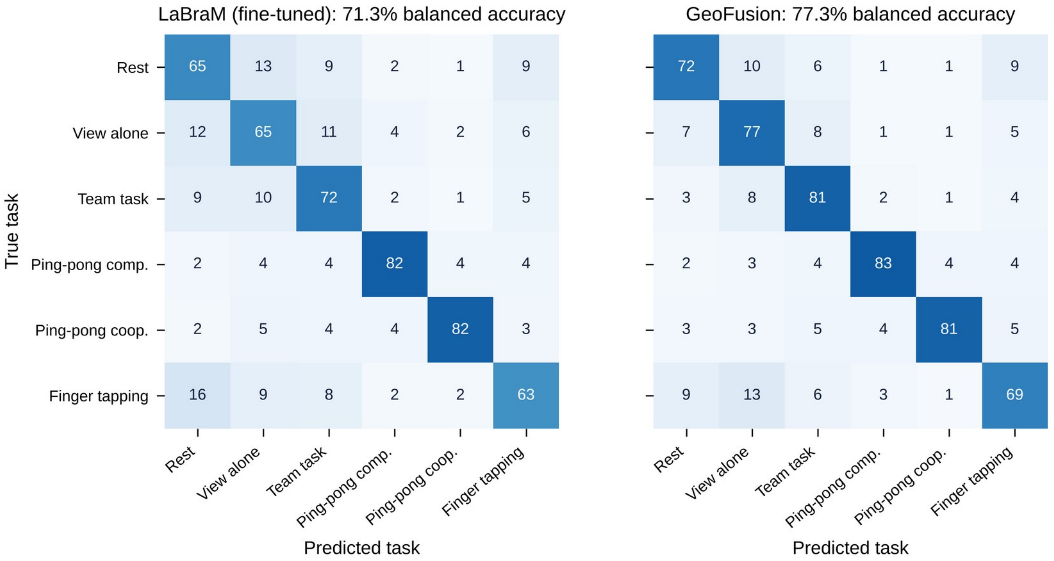


**Figure B1.** Confusion matrices of the six-task problem for LaBraM and GeoFusion (row-normalized, %).

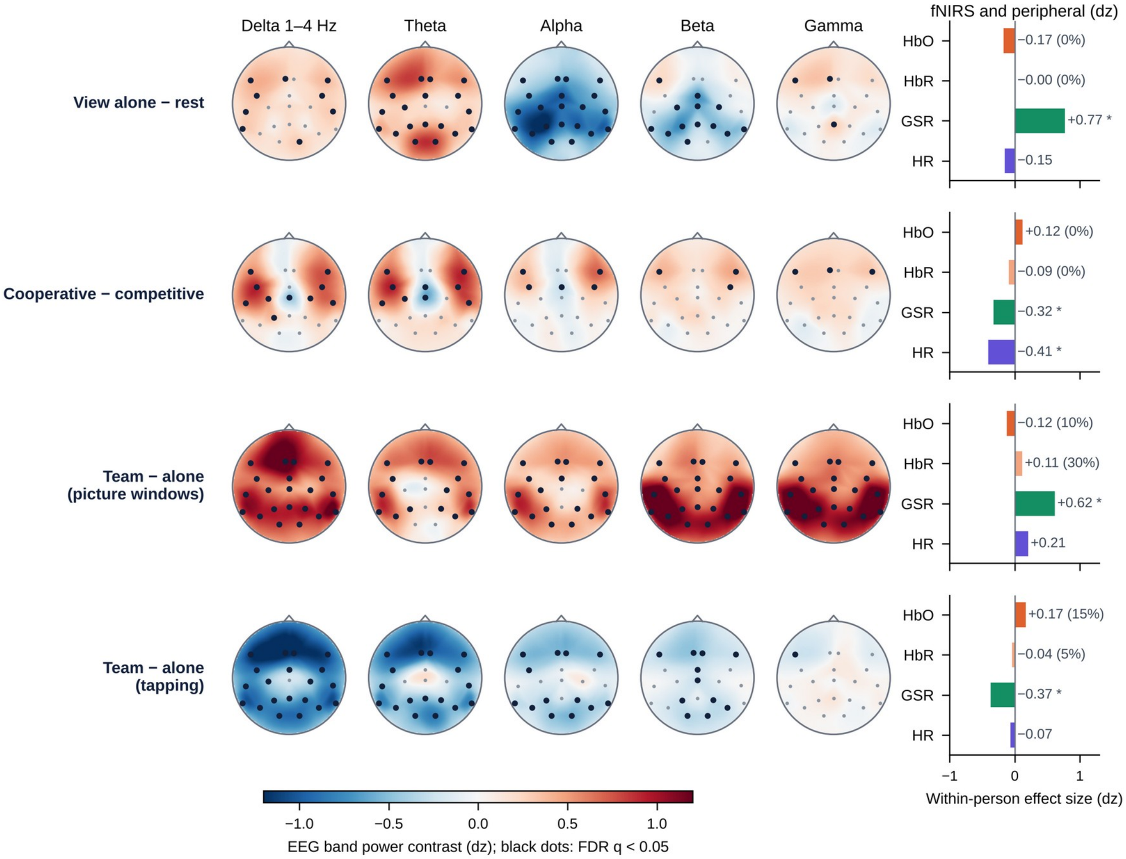


**Figure B2.** Within-subject contrasts for the four binary problems on the windows used by the classifiers. Conventions as in Figure 3.

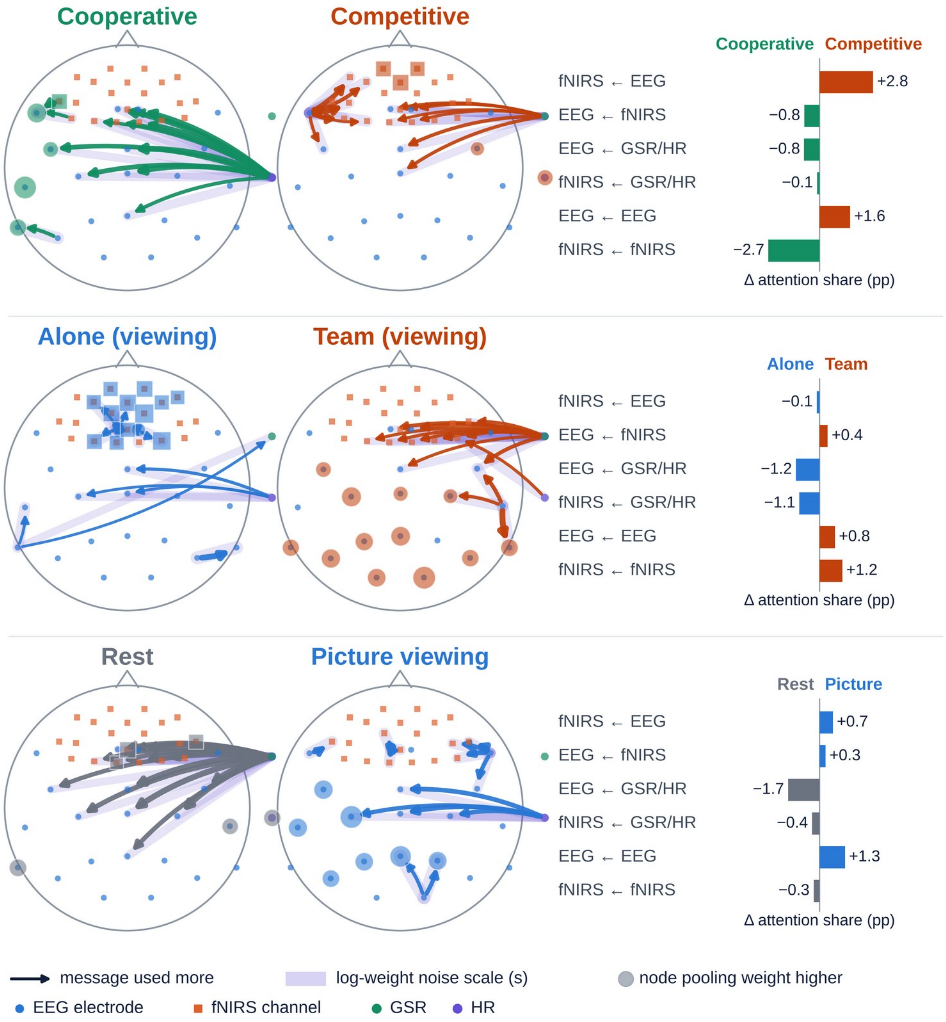


**Figure B3.** Held-out attention for the binary contrasts: edges each class uses more than the other (arrows), their log-weight noise scale s (violet bands) and sensors with a higher node pooling weight; bars give the difference in attention share between sender and receiver types (pp). Held-out maps correlated with all-data maps at $r = 0.94$ to 0.97, and class differences replicated for *cooperative* versus *competitive* play ($r = 0.68$) and *rest* versus *viewing* ($r = 0.73$) more than for *alone* versus *team* viewing ($r = 0.30$).

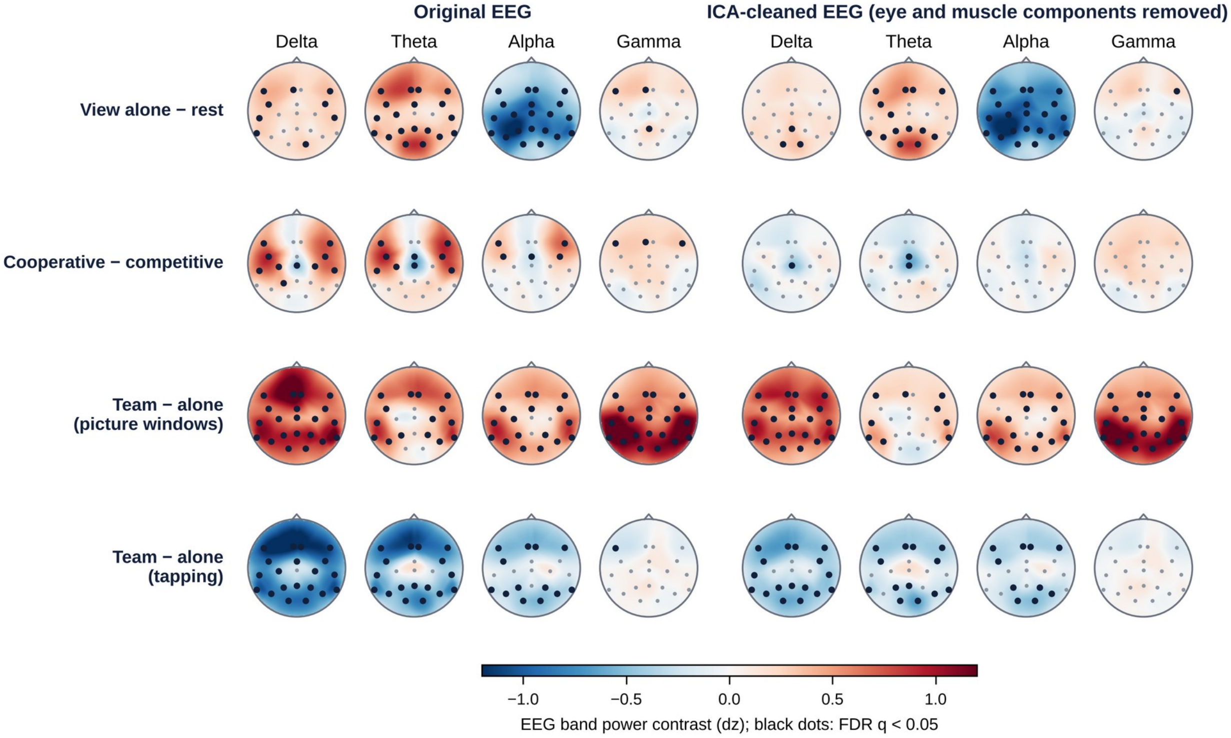


**Figure B4.** Model-free EEG contrasts before (left) and after (right) removal of the independent components classified as eye or muscle activity (ICLabel probability at least 0.8), on the same windows and with the same statistics as Figure B2: paired effect size $d_z$ of per-subject standardized log band power; black dots: FDR $q < 0.05$. The alpha decrease of picture viewing and the midline theta difference between the games remain after cleaning, the lateral delta and theta differences between the games disappear, and the broadband increase in team picture viewing remains.
